# A magnetic window for mitochondrial superoxide: where flavin radical pairs respond, and how to measure it

**DOI:** 10.64898/2026.12.14.774014

**Authors:** Carlos F. Martino, Pablo R. Castello

## Abstract

At mitochondrial flavin sites a reduced flavin and O_2_ form a triplet-born flavin semiquinone–superoxide 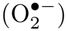 radical pair, whose singlet/triplet evolution decides whether the site releases 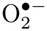 or hydrogen peroxide (H_2_O_2_). That magnetic fields shift this partition has been reported in cells and in a purified flavoenzyme. Whether the shift survives to what the organelle delivers has not been established. We answer that question with a site-resolved model of the eleven production sites: exact spin dynamics at the four flavin sites, native site weights in seven metabolic conditions, and the fate of the products. At 10 mT the branching moves by tens of percent at single sites 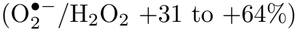, but the mitochondrion cancels most of it at the output. About half of the production comes from semiquinone sites that cannot respond, and dismutation returns two extra 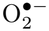 as one H_2_O_2_, so the H_2_O_2_ an Amplex assay sees changes by only −1.5% (10th–90th percentile −3.6 to −0.7) at rest, while matrix 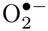 rises by +1.9%. Proximity does not rescue the signal. A target next to a flavin site would see that site’s effect only if the producing enzyme were present well below 1 *μ*M; complex II is present at about 70–830 *μ*M in the matrix and each copy emits one 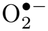every ∼12 min, so every target sees the organelle pool. What does survive is chemistry and routing. The ratio of one-electron to two-electron products measured in the same sample (+3.5% at rest) doubles the signal and cancels changes of total flux; NO decides how much of it is carried as peroxynitrite; and published protocols that route production to a single flavin site raise matrix 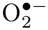 to +24–29% (complex II) and the ratio to +9% [+4, +13] (ETF). Succinate, where complex I dominates, gives less than 0.01%: a built-in negative control. Hypomagnetic and geomagnetic contrasts change the output by ≤0.05%, with or without the third radicals that the organelle provides. From 0 to 7 T the response is a window rather than a ramp: absent below about 0.2 mT, maximal at 20–30 mT (complex II +34%, matrix 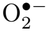 at rest +2.1%), and falling at higher fields, where the *g*-anisotropy of 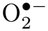 takes over; nanosecond pulse trains and 25–50 MHz fields of 0.3 mT or more act in the opposite direction. The organelle is also a target: the field acts on the spin-selective termination of lipid peroxyl radicals in its inner membrane in a different window, raising it near 0.5 mT and lowering it above 2 mT, so that at 20–30 mT more peroxidation chains are started and fewer are stopped. Seven tests, five of them model-independent, applied to eleven published studies leave the isolated-ETF measurement as the only result of the size the mechanism allows. We give the readouts and the conditions under which the effect is measurable, and a minimum standard for such experiments.

## 1 Introduction

Light became a precise handle on cell physiology with the discovery and use of light-gated proteins [1, 2]. A magnetic counterpart has obvious attractions, because low-intensity fields cross tissue without attenuation and without heating, but it has lacked a validated molecular transducer. Proposals based on ferritin or on the MagR/Isca1 complex fall short of thermal energy by orders of magnitude [3]. Radical pairs are different: they act on non-equilibrium spin dynamics, not on thermal populations, and an engineered flavoprotein has recently been shown to respond to millitesla fields in living cells [4]. That protein senses the field; it does not act on the cell.

Mitochondria contain an endogenous step of this kind. Since Boveris and Chance [5, 6] the proximal product of mitochondrial O_2_ reduction has been taken to be 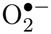, and the H_2_O_2_ measured outside to come mostly from its dismutation [7]. Eleven production sites are now recognised [8, 9], with native rates measured in skeletal-muscle mitochondria in media that mimic rest and exercise [10] and with single substrates [11]; the leak to O_2_ is ∼0.15–0.35% of respiration [10, 12]. At the flavin sites a reduced flavin gives one electron to triplet O_2_, and the semiquinone and 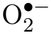 are born as a spin-correlated triplet pair. Singlet recombination gives a C4a-hydroperoxide and then H_2_O_2_; escape gives free 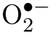 The partition between the two is a measured property of flavoenzymes [13, 14], and because singlet–triplet interconversion depends on hyperfine and Zeeman interactions, a field can change it [15, 16].

That the partition can be shifted is not in question: oscillating fields at Zeeman resonance changed the relative yields of 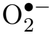 and H_2_O_2_ in endothelial cells [15], and a static contrast between 20 nT and 50 *μ*T moved them in opposite directions in purified ETF [14]. The question addressed here is what that shift does to the organelle as a producer. Most of the 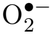 made in the matrix returns as H_2_O_2_ within ∼50 *μ*s, so a change of route at the source need not appear in what the mitochondrion releases, and an assay of released H_2_O_2_ may see almost nothing even when the source responds. Whether, where and in which product the effect survives is the question that decides what an experiment should measure.

The experimental literature on weak fields and mitochondrial ROS has grown faster than the mechanism that should explain it. Many studies report effects of tens of percent at geomagnetic or hypomagnetic contrasts; the radical pair, as usually modelled, gives much less, and a third radical has been proposed to close the gap [17–19]. We therefore state the question differently. We do not ask whether the geomagnetic field does something; we ask whether the mitochondrion contains a step that low-intensity, non-thermal fields can modulate, and then: *where* it acts (which of the eleven sites, under which metabolic state), *how much* (at the site, in the organelle, and in what leaves it), *in which field range* (including whether a third radical extends it to weak fields), *how to tell* a spin effect from an artefact or another mechanism, and *what it can move* downstream. We restrict the analysis to normoxia; hypoxic signalling is left for future work (Section 5.10).

## 2 Methods

### 2.1 Radical-pair model of a flavin site

Each flavin site is modelled as a pair of electron spins, the flavin semiquinone (***S***_1_) and 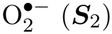, coupled to the dominant flavin nuclei ***I***_*k*_:

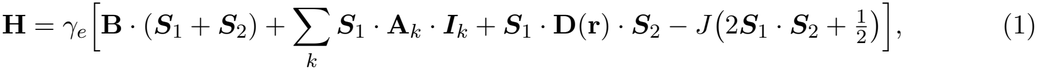

with fields and couplings in mT and *γ*_*e*_ = 176.086 rad *μ*s^−1^ mT^−1^. 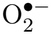 carries no hyperfine coupling (^16^O). D is the point-dipolar coupling at the distance *r* between the flavin and 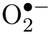 along a direction taken from the structure of each site; *J* = 0 except for contact pairs, where *J* ∈ {0, ±2} mT was swept. Reactions follow the Haberkorn form with rates *k*_*S*_ (singlet recombination, giving H_2_O_2_), *k*_*T*_ (triplet-selective channel) and *k*_*E*_ (spin-independent escape of 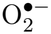 or electron transfer from the semiquinone to a nearby centre): 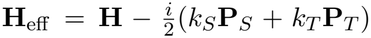. The pair is born triplet, *ρ*_0_ = **P**_*T*_ */*(3*Z*), where *Z* is the nuclear dimension. Spin relaxation of 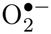 (and, for complex I, of the semiquinone through the fast-relaxing N3 cluster) is an exact depolarising channel with *T*_1_ = *T*_2_ = *T*. The yields are computed exactly in Laplace form: **Q** solves 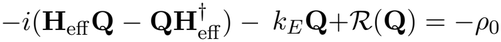 and Φ_*S*_ = *k*_*S*_Tr[**P**_*S*_**Q**], Φ_*T*_ = *k*_*T*_ Tr[**P**_*T*_ **Q**], Φ_*E*_ = *k*_*E*_Tr **Q**, with Φ_*S*_+Φ_*T*_ +Φ_*E*_ = 1. Orientations are averaged over 16–26 directions (convergence *<* 5 × 10^−4^ between 16 and 64). The flavin tensors are those measured by EPR/ENDOR for the neutral and anionic radicals [21], in the flavin frame of PDB 6G2J; the C8*α* methyl group is treated exactly as equivalent protons. For ETF we used the five-nucleus flavin parametrisation and the equal-rate model (*k*_*S*_ = *k*_*T*_ = 5 *μ*s^−1^) of ref. [16], in which 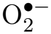 is the triplet product.

#### Partition bound

With two product channels, 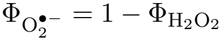, and therefore

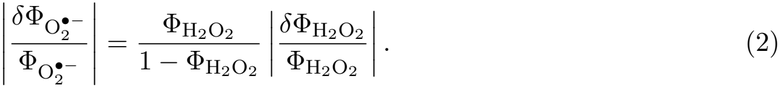

Only a site with a large H_2_O_2_ branch can have a strongly field-dependent 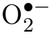 output. This single relation explains most of the results below.

#### High fields

Above tens of millitesla the two radicals no longer precess at the same frequency, because the *g*-tensor of 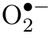 is strongly anisotropic. For the dose–response (Section 3.13) the Zeeman term of Eq. (1) was replaced by *γ*_*e*_**B** · [(*g*_1_*/g*_*e*_)***S***_1_ + (**g**_2_*/g*_*e*_) · ***S***_2_], with the axial 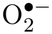 tensor *g*_∥_ = 2.08, *g*_⊥_ = 2.00 measured for 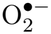 made by xanthine oxidase [22] and *g*_1_ = 2.0034 for the flavin semiquinone; the result is set by the anisotropy of 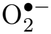 (≈ 0.08), not by the choice of *g*_1_. The orientation of the O–O axis in the flavin frame is not known and was taken along each of the three axes. These calculations use the reduced nuclear set of the time-dependent calculations (N5, N10 and one proton), the member families and partition filters of the site table, *T* ≤ 1 *μ*s, 8 orientations, and 24 fields from 0 to 7 T. The dependence of 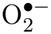 relaxation on the field itself is not modelled.

#### Peroxyl termination

For the balance of Section 5.8 we used the lipid-peroxyl pair of ref. [23] without change: two *α*-protons (*a* = 0.368 mT), the axial electron–electron coupling of 2.55 mT in the positive prolate form of that work, *k*_*r*_ = 84 and *k*_*f*_ = 1 *μ*s^−1^ (fast-recombination regime), triplet-conditioned pairs and a 1-*μ*s window. Recomputed here with an exact solver, it reproduces the static field dependence of that work (Φ_*S*_ = 0.203 at zero field, 0.253 at 2 mT and 45°); a 5-*μ*s window raises the relative changes by 1.5–2.5 points. The termination constant relative to 50 *μ*T is *k*_*t*_(*B*)*/k*_*t*_(*B*_0_) = [(1 − *p*_*t*_) + *p*_*t*_Φ_*S*_(*B*)]*/*[(1 − *p*_*t*_) + *p*_*t*_Φ_*S*_(*B*_0_)], with *p*_*t*_ = 3*/*4 (uncorrelated encounters) and 1 (triplet-conditioned) as bounds [23]. The flux follows from the exact solution of the chain balance, with *R*_*i*_ either scaled by the change of matrix 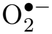 or held fixed.

### 2.2 Site-specific parameters

Unknown parameters were *swept, not fitted* ; Table 1 gives the sources and ranges.

**Table 1:**
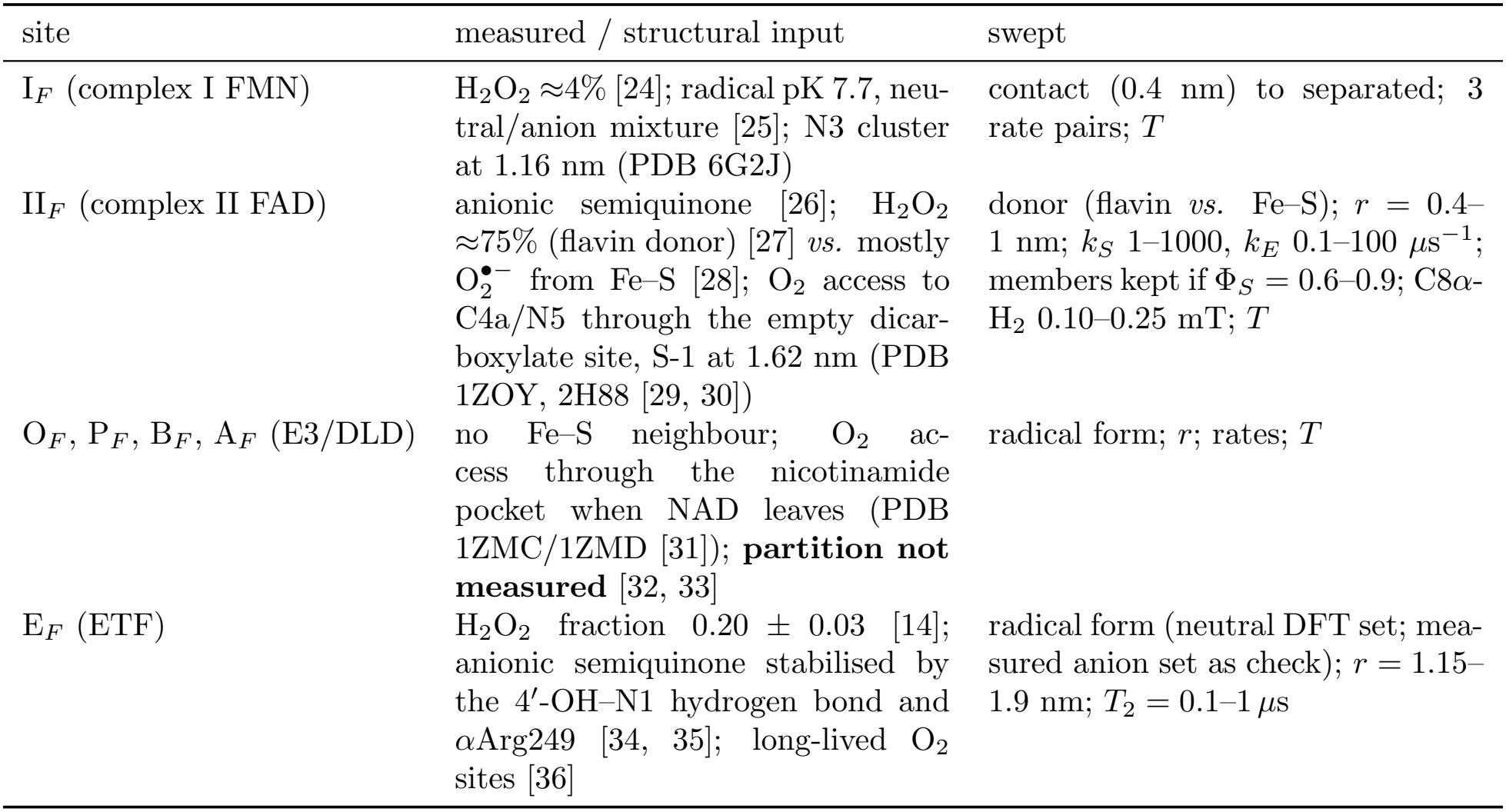
Flavin sites: what is measured and what is swept. *r*: flavin–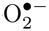 distance; *T* : 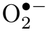 relaxation time.

| site | measured / structural input | swept |
|---|---|---|
| I<sub>*F*</sub> (complex I FMN) | H<sub>2</sub>O<sub>2</sub> ≈4% [24]; radical pK 7.7, neu-tral/anion mixture [25]; N3 cluster at 1.16 nm (PDB 6G2J) | contact (0.4 nm) to separated; 3 rate pairs; *T* |
| II<sub>*F*</sub> (complex II FAD) | anionic semiquinone [26]; H<sub>2</sub>O<sub>2</sub> ≈75% (flavin donor) [27] *vs.* mostly O<sub>2</sub><sup>•−</sup> from Fe–S [28]; O<sub>2</sub> access to C4a/N5 through the empty dicar-boxylate site, S-1 at 1.62 nm (PDB 1ZOY, 2H88 [29, 30]) | donor (flavin *vs.* Fe–S); *r* = 0.4–1 nm; *k*<sub>*S*</sub> 1–1000, *k*<sub>*E*</sub> 0.1–100 *µ*s<sup>−1</sup>; members kept if Φ<sub>*S*</sub> = 0.6–0.9; C8*α*-H<sub>2</sub> 0.10–0.25 mT; *T* |
| O<sub>*F*</sub>, P<sub>*F*</sub>, B<sub>*F*</sub>, A<sub>*F*</sub> (E3/DLD) | no Fe–S neighbour; O<sub>2</sub> ac-cess through the nicotinamide pocket when NAD leaves (PDB 1ZMC/1ZMD [31]); **partition not measured** [32, 33] | radical form; *r*; rates; *T* |
| E<sub>*F*</sub> (ETF) | H<sub>2</sub>O<sub>2</sub> fraction 0.20 ± 0.03 [14]; anionic semiquinone stabilised by the 4′-OH–N1 hydrogen bond and *α*Arg249 [34, 35]; long-lived O<sub>2</sub> sites [36] | radical form (neutral DFT set; mea-sured anion set as check); *r* = 1.15–1.9 nm; *T*<sub>2</sub> = 0.1–1 *µ*s |

The individual members of each swept ensemble (geometry, rates, relaxation time and yields) are listed in the result files deposited with the code (Data and code availability).

### 2.3 Semiquinone sites

At I_*Q*_, III_*Qo*_, G_*Q*_ (mGPDH) and D_*Q*_ (DHODH), O_2_ is reduced by a ubisemiquinone. The semiquinone at Q_*o*_ is anionic and reacts with O_2_ in a step separate from quinol oxidation by the Rieske cluster [37, 38]. The product of 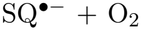 is a closed-shell quinone plus a single radical, so there is no spin-selective recombination that competes with 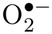 release, and free 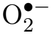 loses spin coherence in less than a nanosecond [39]. These sites were therefore treated as field-insensitive up to 10 mT. A distinct, exchange-coupled semiquinone–Rieske pair exists at Q_*o*_ (|*J*_0_| ≈ 3.5 GHz [40]); a level crossing near 2*J* (∼125 mT) has been proposed as a high-field mechanism [41]. It is outside the range studied here. The encounter of the semiquinone doublet with triplet O_2_ does not rescue a field effect either: the electron spin–lattice relaxation time of dissolved O_2_ is about 7.5 ps, nearly independent of solvent and viscosity [42], far shorter than any spin evolution a millitesla field can drive. That value is for O_2_ in solution; it has not been measured for O_2_ bound in the Q-site pocket.

### 2.4 Whole-mitochondrion integration

Site weights *w*_*i*_ (percent of the measured rate, in H_2_O_2_ equivalents) are taken from Goncalves *et al*. [10] for rest, mild and intense aerobic exercise, and from Quinlan *et al*. [11] for succinate, glycerol 3-phosphate, palmitoylcarnitine and glutamate + malate (Table 2). Because Amplex/SOD assays report (1 + Φ_*S,i*_)*/*2 H_2_O_2_ per O_2_ reduced, the number of O_2_ reduction events at site *i* is *e*_*i*_ = *w*_*i*_*R/*[(1 + Φ_*S,i*_(*B*_0_))*/*2], with *R* the total rate and *B*_0_ = 50 *μ*T. Then 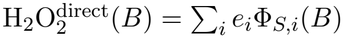 and 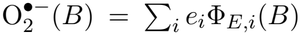 (or Φ_*T*_ for ETF). 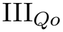 and G_*Q*_ release half of their 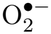 to the intermembrane space (IMS) [8, 20]; all other sites release to the matrix. Uncertainty was propagated by Monte Carlo (3000–4000 draws) over the ensemble members of each site and the reported SEM of the weights; we report medians with 10th–90th percentiles. Two relaxation regimes are shown: *default* (*T* ≤ 1 *μ*s) and *slow* (*T* ≥ 1 *μ*sor none), the latter as an upper bound.

**Table 2:** Site weights used (% of the measured rate; rat skeletal-muscle mitochondria).

| condition | total<sup>*a*</sup> | sites (%) |
|---|---|---|
| Rest [10] | 337 ± 21 | II<sub>*F*</sub> 24 ± 10, I<sub>*Q*</sub> 23 ± 11, I<sub>*F*</sub> 20 ± 3, III<sub>*Qo*</sub> 15 ± 2, E<sub>*F*</sub> 13 ± 6 |
| Mild exercise [10] | ∼84 | I<sub>*F*</sub> 44, I<sub>*Q*</sub> 18, III<sub>*Qo*</sub> 15, E<sub>*F*</sub> 12, G<sub>*Q*</sub> 5 |
| Intense exercise [10] | ∼51 | I<sub>*F*</sub> ≈100 |
| Succinate [11] | 891 | I<sub>*Q*</sub> 83, III<sub>*Qo*</sub> 10, I<sub>*F*</sub> 7 |
| Glycerol 3-P [11] | 622 | I<sub>*Q*</sub> 33, G<sub>*Q*</sub> 31, II<sub>*F*</sub> 26, I<sub>*F*</sub> 6, III<sub>*Qo*</sub> 4 |
| Palmitoylcarnitine [11] | 199 | II<sub>*F*</sub> 38, III<sub>*Qo*</sub> 36, I<sub>*F*</sub> 25 |
| Glutamate + malate [11] | 182 | O<sub>*F*</sub> 41, I<sub>*F*</sub> 30, III<sub>*Qo*</sub> 30 |

<sup>*a*</sup>pmol H<sub>2</sub>O<sub>2</sub> min<sup>−1</sup> mg<sup>−1</sup>.

### 2.5 Fate of the products

Matrix 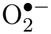 is removed by MnSOD (∼10 *μ*M, *k* = 2 × 10^9^ M^−1^s^−1^; lifetime ≈ 50 *μ*s) [7] and competes with nitric oxide (*k* = 1.9 × 10^10^ M^−1^s^−1^ [43]). The fraction that forms ONOO^−^ is *f*_NO_ = *k*_NO_[NO]*/*(*k*_NO_[NO] + *k*_SOD_[MnSOD]), i.e. 0.9%, 8.7% and 49% at 10 nM, 100 nM and 1 *μ*M NO; [NO] is a swept parameter (100 nM for absolute numbers). Matrix H_2_O_2_ is consumed mainly by Prx3 (125 *μ*M [44], *k* = 2 × 10^7^ M^−1^s^−1^ [45]; lifetime ≈ 0.4 ms). ONOO^−^ reacts with Prx3 (*k* = (1 ± 0.3) × 10^7^ M^−1^s^−1^ [46]), Prx5 and CO_2_ (5.8 × 10^4^ M^−1^s^−1^ [47]); its lifetime in the matrix is ≈ 0.5–0.7 ms, during which a few percent can cross the inner membrane (permeability ∼ 8 × 10^−4^ cm s^−1^, ∼400 times that of 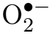 [48, 49]). The quantities reported are: H_2_O_2_ appearing in the matrix (direct plus dismutated, of which a fraction exits), ONOO^−^ formed in the matrix, and 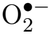 released to the IMS.

#### Where each product is removed

The two compartments have different defences. The matrix contains MnSOD (SOD2), part of it bound to the inner membrane [50], together with Prx3, Prx5 and glutathione peroxidases. The IMS contains Cu,Zn-SOD (SOD1, encoded by the same gene as the cytosolic enzyme) [50, 51] and cytochrome *c*, which oxidises 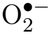 back to O_2_; part of the IMS 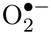 leaves to the cytosol through VDAC [52]. Catalase is mainly peroxisomal. Inside mitochondria it has been found in the matrix of rat heart (0.025% of mitochondrial protein) [53] and rat liver [54]; no value is used here for skeletal muscle. Catalase, like any H_2_O_2_ sink that is first order in H_2_O_2_, changes how much of the matrix H_2_O_2_ leaves, but not the fractional change of the H_2_O_2_ formed, which is set at the source. The remaining constants of the fate calculation (Prx5, aconitase [55] and the exit fractions) are given with the code.

### 2.6 Time-dependent fields

For pulsed and radio-frequency fields we wrote a separate propagator: the field is piecewise constant, the coherent and reactive evolution in each step is exact in the eigenbasis of **H**_eff_, the yields are integrated exactly within each step, and relaxation is applied as the exact depolarising channel by Strang splitting. Against the static solver it agrees to ≤ 3 × 10^−5^. Results are averaged over 8 orientations and over the birth phase of the pair relative to the waveform (10 uniformly spaced phases).

### 2.7 Third radicals and in-silico Tyr→Phe mutants

A third radical C that reacts spin-selectively with the flavin semiquinone A can, in principle, make the A–B pair sensitive to weak fields [17–19]. We tested the two candidates that a mitochondrion actually offers next to its flavins.

#### Ubisemiquinone at ETF-QO

In ETF-QO, whose flavin semiquinone is anionic [56], the ubiquinone sits 8.5 Å from the flavin [57], and UQ^·−^ + FAD^·^ is its catalytic step. With instantaneous 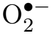 relaxation the problem reduces to an A–C pair born uncorrelated, and the yield of the scavenging channel is 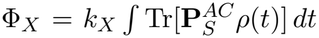 [19]. We used the five-nucleus flavin, the point-dipolar coupling at 0.75, 0.85 and 1.0 nm along the ring normal or in plane, exchange *J* from −3 to +7 mT (unknown, swept), *k*_*X*_ = 3–1000 *μ*s^−1^ and spin-independent decay *k*_*d*_ = 0.1– 10 *μ*s^−1^, 11 fields and 48 orientations (1596 parameter sets). A second set, with three nuclei, added random-field relaxation of both radicals (*T* = 0.03–10 *μ*s).

#### Tyrosyl radicals

We located every Tyr and Trp within 15 Å (edge to edge) of the isoalloxazine in human ETF (1EFV [58]), porcine ETF-QO (2GMH [57]), porcine complex II (1ZOY [29]) and human DLD (1ZMD [31]), and recorded the edge distance *R*, the distance to N5, the centre-to-centre distance *r* and its angle with the ring normal (Table 7). The maximal electron-transfer rate was estimated as log_10_ *k* = 13 − 0.6(*R* − 3.6) [59] and the dipolar coupling as *D* = 1.8566*/r*^3^ mT (*r* in nm). For the five ETF tyrosines we first used the reduced A–C scheme above (instantaneous 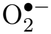 relaxation; coherent upper bound and with relaxation). The full three-radical model has A = flavin semiquinone (N5, N10, H5), 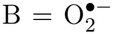 (no hyperfine coupling, random-field relaxation *T*_*B*_) and C = Tyr^•^ (hyperfine couplings neglected) at its structural position, with the A–C dipolar term and *J*_*AC*_ = 0. A–B is born triplet and C is uncorrelated. Haberkorn terms: A–B singlet gives H_2_O_2_ (*k*_*S*_), A–B triplet releases 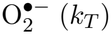, A–C singlet oxidises the flavin by Tyr^•^ and releases 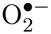 (*k*_*X*_); *k*_*S*_ = *k*_*T*_ = 5 *μ*s^−1^ as for ETF. The Phe mutant has *k*_*X*_ = 0. We swept *k*_*X*_ ∈ {1, 10} *μ*s^−1^, *T*_*B*_ ∈ {0.01, 0.1, 1} *μ*s and relaxation of A and C (none or 1 *μ*s), and averaged over 12 field directions. The 144^2^-dimensional Liouville problem is solved matrix-free by GMRES, preconditioned with the exact Sylvester solution of the Hamiltonian and Haberkorn part (Bartels–Stewart); it agrees with a direct sparse solver to 10^−13^.

### 2.8 From the source to a redox effector

At steady state [H_2_O_2_] = production/consumption. If the field changes the mitochondrial source by a fraction *d* and the mitochondrion supplies a fraction *f* of the cytosolic H_2_O_2_, then *δ*[H_2_O_2_]*/*[H_2_O_2_] = *fd*. We take the basal cytosolic level as 2.2 ± 0.4 nM (HyPer kinetic calibration [60]), within the physiological range of 1–10 nM [61], and compare it with the operating range of known effectors: the peroxiredoxin 2 thiol (*k* = 1.3 × 10^7^ M^−1^s^−1^ [62]), PTP1B [63] and the TRPM2 channel, for which 100 *μ*M H_2_O_2_ is needed to potentiate sub-threshold ADP-ribose [64]. Two kinases with direct cysteine sensors complete the comparison: PKGI*α*, activated by an interprotein disulfide in cells exposed to exogenous H_2_O_2_ [65], and Lyn, activated through Cys466 by 15 *μ*M H_2_O_2_ in vitro and by the wound H_2_O_2_ burst in vivo [66]. No dose–response (EC_50_) is reported for either at nanomolar H_2_O_2_, so we treat both, like TRPM2, as sensors of local micromolar bursts rather than of the basal pool. We found no direct measurement of *f* ; it is treated as a parameter between 0.2 and 1.

### 2.9 Validation

The spin code was validated at five levels (SI Table S1): (i) analytic one-proton limits at high and zero field (agreement to 10^−8^ and 10^−17^); (ii) against the independent code of ref. [16] (10^−16^ without and 10^−12^ with relaxation); (iii) against direct time integration of the Liouville–von Neumann equation with Haberkorn and Lindblad terms (DOP853, ≤ 4 × 10^−12^); (iv) against two published calculations by other groups: the ETF pair of Austvold *et al*. [14] (Φ_*S*_ 0.2392→0.2225 between 50 *μ*T and 20 nT, −7.0%, versus their 0.016/7%) and the tightly bound 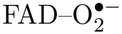 pair of Denton *et al*. [67] (ΔΦ_*S*_ = 0.2488 and *S* = 48.7% versus their 0.246 and 48.2%); (v) against experiment: the measured H_2_O_2_ fraction of ETF, 0.20 ± 0.03 [14], is reproduced (0.17–0.23) with rates taken from ref. [16], not fitted to it. That comparison assumes that the Amplex sample counted only directly formed H_2_O_2_; Section 4.3 shows why the assumption is not secure. No site-resolved measurement of a field effect exists; all field responses below are predictions.

## 3 Results

### 3.1 Single sites: large effects where the singlet branch is large

At 10 mT and with 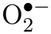 relaxation ≤1 *μ*s, released 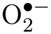 increases by +30% at complex II (flavin donor), +22% at the E3 flavin of OGDH, +4.8% at ETF and +0.1% at complex I (paired ensemble of Fig. 9A). The ordering follows Eq. 2: complex I makes almost only 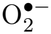, so even a large change of its small H_2_O_2_ branch (−16% at 10 mT) barely moves its 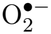. At complex II the members that reproduce the measured 75% H_2_O_2_ give +4 to +18% 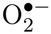 at 5 mT and +8 to +31% at 10 mT with the fastest relaxation considered (*T* = 10–30 ns), and more than +100% if relaxation is slow. The sign depends on geometry: contact pairs (0.4 nm) *lower* 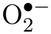, separated pairs (≥ 0.7 nm) raise it, and at 0.7 nm the E3 response changes sign between 2 and 10 mT. Over all members used in the whole-mitochondrion model (Fig. 2), the median response at 10 mT is +26% at complex II [10th–90th percentile +7, +127], +15% at the E3 flavin [+0.5, +49], +5% at ETF and +0.05% at complex I with default relaxation, and +93, +25, +7 and +0.06% with slow relaxation. Below ∼1 mT every site responds by less than 1%, and ETF responds with the opposite sign near 0.5–1 mT, more so with the anionic radical.

**Figure 1:**
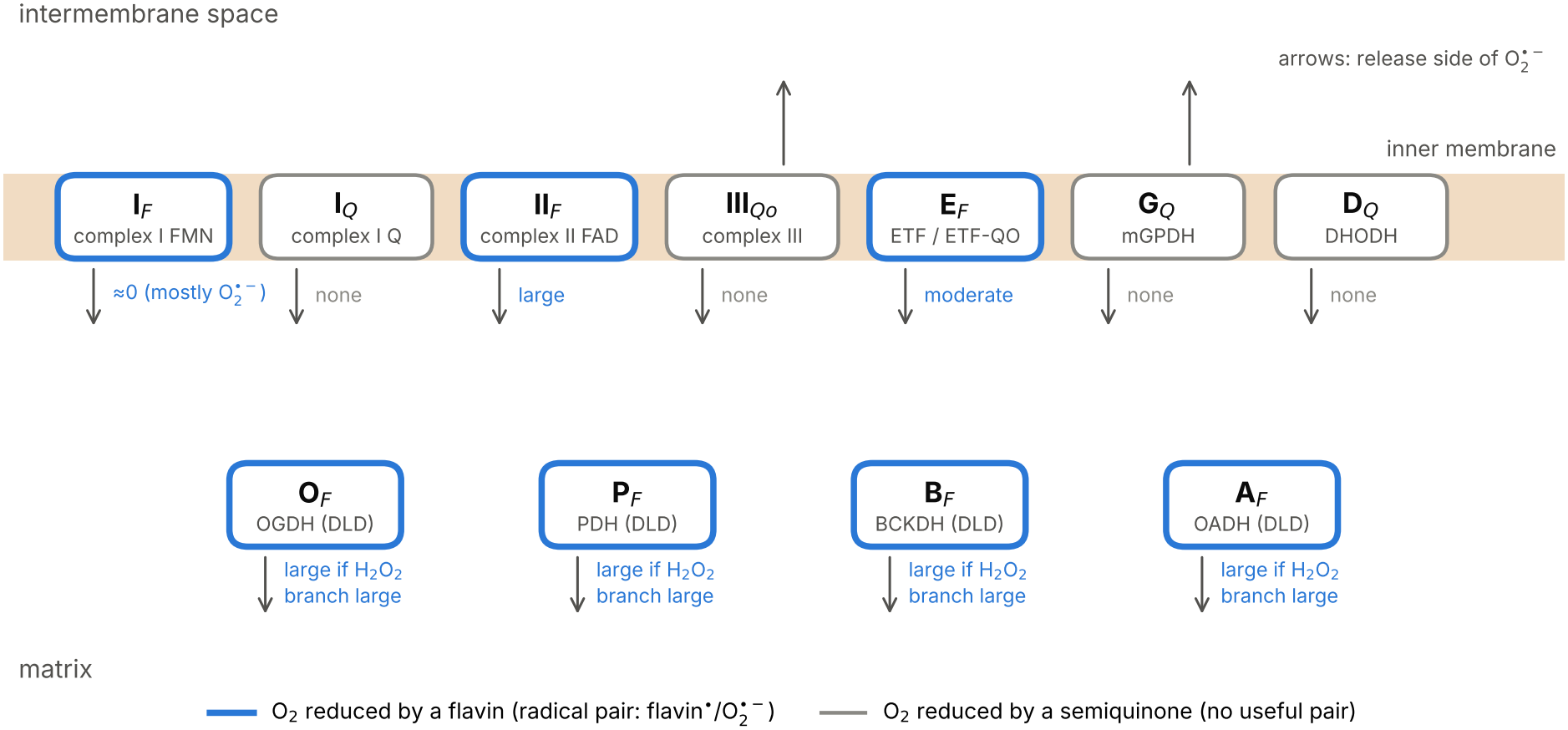
The eleven sites of mitochondrial 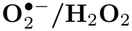 **production** [8, 9]. Blue: O_2_ is reduced by a flavin, so a flavin semiquinone–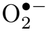 pair forms and the partition can be field-dependent; grey: O_2_ is reduced by a ubisemiquinone and no spin-selective recombination competes with 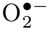 release (Section 2.3). Arrows: side to which 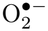 is released (III_*Qo*_ and G_*Q*_ release to both sides [8, 20]). Labels: field response of released 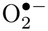 at 10 mT found here (Fig. 2). The four E3 (DLD) sites share one flavin chemistry; only the OGDH site (O_*F*_) carries a measured weight in the conditions analysed.

**Figure 2:**
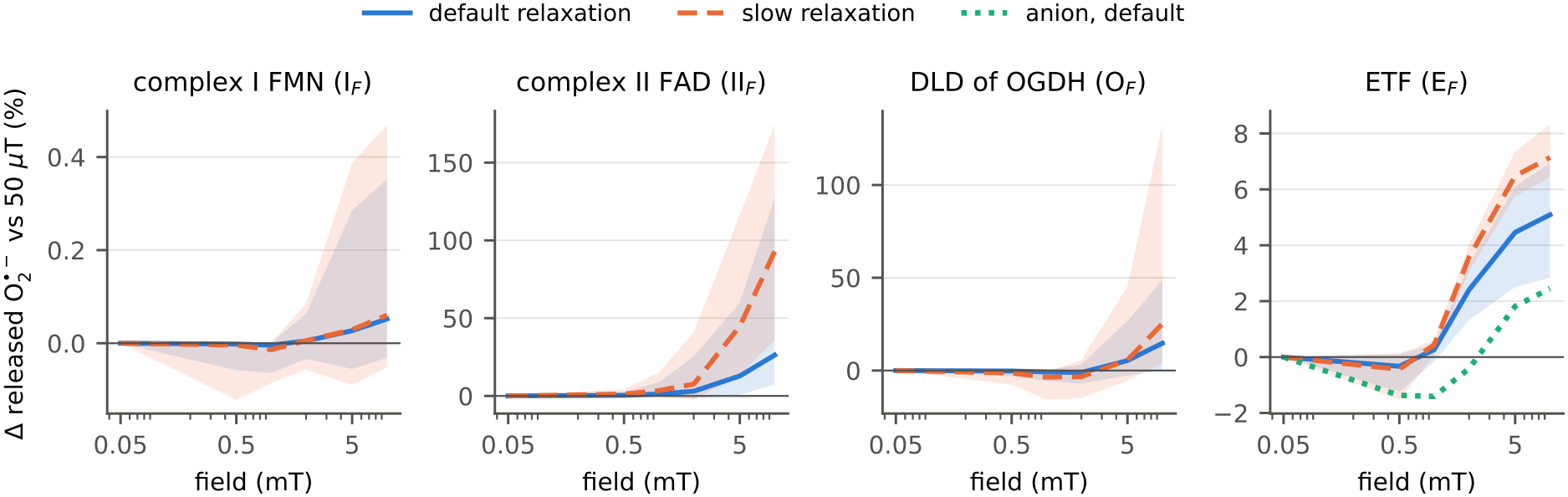
Field response of the four flavin sites. Change of released 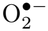 relative to 50 *μ*T for all members used in the whole-mitochondrion model (complex II with the flavin as O_2_ reductant). Line: median; band: 10th–90th percentile. Solid: default relaxation (*T* ≤1 *μ*s); dashed: slow relaxation (*T* ≥1 *μ*s or none). ETF, dotted: measured anionic couplings, default relaxation. Note the different vertical scales.

### 3.2 The whole mitochondrion at rest

Weighted by the native rates at rest, the field lowers the H_2_O_2_ released directly by the flavin sites by −6.7% [−13.4, −2.4] at 5 mT and −10.0% [−20.6, −4.1] at 10 mT, while total 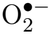 rises by only +1.1% and +1.7% (Fig. 3A). Total H_2_O_2_ after dismutation, which is what an Amplex/SOD assay measures, changes by −0.8% and −1.3%. Complex II and ETF carry the change (Fig. 3C,D); the semiquinone sites, which produce about 40% of the total, do not respond. At 0.5 mT the direct H_2_O_2_ rises slightly (a low-field effect of ETF), so the response changes sign near 1 mT. If complex II reduces O_2_ from an Fe–S cluster, the direct H_2_O_2_ still falls (−15% at 5 mT, now carried mainly by ETF) but 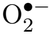 moves by ≤ 0.4%. In mild exercise, where complex I dominates, 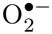 changes by ≤ 0.4% (Fig. 3B; SI Fig. S1).

**Figure 3:**
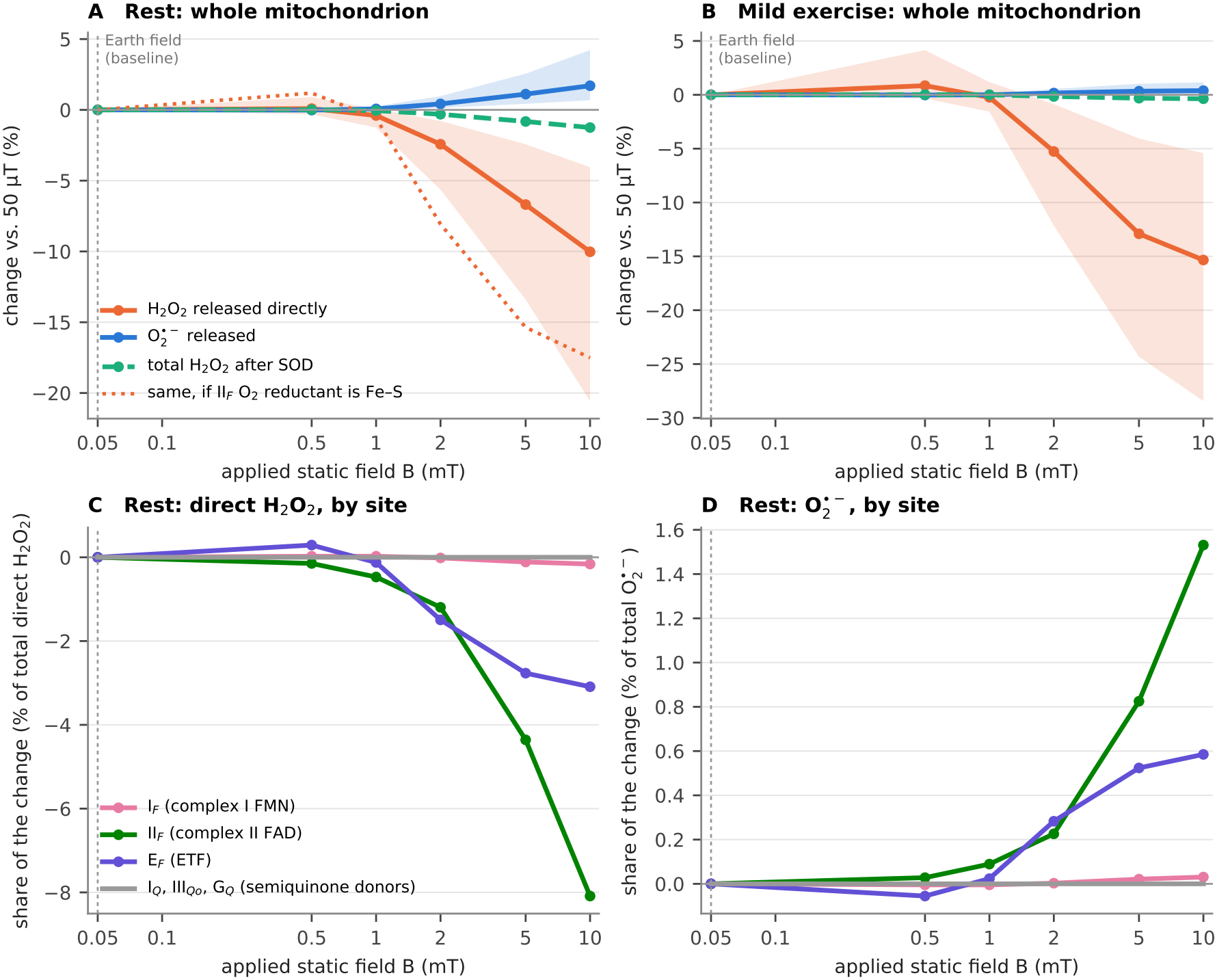
Whole mitochondrion, static field. (A) Rest and (B) mild exercise: change relative to 50 *μ*T of H_2_O_2_ released directly (orange), 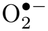 released (blue) and total H_2_O_2_ after SOD (green, the Amplex observable). Bands: 10th–90th percentiles over site ensembles and weights. Dotted: complex II reduces O_2_ from Fe–S. (C, D) Contribution of each site to the change of direct H_2_O_2_ and of 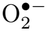 at rest.

### 3.3 What the mitochondrion produces and what leaves

At rest and 50 *μ*T, 552 pmol min^−1^ mg^−1^ of O_2_ reduction events give ≈88 of H_2_O_2_ directly, ≈415 of 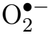 into the matrix and ≈50 into the IMS (Fig. 4A). Production is therefore mostly 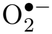, as in the classical view [7, 24], but what leaves is H_2_O_2_: matrix 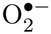 is dismutated in ∼50 *μ*s and crosses the membrane poorly. At 10 mT, matrix 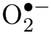 rises by ≈ +8 pmol min^−1^ mg^−1^, ONOO^−^ formation by +0.7 ([NO] = 100 nM; 36 at baseline), and H_2_O_2_ appearing in the matrix falls by −4.4 [−10, −1.8] (278 at baseline; Fig. 4B,C). The 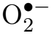 released to the IMS does not change, because it comes only from field-insensitive Q sites.

**Figure 4:**
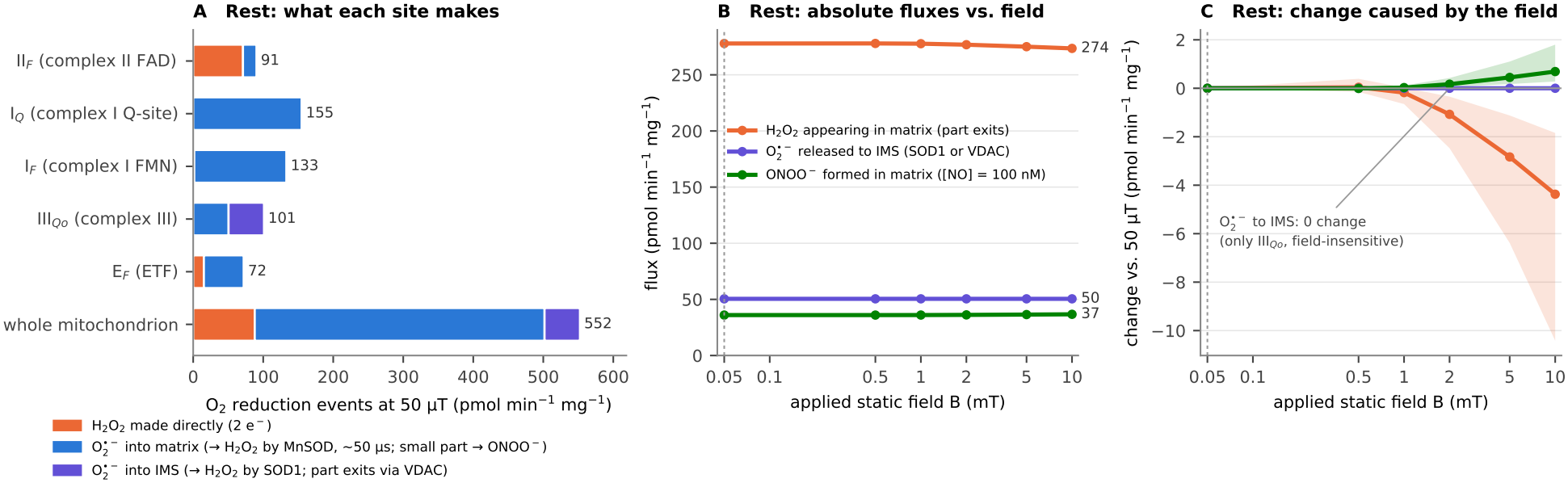
Production versus release at rest. (A) O_2_ reduction events per site at 50*μ*T and their products. (B) Absolute fluxes versus field: H_2_O_2_ appearing in the matrix (part exits), 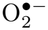 released to the IMS, ONOO^−^ formed in the matrix ([NO] = 100 nM). (C) Field-induced change in pmol min^−1^ mg^−1^.

### 3.4 The partition, not the peroxide, is what the field moves

Reporting only the H_2_O_2_ that leaves understates the primary effect, because dismutation sends two 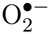 back to one H_2_O_2_: the two-electron equivalents are conserved and only the *route* changes. The quantity the mechanism acts on is the branching at birth, 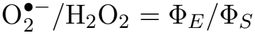 (Fig. 5A). At 10 mT it rises at every flavin site, by +47% at complex II, +64% at the DLD of OGDH, +31% at ETF and +31% at complex I. Complex I is the clearest case of why the released 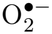 is a poor readout: it already makes almost only 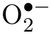 (Φ_*E*_ = 0.987 at 50 *μ*T), so 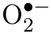 cannot rise by more than 1.3% however strong the effect, while its H_2_O_2_ branch falls from 0.0130 to 0.0099 and the ratio moves by a third.

**Figure 5:**
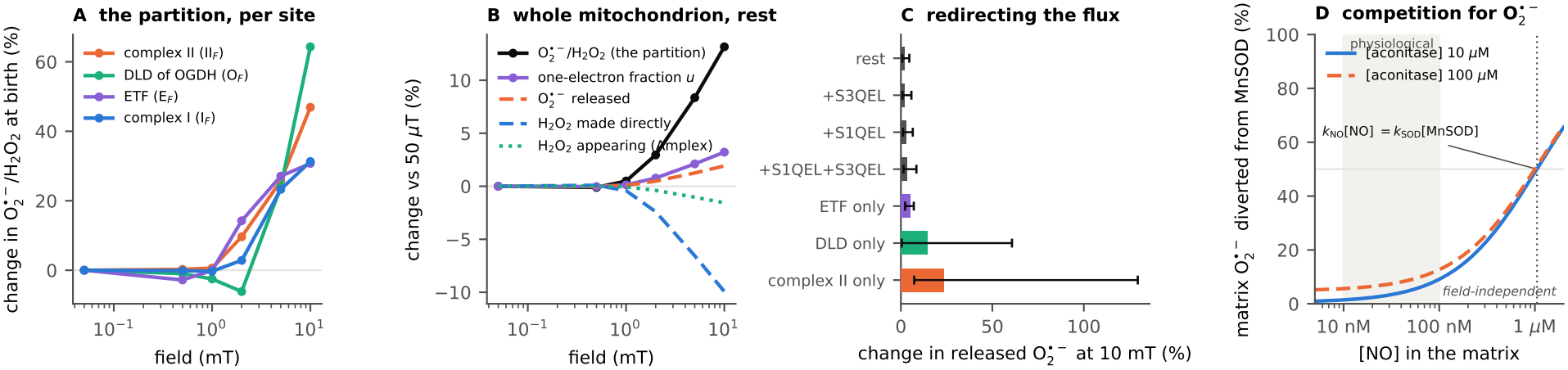
The partition is the field-sensitive quantity. (A) Change of the branching 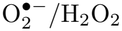 at birth, per site (median over members, default relaxation). (B) Whole mitochondrion at rest: the partition and the one-electron fraction *u* against the three fluxes usually reported. (C) Released 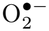 at 10 mT when the flux is routed by published inhibitor protocols or site-selective suppressors (median, 10th–90th percentile; Table 6). (D) Competition for matrix 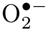: the fraction diverted away from MnSOD, and therefore not returned as H_2_O_2_, against [NO]. The MnSOD and Fe–S terms are fixed (2 × 10^4^ and 10^2^–10^3^ s^−1^); only the NO term moves with [NO], and the two are equal at 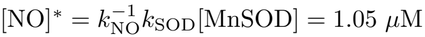, which is where the curve crosses 50%. Shaded: the range used here (10–100 nM). This panel is independent of field and of metabolic condition.

For the whole organelle at rest the same ordering holds (Fig. 5B): at 10 mT the one-electron fraction of the flux, 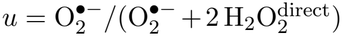, goes from 0.728 to 0.751 (+3.2%) and the matrix ratio 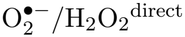 by +13.2% [+5.2, +31.1], against +1.9% for released 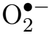, −9.9% for direct H_2_O_2_ and −1.6% for the H_2_O_2_ an Amplex/SOD assay sees. The ratio changes by +11.7% on palmitoylcarnitine, +10.3% on glycerol 3-phosphate and +6.2% on glutamate + malate, and by +35%, +30% and +20% when production is routed to complex II, ETF or the DLD (Section 3.9). This is the quantity an experiment should report, and it is accessible: it needs 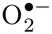 and H_2_O_2_ measured in the same preparation by separate assays, which Section 4 already requires for the conservation test T4.

Whether the partition propagates further depends on how much of the 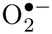 does *not* return as H_2_O_2_ (Fig. 5D). Matrix 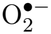 has at least three sinks besides MnSOD: NO, giving ONOO^−^; the pH 7.8 [68]), which oxidises solvent-exposed iron of aconitase and other [4Fe–4S] clusters, with *k* ≈ 10^7^ M^−1^s^−1^ [55], whose product is enzyme inactivation rather than a diffusible oxidant; and, in the IMS, cytochrome *c* (*k* = 2.6 × 10^5^ M^−1^s^−1^ at pH 7.8 [68]), which oxidises 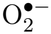 back to O_2_ and returns no peroxide at all, plus exit through VDAC [52]. Taking MnSOD at 10 *μ*M and aconitase at 10–100 *μ*M (its matrix concentration is not measured, so it is bracketed), the fraction of matrix 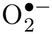 that does not become H_2_O_2_ is 1–6% at 10 nM NO and 9–13% at 100 nM. It reaches 50% only at [NO] ≈ 1 *μ*M, where NO and MnSOD remove 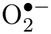 at the same rate; that is an upper bound reached with NOS fully active, not a resting value. Because mitochondria in normoxia consume NO rather than produce it, this axis is set by the cell and is under experimental control. The field therefore moves a branch whose downstream weight is set by [NO] and by Fe–S content, which is why the predicted ONOO^−^ and aconitase readouts respond while total H_2_O_2_ barely does, and why the aconitase and nitration assays of Section 4 are the sensitive ones.

### 3.5 What each product reports, and a bulk readout that keeps the partition

The branching at birth cannot be read directly in a suspension of mitochondria, because direct and dismutated H_2_O_2_ are indistinguishable once formed. What can be read are the products. Table 3 and Fig. 6A give, for the same Monte Carlo over site ensembles and weights, the change at 10 mT of the three that an experiment can access: the H_2_O_2_ formed in the matrix (direct plus dismutated, which is what an Amplex/HRP assay with SOD integrates), matrix 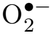 (what NO, giving ONOO^−^, and the [4Fe–4S] cluster of aconitase compete for), and their ratio.

**Table 3:** What each product reports. Change at 10 mT relative to 50 *μ*T, median [10th, 90th percentile] with default relaxation / median with slow relaxation (upper bound); Monte Carlo over site ensembles and weights (*n* = 20000), [NO] = 100 nM. H_2_O_2_ in the matrix is the direct plus dismutated H_2_O_2_, the quantity an Amplex/HRP assay with SOD integrates. Matrix 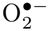 is what NO (giving ONOO^−^) and the [4Fe–4S] cluster of aconitase compete for. The last column is their ratio, the bulk readout that keeps the partition: a one-electron product (inactive aconitase, nitrotyrosine) over a two-electron product (oxidised Prx3, H_2_O_2_ efflux) measured in the same sample. For the native conditions the medians agree with Table reftab:cond (*n* = 3000) to within 0.1 and the percentiles to within 0.3 percentage points (Monte Carlo). The succinate row is not an exact zero: the computed medians are +0.004%, −0.005% and +0.008% for the three readouts, below any achievable experimental resolution, which is what makes it a usable negative control.

| condition | H<sub>2</sub>O<sub>2</sub> in matrix (Amplex) (%) | matrix O<sub>2</sub><sup>•−</sup> (→ONOO<sup>−</sup>, aconitase) (%) | one-/two-electron ratio (%) |
|---|---|---|---|
| Rest | −1.5 [−3.6, −0.7] / −3.4 | +1.9 [+0.8, +4.9] / +4.2 | +3.5 [+1.4, +8.8] / +7.8 |
| Mild exercise | −0.5 [−1.3, 0] / −0.9 | +0.4 [0, +1.2] / +0.8 | +0.9 [+0.1, +2.6] / +1.7 |
| Palmitoylcarnitine | −1.8 [−4.9, −0.4] / −4.5 | +2.6 [+0.6, +7.6] / +7.0 | +4.5 [+1.0, +13] / +12 |
| Glycerol 3-P | −1.2 [−3.3, −0.3] / −3.0 | +1.4 [+0.3, +4.1] / +3.7 | +2.6 [+0.6, +7.6] / +6.9 |
| Glutamate + malate | −1.0 [−5.4, 0] / −3.9 | +1.5 [+0.1, +6.8] / +5.2 | +2.6 [+0.1, +13] / +9.5 |
| Succinate (negative control) | < 0.01 | < 0.01 | < 0.01 |
| Complex II isolated<sup>*a*</sup> | −3.9 [−10, −0.7] / −9.6 | +24–29 [+7.3, +130] / +100 | +32–37 [+8.1, +155] / +118 |
| OGDH isolated<sup>*b*</sup> | −2.0 [−11, 0] / −7.7 | +14 [+0.4, +49] / +23 | +16 [+0.6, +70] / +39 |
| ETF/ETF-QO isolated<sup>*c*</sup> | −3.9 [−5.5, −1.7] / −5.5 | +5.1 [+2.3, +7.1] / +7.1 | +9.4 [+4.0, +13] / +13 |

Site weights: rest and mild exercise, ref. [10]; single substrates, ref. [11]; isolation protocols as in Table 6: <sup>*a*</sup>ref. [70], <sup>*b*</sup>ref. [71], <sup>*c*</sup>ref. [72] (neutral ETF radical). For a single-site condition the median moves between neighbouring members of the discrete ensemble with the random seed (complex II: +24 to +29% for O<sub>2</sub><sup>•−</sup>, +32 to +37% for the ratio); the percentiles do not.

**Figure 6:**
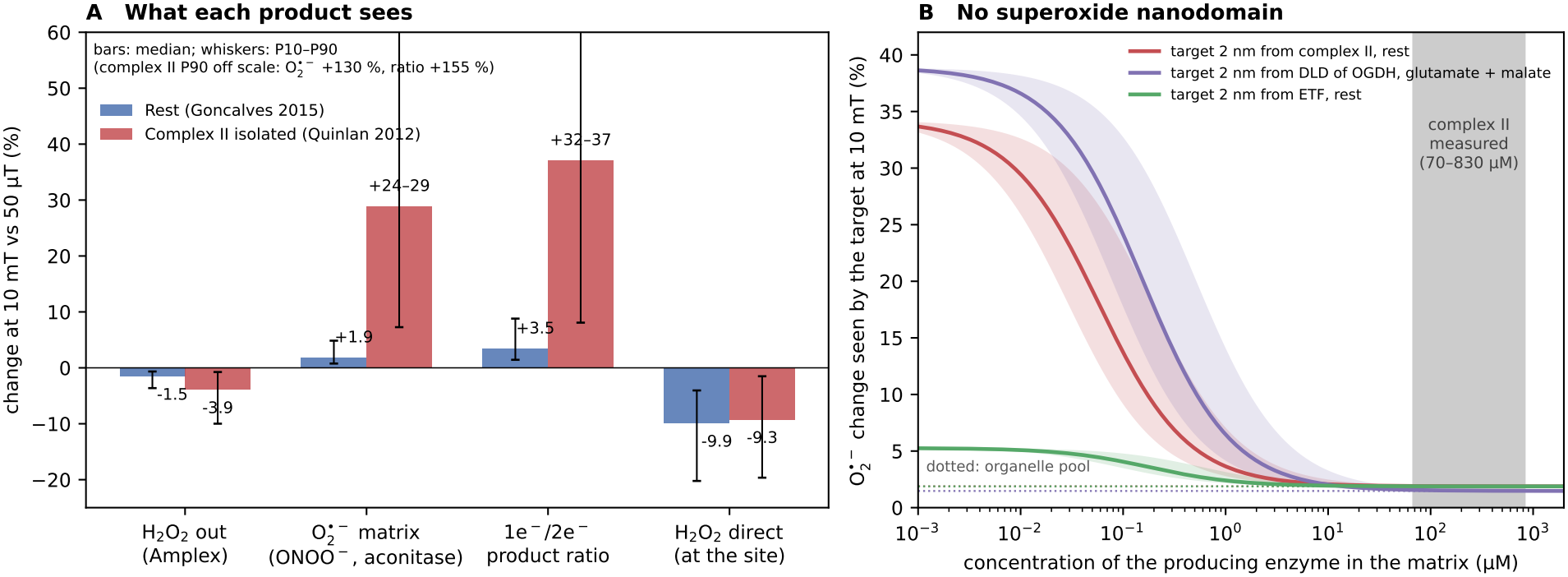
Where the field effect survives. (A) Change at 10 mT of the readouts of Table 3, at rest [10] and with production isolated at complex II [70] (median, 10th–90th percentile). The H_2_O_2_ an Amplex assay sees changes little; the one-/two-electron ratio carries twice the signal of either flux. (B) 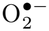 change seen by a target 2 nm from a flavin site, as a function of the concentration of the producing enzyme referred to matrix volume. Lines, *D* = 10^−5^ cm^2^s^−1^; bands, *D* = 0.3–2 × 10^−5^. Dotted lines, the organelle pool. Grey, measured complex II content divided by measured matrix volume [73–75]: at that density every target sees the pool.

The H_2_O_2_ that an Amplex assay sees changes by −1.5% [−3.6, −0.7] at rest, and by at most −1.8% in any of the native conditions. That small change is what the mechanism predicts for a total-H_2_O_2_ readout, not a limitation of the assay. Matrix 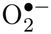 changes by about the same amount with the opposite sign, +1.9% [+0.8, +4.9]. Their ratio therefore moves by +3.5% [+1.4, +8.8], twice either flux. The ratio has a second advantage: both products scale with the number of O_2_ reduction events, so a change of total flux, which is the main non-spin confound (test T4, Section 4), cancels in the ratio. In practice the numerator is a one-electron product and the denominator a two-electron product measured in the same sample: the inactive fraction of aconitase, which at steady state is proportional to matrix 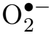 [55], or MnSOD-Tyr34 nitration at defined [NO] [69], against oxidised Prx3 or the H_2_O_2_ efflux.

Two rows of the table are controls rather than predictions of an effect. On succinate, where reverse electron transport makes site I_*Q*_ dominate, every readout changes by 0.0%: an effect seen on succinate is not this mechanism. And when a single flavin site is isolated with published protocols, the readouts separate from the native ones. Complex II gives the largest effect but the widest band (matrix 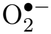 +24 to +29%, 10th–90th percentile +7 to +130%); ETF/ETF-QO gives a smaller but well-determined one, with the ratio at +9.4% [+4.0, +13] and Amplex at −3.9% [−5.5, −1.7]. Because its band does not include zero and is narrow, the ETF protocol is the most decisive single test of the mechanism in isolated mitochondria. At 5 mT the native effects are already half to two thirds of those at 10 mT, and at 1 mT all of them are ≤0.5%.

### 3.6 No superoxide nanodomain: the effect cannot be read by proximity

Matrix 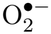 lives ∼50 *μ*s against MnSOD [7], and a target that sat next to a flavin site might be expected to see that site’s large effect rather than the diluted average. Two quantities decide whether it does. The first is how far 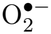 travels: with first-order loss to MnSOD (*k*_SOD_[MnSOD] = 2 × 10^4^ s^−1^) the decay length is 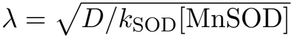, 120–320 nm for *D* = 0.3–2 × 10^−5^ cm^2^s^−1^, and 90% is consumed within 0.5–1.2 *μ*m. We found no measurement of *D* for 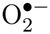 in a protein-rich medium, so it is swept; the lower end agrees with the diffusion distance of at most 0.5 *μ*m given in ref. [76]. The second is how much of what a target receives comes from its neighbour rather than from the pool. A point source of rate *q* at distance *r* gives *c*_nb_ = *q e*^−*r/λ*^*/*(4*πDN*_*A*_*r*), and the pool is *c*_pool_ = *P/*(*k*_SOD_[MnSOD]) for a volumetric production *P*. Writing *q* = *R*_*A*_*/E*_*A*_ and *P* = *R/V* for a site of type *A* with rate *R*_*A*_ out of a total *R*, enzyme content *E*_*A*_ and matrix volume *V*, the ratio is

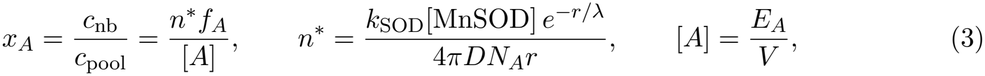

where *f*_*A*_ = *R*_*A*_*/R* is the share of matrix 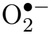 that comes from sites of type *A*. The rate constant of the target cancels: the criterion is a property of the sources, not of the target. A target then sees *δ*_seen_ = (*δ*_pool_ + *x*_*A*_*δ*_*A*_)*/*(1 + *x*_*A*_), the site effect *δ*_*A*_ only when *x*_*A*_ ≳ 1.

At 2 nm, *n*^*^ = 0.7–4.3 *μ*M over the range of *D*. Complex II carries a small share of matrix 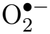 even where it carries much of the production, because it makes mostly H_2_O_2_: *f*_*A*_ = 4.4% at rest and 9.2% on palmitoylcarnitine. A nanodomain would therefore need complex II below 0.03–0.4 *μ*M in the matrix. Its measured content is 0.209 nmol mg^−1^ in rat heart mitochondria, with 0.074 (liver) and 0.330 (skeletal muscle) reported elsewhere [73], and the matrix volume is 0.40–1.09 *μ*l mg^−1^ [74, 75]: complex II is present at 70–830 *μ*M, two to four orders of magnitude above the threshold. Over all combinations, *x*_*A*_ = 4 × 10^−5^ to 6 × 10^−3^, and a target 2 nm from complex II sees at most +1.97% at rest against +1.88% for the pool (Fig. 6B). The reason is simple: each copy of complex II releases 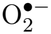 about once every 12 min at rest, and the pool is the sum of hundreds of micromolar of such slow emitters. The same holds for any abundant flavoenzyme: a protein of 100 kDa at 0.01% of a matrix protein content of 500 g l^−1^ [77] is already at 0.5 *μ*M. A target can capture a meaningful fraction of a single site’s 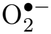 only by reacting with it before it leaves the protein, which is part of the radical-pair chemistry itself (Section 3.14), not of the bulk fate. The consequence for experiments is that the field effect on 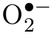-reactive targets is the organelle-average effect; it can be enlarged by changing which sites carry the flux (Section 3.9) and read through the product ratio, but not by looking closer to a site.

### 3.7 Nitric oxide decides which product reports the field

Because the field changes the branching and not the number of O_2_ reduction events, the relative change of matrix 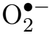 does not depend on [NO] at all: it is +1.9% at rest and +2.5% on palmitoylcarnitine at 10 mT whatever the NO concentration. What [NO] decides is how much of that change is expressed as ONOO^−^ rather than as H_2_O_2_, and therefore how large it is in the units that matter downstream (Table 4). Raising [NO] from 1 nM to 10 *μ*M raises the extra ONOO^−^ formed at 10 mT from +0.0079 to +7.6 pmol min^−1^ mg^−1^ at rest, a factor of 950, and steepens the fall of the H_2_O_2_ leaving the matrix from −1.4 to −7.5% (−3.0 to −16% with slow relaxation), because NO drains the 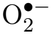 pool that would otherwise have dismutated. The effect on ONOO^−^ saturates as *f*_NO_ → 1. Since each ONOO^−^ consumes one NO, the same number is the extra NO removed by the field: at 1 *μ*M NO the organelle consumes +4.1 pmol min^−1^ mg^−1^ more NO at 10 mT than at 50 *μ*T.

**Table 4:** [NO] decides which product carries the field effect. Change at 10 mT relative to 50 *μ*T, with the normoxic site weights, so only [NO] varies. Because the field changes the branching and not the flux, the relative change of matrix 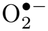 (and hence of ONOO^−^ formation) is the same in every row: +1.9% at rest and +2.5% on palmitoylcarnitine (default relaxation). What [NO] changes is the size of the effect in absolute terms and which product reports it. Each ONOO^−^ formed also consumes one NO, so ΔONOO^−^ is equally the extra NO removed. Rows above the rule are the range used elsewhere in this work; below it is the hypoxic range, where cytochrome *c* oxidase reduces nitrite to NO below ∼20 *μ*M O_2_, under metabolic and isoform control [78, 79]; those rows keep the normoxic weights and are therefore an illustration of the [NO] axis alone, not a model of hypoxia (Section 5.10).

| [NO] | *f*<sub>NO</sub> | ONOO<sup>−</sup> base<sup>*a*</sup> | ΔONOO<sup>−*a*</sup> | ΔONOO<sup>−</sup> slow<sup>*a*</sup> | H<sub>2</sub>O<sub>2</sub> out<sup>*a*</sup> | ΔH<sub>2</sub>O<sub>2</sub> (%) |
|---|---|---|---|---|---|---|
| *Rest* |  |  |  |  |  |  |
| 1 nM | 0.1% | 0.4 | +0.01 [+0.00, +0.02] | +0.02 | 310 | −1.35 / −2.95 |
| 10 nM | 0.9% | 4.1 | +0.08 [+0.03, +0.18] | +0.17 | 308 | −1.37 / −2.99 |
| 30 nM | 2.8% | 12.1 | +0.23 [+0.10, +0.52] | +0.50 | 304 | −1.41 / −3.09 |
| 100 nM | 8.7% | 37.9 | +0.73 [+0.30, +1.64] | +1.58 | 291 | −1.56 / −3.41 |
| 300 nM | 22.2% | 96.9 | +1.86 [+0.77, +4.19] | +4.03 | 262 | −1.95 / −4.26 |
| 1 μM | 48.7% | 212.8 | +4.08 [+1.68, +9.21] | +8.85 | 204 | −3.07 / −6.64 |
| 3 μM | 74.0% | 323.3 | +6.19 [+2.55, +14.00] | +13.45 | 149 | −5.04 / −10.68 |
| 10 μM | 90.5% | 395.1 | +7.57 [+3.12, +17.11] | +16.44 | 113 | −7.54 / −15.62 |
| *Palmitoylcarnitine* |  |  |  |  |  |  |
| 1 nM | 0.1% | 0.2 | +0.00 [+0.00, +0.01] | +0.01 | 163 | −1.51 / −3.85 |
| 10 nM | 0.9% | 1.8 | +0.05 [+0.01, +0.13] | +0.12 | 162 | −1.53 / −3.91 |
| 30 nM | 2.8% | 5.2 | +0.14 [+0.03, +0.39] | +0.35 | 160 | −1.58 / −4.02 |
| 100 nM | 8.7% | 16.3 | +0.43 [+0.09, +1.22] | +1.09 | 155 | −1.73 / −4.40 |
| 300 nM | 22.2% | 41.6 | +1.09 [+0.24, +3.11] | +2.78 | 142 | −2.13 / −5.37 |
| 1 μM | 48.7% | 91.4 | +2.40 [+0.52, +6.82] | +6.11 | 117 | −3.20 / −7.88 |
| 3 μM | 74.0% | 138.8 | +3.64 [+0.79, +10.37] | +9.28 | 93 | −4.89 / −11.46 |
| 10 μM | 90.5% | 169.7 | +4.45 [+0.97, +12.67] | +11.34 | 78 | −6.68 / −14.89 |

<sup>*a*</sup>pmol min<sup>−1</sup> mg<sup>−1</sup>. Medians over the Monte Carlo (10th–90th percentile for ΔONOO<sup>−</sup>). ‘slow’ is the slow-relaxation upper bound. H<sub>2</sub>O<sub>2</sub> out is the H<sub>2</sub>O<sub>2</sub> appearing in the matrix, direct plus dismutated.

Two consequences follow. First, an experiment that reads only H_2_O_2_ at low [NO] is reading the branch in which the effect is smallest and most cancelled; the same field applied where NO is abundant is reported by nitration and by ONOO^−^-sensitive probes, which integrate rather than cancel. Second, [NO] in the matrix is set by the cell and not by the organelle in normoxia, so it is an experimental variable: adding an NO donor, or a NOS inhibitor, should scale the predicted ONOO^−^ response while leaving the 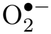 response unchanged. In hypoxia that ceases to be true, because cytochrome *c* oxidase itself reduces nitrite to NO at the inner membrane, a few nanometres from the flavin sites; that activity is gated by the adenine nucleotides and by the subunit V isoform, and both the cellular ADP/ATP ratio and the activity rise transiently after a hypoxic shift [78, 79]. The high-[NO] rows of Table 4 are therefore a reachable regime rather than a hypothetical one, although the matrix concentration actually attained in coupled mitochondria at physiological nitrite has not been measured [79]. That dissociation is itself a test of the mechanism, and it does not require resolving single sites.

### 3.8 The response depends on the metabolic state

Figure 7 applies the same three readouts to seven conditions, and Table 5 gives the values at 10 mT. The effect is largest where flavins with a large H_2_O_2_ branch dominate (fatty acids, glycerol 3-phosphate, rest, glutamate + malate: matrix 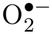 and ONOO^−^ +1.3 to +2.5% by default, +3.7 to +6.9% with slow relaxation) and vanishes where complex I dominates (succinate, through reverse electron transport at I_*Q*_; intense exercise, through I_*F*_). In absolute terms the largest change of ONOO^−^ formation is +0.9 (default) to +2.3 (slow) pmol min^−1^ mg^−1^, on glycerol 3-phosphate.

**Table 5:** Change at 10 mT relative to 50 *μ*T (median [10th, 90th percentile]; default relaxation, then slow relaxation as upper bound). Matrix 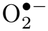 and ONOO^−^ change by the same fraction.

| condition | matrix O<sub>2</sub><sup>•−</sup> / ONOO<sup>−</sup> (%) | H<sub>2</sub>O<sub>2</sub> in matrix (%) | direct H<sub>2</sub>O<sub>2</sub> (%) | ΔONOO<sup>−</sup> (pmol min<sup>−1</sup> mg<sup>−1</sup>) |
|---|---|---|---|---|
| Rest | +1.9 [+0.8, +4.6] / +4.2 | −1.6 / −3.4 | −9.9 / −20.5 | +0.73 / +1.58 |
| Mild exercise | +0.5 / +0.8 | −0.5 / −0.9 | −16.0 / −28.3 | +0.06 / +0.10 |
| Intense exercise | +0.1 / +0.1 | −0.1 / −0.1 | −13 / −25 | ≈ 0 |
| Succinate | 0.0 / 0.0 | 0.0 / 0.0 | −13 / −25 | ≈ 0 |
| Glycerol 3-P | +1.3 [+0.3, +4.1] / +3.7 | −1.2 / −3.0 | −8.1 / −17.5 | +0.88 / +2.29 |
| Palmitoylcarnitine | +2.5 [+0.6, +7.6] / +6.9 | −1.7 / −4.4 | −8.2 / −17.5 | +0.43 / +1.09 |
| Glutamate + malate | +1.5 [+0.1, +6.9] / +5.2 | −1.0 / −3.9 | −4.5 / −18.1 | +0.23 / +0.91 |

In intense exercise and on succinate the direct H<sub>2</sub>O<sub>2</sub> is ≤2 pmol min<sup>−1</sup> mg<sup>−1</sup>, so its relative change has no practical weight.

**Table 6:** Routing production to the field-sensitive flavin sites. Change at 10 mT relative to 50 *μ*T (median [10th, 90th percentile] with default relaxation / median with slow relaxation). Same site ensembles as Table 5; only the site weights change.

| condition | matrix O<sub>2</sub><sup>•−</sup> / ONOO<sup>−</sup> (%) | direct H<sub>2</sub>O<sub>2</sub> (%) | H<sub>2</sub>O<sub>2</sub> in matrix (%) |
|---|---|---|---|
| Rest (reference, Table 5) | +1.9 [+0.8, +4.6] / +4.2 | −9.9 / −20.5 | −1.6 / −3.4 |
| II<sub>*F*</sub> only (low succinate, complexes I and III inhibited) [70] | +23.6 [+7.3, +130] / +85.5 | −8.1 / −17.5 | −3.5 / −8.9 |
| O<sub>*F*</sub> only (OGDH on 2-oxoglutarate) [71] | +14.4 [+0.4, +60.7] / +25.2 | −4.3 / −18.1 | −1.9 / −7.7 |
| O<sub>*F*</sub> 8/9 + I<sub>*F*</sub> 1/9<sup>*a*</sup> | +6.1 [+0.2, +25.0] / +18.2 | −4.3 / −18.1 | −1.8 / −6.9 |
| E<sub>*F*</sub> only (palmitoylcarnitine, malonate, myxothiazol, FCCP) [72]<sup>*d*</sup> | +5.1 [+2.3, +7.1] / +7.1 | −19.2 / −28.1 | −3.9 / −5.5 |
| E<sub>*F*</sub> 1/2 + I<sub>*F*</sub> 1/2<sup>*b*</sup> | +2.1 [+1.1, +2.9] / +3.1 | −18.4 / −28.5 | −2.0 / −2.9 |
| Rest + S3QEL<sup>*c*</sup> | +2.2 [+0.9, +5.7] / +4.9 | −10.0 / −20.6 | −1.7 / −3.8 |
| Rest + S1QEL (40%) + S3QEL<sup>*c*</sup> | +2.6 [+1.1, +6.7] / +5.9 | −10.0 / −20.6 | −1.9 / −4.2 |
| Rest + S1QEL (85%) + S3QEL<sup>*c*</sup> | +3.4 [+1.5, +8.5] / +7.7 | −10.0 / −20.6 | −2.2 / −4.9 |
| Palmitoylcarnitine + S3QEL | +4.0 [+0.9, +12.6] / +11.3 | −8.2 / −17.5 | −2.2 / −5.6 |
| Glycerol 3-P + S1QEL (85%) + S3QEL | +2.7 [+0.6, +8.4] / +7.6 | −8.1 / −17.5 | −1.8 / −4.6 |
| Glutamate + malate + S3QEL | +2.1 [+0.1, +9.3] / +7.4 | −4.5 / −18.1 | −1.2 / −4.6 |

<sup>*a*</sup>I<sub>*F*</sub> share from the 8:1 ratio of maximum capacities [71]; because DLD makes mostly H<sub>2</sub>O<sub>2</sub>, a small I<sub>*F*</sub> share (all O<sub>2</sub><sup>•−</sup>) dilutes the relative O<sub>2</sub><sup>•−</sup> change strongly. <sup>*b*</sup>The I<sub>*F*</sub> share in this protocol is given only graphically [72]; 0 and 1/2 bracket it. <sup>*c*</sup>Suppression as measured: S3QEL removes the production attributable to III<sub>*Qo*</sub> [81]; S1QEL at 10 *μ*M suppresses I<sub>*Q*</sub> by 40–85% [80]. Neither changes electron flow; the complex I flavin, which makes almost only O<sub>2</sub><sup>•−</sup> and barely responds, remains. <sup>*d*</sup>ETF with the neutral (DFT) radical, as elsewhere; with the measured anionic couplings: +2.5 [+1.2, +3.8] / +3.8% (inhib/mito\_inhib.py).

**Figure 7:**
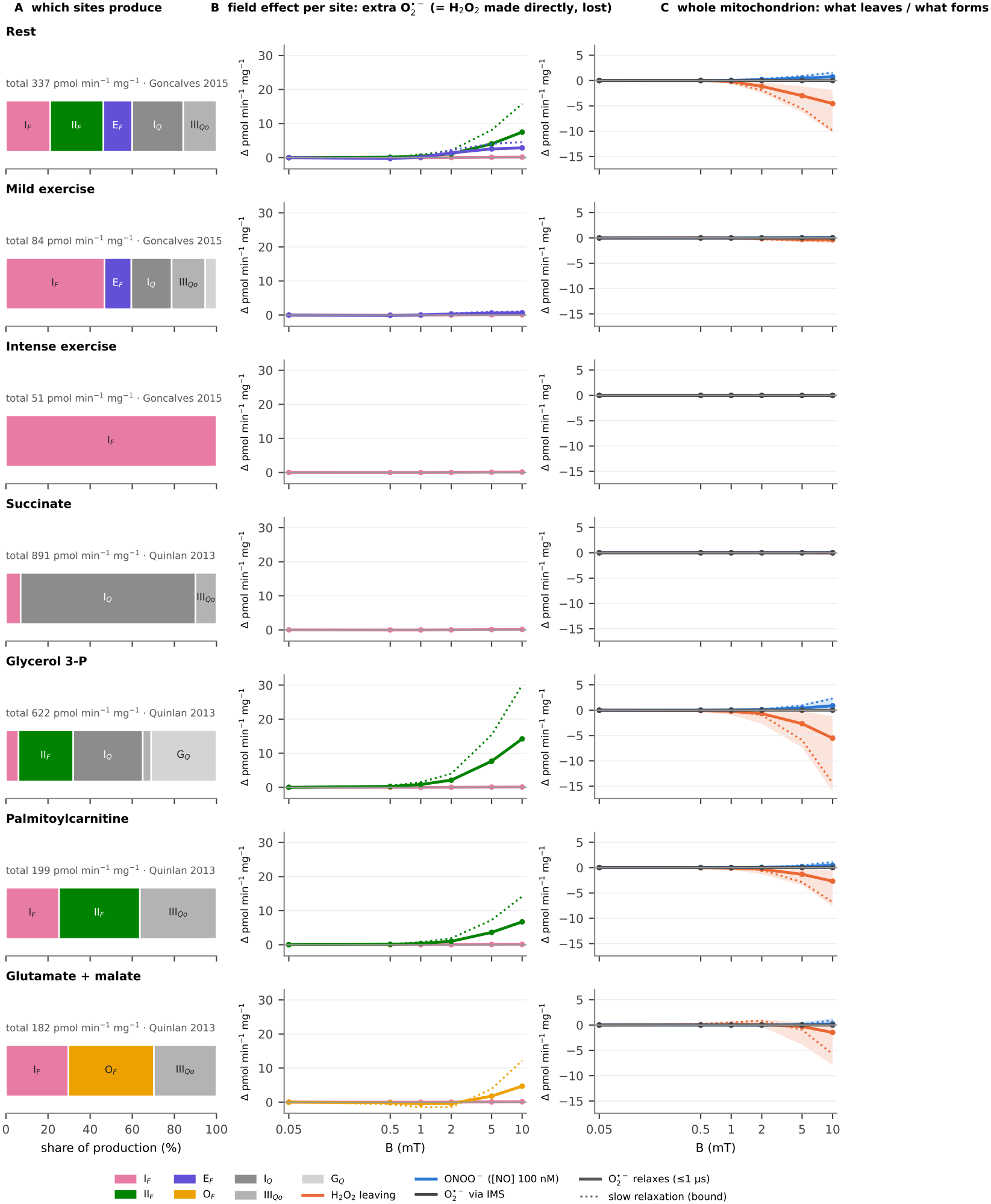
Seven metabolic conditions, same readouts and axes. (A) Share of production by site (weights from refs. [10, 11]). (B) Field effect per site: extra 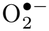 released, equal to the direct H_2_O_2_ lost. (C) Whole mitochondrion: H_2_O_2_ leaving (orange), ONOO^−^ formed (blue, [NO] = 100 nM) and 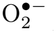 via the IMS (black). Solid: 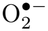 relaxation ≤ 1 *μ*s; dotted: slow relaxation (upper bound). All in pmol min^−1^ mg^−1^.

### 3.9 Routing electrons to the field-sensitive sites

The whole-mitochondrion numbers are small for two reasons, neither of which is a cancellation between sites: at 10 mT the median response of every flavin site is a rise of 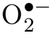 (Section 3.1). First, dilution: at rest the semiquinone sites (I_*Q*_, III_*Qo*_; 38% of production) and the complex I flavin (20%) barely respond, so only complex II and ETF carry the change. Second, cancellation between products: the field raises 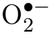 and lowers direct H_2_O_2_, and each extra 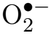 gives half an H_2_O_2_ after dismutation, so assays of total H_2_O_2_ see only part of either change. Both can be removed experimentally. Protocols developed to measure the maximum capacity of single sites in the same preparation route the measured production to one flavin: low succinate with complexes I and III inhibited, where production arises only from site II_*F*_ [70]; 2-oxoglutarate under conditions that favour the OGDH complex, which then produces about eight times the rate of site I_*F*_ [71]; and uncoupled mitochondria on palmitoylcarnitine with malonate and myxothiazol, where I_*F*_ is the only other characterized site active and the remaining 210 pmol min^−1^ mg^−1^ is assigned to ETF/ETF-QO [72]. Suppressors of the semiquinone sites (S1QEL for I_*Q*_ [80], S3QEL for III_*Qo*_ [81]) remove field-insensitive production without blocking electron flow or oxidative phosphorylation.

Table 6 applies the model to these conditions with the same site ensembles; only the weights change, and shares that the sources give only graphically are bracketed. With production routed to site II_*F*_, matrix 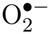 rises by +24 to +29% [+7, +130] at 10 mT (+86 to +100% with slow relaxation), an order of magnitude more than at rest. For a single-site condition the median moves between neighbouring members of the 44-member complex II ensemble with the random seed, while the percentiles do not (Table 3). The OGDH protocol gives +14% (+6% if I_*F*_ contributes one ninth of the rate), and ETF +5%, with the largest fall of direct H_2_O_2_ (−19%). With the measured efficacies of the suppressors (S3QEL removes the III_*Qo*_ production, S1QEL 40–85% of the I_*Q*_ production), suppressing the semiquinone sites at rest raises the effect only from +1.9 to +2.6–3.4% (+5.9 to +7.7% with slow relaxation): the complex I flavin, which makes almost only 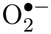 and barely responds, then dominates the matrix 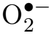 pool. On palmitoylcarnitine, where III_*Qo*_ carries a third of the production, S3QEL alone raises it to +4.0% (+11% with slow relaxation). In all of these conditions the total H_2_O_2_ formed in the matrix changes by only −1 to −4% (−3 to −9% with slow relaxation), so the two products have to be measured separately. The calculation assumes that an inhibitor changes how much flux reaches each site but not the spin partition of each O_2_ reduction event at that site; inhibitors that change the redox state of the flavin could also change which radical meets O_2_, and the FCCP protocol for ETF compromises the glutathione system [72].

### 3.10 What the result depends on

A one-at-a-time sensitivity analysis (Fig. 8) ranks the inputs. The identity of the O_2_ reductant at complex II dominates: if it is an Fe–S cluster [28] rather than the flavin [27], the effect at rest falls from +2.4 to +0.5% and disappears on fatty acids and glycerol 3-phosphate. Second is the relaxation of bound 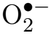 (≤ 30 ns versus ≥ 1 *μ*s changes the effect three- to six-fold). Pair distance and partition window at complex II come next; the SEM of the weights, the ETF parameters and the E3 radical form matter less; complex I geometry and radical form do not matter. The ETF radical form was checked separately: replacing the neutral DFT couplings by the measured couplings of the anionic semiquinone [21], which human ETF stabilises [34, 35], halves the ETF response at 5–10 mT and lowers matrix 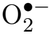 at rest from +1.9 to +1.6% at 10 mT (slow relaxation: +4.2 to +3.7%) and in mild exercise from +0.5 to +0.3%; the other conditions do not contain ETF and are unchanged. *Convention for central values*. Table 5 and the text give Monte Carlo medians over site members and weights (rest, 10 mT: +1.9%). Figs. 8 and 10C use the deterministic mean over members with the mean weights (+2.4%), and Fig. 9 the subset of members that were also run with isotopes (+2.25%). The three differ by less than the 10th–90th percentile band (+0.8 to +4.6%); relative comparisons within a figure are unaffected.

**Figure 8:**
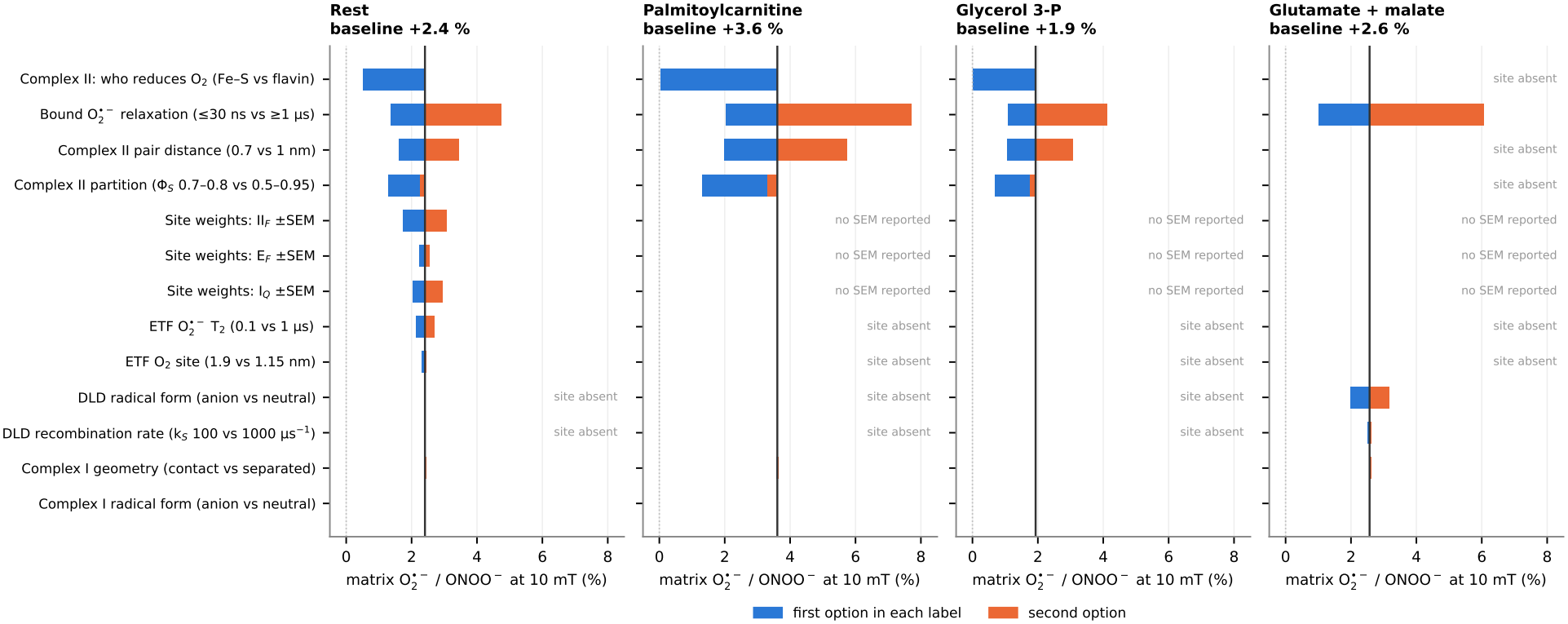
Sensitivity. Matrix 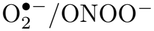 change at 10 mT when one input is moved between the two options in each label (blue: first, orange: second); vertical line: central value.

**Figure 9:**
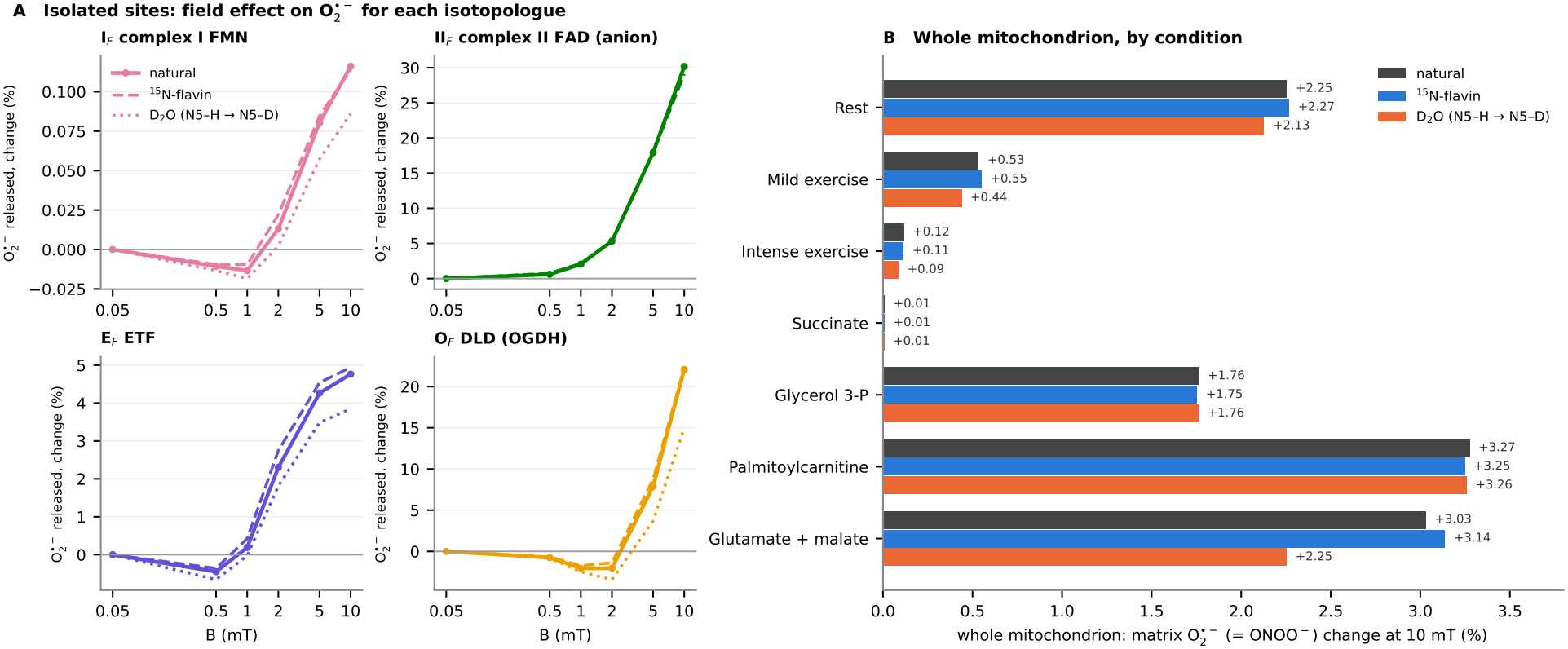
Isotope substitution. (A) Isolated sites: 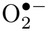 change versus field for natural, ^15^N-flavin and D_2_O (N5–H→N5–D). (B) Whole mitochondrion, matrix 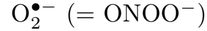 at 10 mT, paired ensemble.

**Figure 10:**
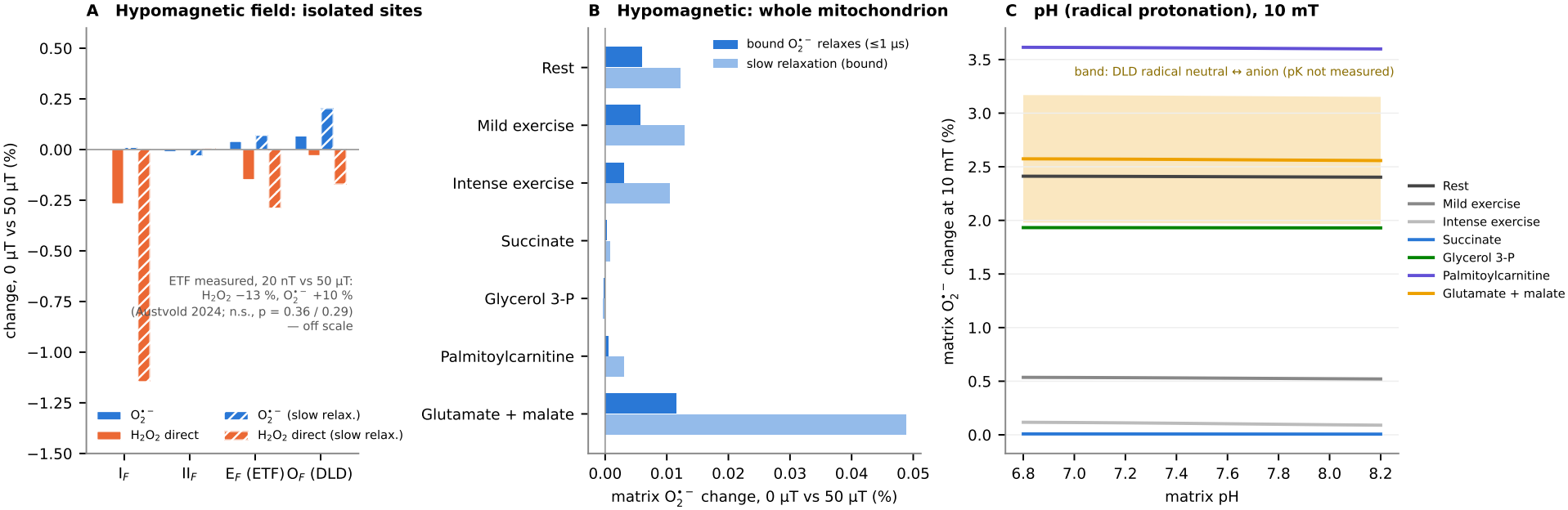
Hypomagnetic field and pH. (A) Isolated sites, 0 versus 50 *μ*T. (B) Whole mitochondrion, matrix 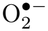. (C) Effect at 10 mT versus matrix pH; band: E3 radical neutral to anion.

### 3.11 Isotopes and pH

Replacing N5–H by N5–D (D_2_O) can only act on a neutral semiquinone, because the anion has no exchangeable N5 proton. It lowers the 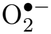 response of the neutral E3 radical (+22 → +15%) and leaves complex II unchanged (+30%), whose semiquinone is anionic [26]. For ETF the answer depends on the radical form. With neutral couplings D_2_O lowers the 5 mT response to 0.5–0.8 of its value (DFT set +2.5 → +1.9%, measured set +2.4 → +1.3% at *T*_2_ = 0.1 *μ*s); with the anionic semiquinone that human ETF stabilises [34, 35] it cannot change at all. The D_2_O response of the purified enzyme is therefore a direct test of the reactive radical form. The anion also changes the shape of the ETF response: released 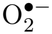 *falls* at 1 mT (−1.1 to −2.2%) and rises by +1.0 to +2.8% at 5 mT, about half the neutral value, while the hypomagnetic effect stays ≤ 0.2%. ^15^N-flavin shifts the response of individual ETF sites by less than one percentage point at 5–10 mT, with a sign that depends on the 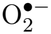 position (−0.4 to +0.8 points with neutral and −0.8 to +0.5 with anionic couplings), and the shifts nearly cancel over the sites (+0.2 and −0.1 points at 10 mT): larger couplings with spin 1/2 largely compensate. In the whole mitochondrion only glutamate + malate, where the E3 dominates, shows a D_2_O effect (+3.0 → +2.3%; Fig. 9). Matrix pH between 6.8 and 8.2 changes the effect by *<* 0.03 points except through the unknown protonation state of the E3 radical (band +2.0 to +3.2% on glutamate + malate; Fig. 10C). Kinetic isotope effects of D_2_O on *k*_*S*_ and *k*_*E*_ are not modelled; they shift the baseline and must be separated with a zero-field control.

### 3.12 Hypomagnetic field

Removing the geomagnetic field (0 versus 50 *μ*T) changes matrix 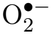 by ≤ 0.05% in every condition, and the single-site responses by ≤ 0.3% except the small H_2_O_2_ branch of complex I (−1.15% with slow relaxation) (Fig. 10A,B). This agrees with the non-significant ETF measurement of Austvold *et al*. (20 nT versus 50 *μ*T: H_2_O_2_ −13%, 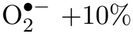, *p* = 0.36 and 0.29) [14], and with the upper bounds derived for weak fields by Hore [82].

### 3.13 Dose–response from zero field to 7 T: a window at tens of millitesla

To ask where, if anywhere, the field acts, we computed the static-field response from 0 to 7 T at the four flavin sites and in the organelle (Fig. 11; 162, 135, 192 and 27 members for I_*F*_, II_*F*_, DLD and ETF; medians with 10th–90th percentiles). At 10 mT this calculation reproduces the full model (complex II +28.6% against +28.9%; matrix 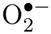 at rest +1.8% against +1.9%). The curve has four parts. Below about 0.2 mT the change is at most a few tenths of a percent at any site. Near 1 mT it is small and of mixed sign (complex II +1.1% [−0.3, +8.7], DLD −1.0% [−6.5, +0.3]). Between 5 and 100 mT it rises to a maximum at 20–30 mT: complex II +34% [+8, +183], DLD +14% [−1, +55], ETF +4.4% [+2.4, +6.5], complex I +0.1%. In the organelle, matrix 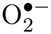 rises by +2.1% [+0.8, +6.5] at rest and +3.2% [+0.7, +13] on palmitoylcarnitine, and the ratio of matrix 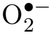 to H_2_O_2_ by about twice as much (+3.9% and +5.6%). The maximum is robust: every complex II and ETF member, and 89% of the DLD members, respond positively at 20 and 30 mT. Above about 100 mT the difference in *g* between 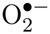 and the semiquinone drives singlet–triplet mixing at a rate that grows with the field, more pairs recombine to H_2_O_2_, and the response falls; the median crosses zero near 180 mT for DLD, 670 mT for complex II and 1 T for the organelle at rest. On succinate the response stays within ±0.05% at every field. The sign at magnetic-resonance fields depends on the relaxation of bound 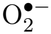: at 3 T complex II gives +126% for *T* = 1 *μ*s and −30% for *T* = 10 ns, so a measurement at 1.5 or 3 T would report the parameter that this model constrains least. An effect of this mechanism should therefore be sought in that window, and 20–30 mT is reached with permanent magnets beside a cuvette or a culture dish.

**Figure 11:**
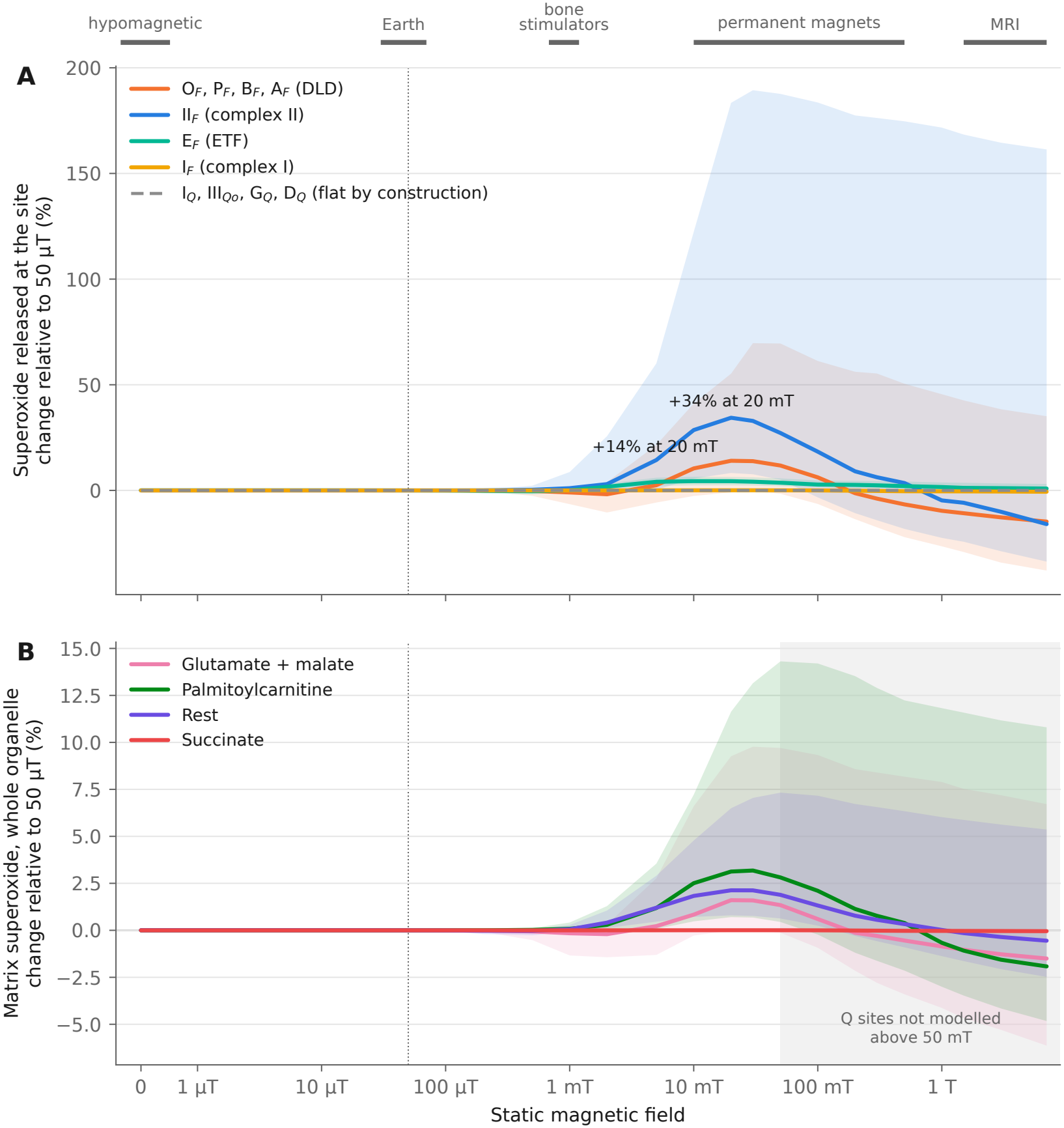
Static-field dose–response, 0 to 7 T. (A) 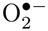 released at the flavin sites, change relative to 50 *μ*T: median (line) and 10th–90th percentiles (band) over ensemble members; the semiquinone sites are field-independent by construction. (B) Matrix 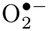 of the whole organelle in four substrate conditions (weights of Table 2). Bars above (A) mark hypomagnetic chambers, the geomagnetic field, clinical bone stimulators (0.68–1.19 mT [83]), permanent magnets and MRI. Above 50 mT the semiquinone sites were not modelled (shaded).

### 3.14 A third radical does not rescue weak fields

The weak-field response of a two-radical flavin–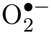 pair is small because 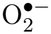 relaxes fast and carries no hyperfine coupling. A third radical can remove both limits in principle, provided it reacts spin-selectively with the flavin, is a doublet that relaxes slowly, and is close enough to react within the lifetime of the pair [17]. The last condition is where a real mitochondrion fails. A free radical needs ≳0.1 mM to react with a bimolecular rate constant of 10^9^ M^−1^s^−1^ within 10 *μ*s; nitric oxide, ascorbyl and other diffusible radicals are orders of magnitude below that. A bound radical reacts fast only within ∼1 nm, where its dipolar coupling to the flavin is of the order of millitesla, far above the geomagnetic field.

#### ETF-QO

With the ubisemiquinone 8.5 Å from the flavin and no dipolar coupling, the reduced scheme reproduces the large hypomagnetic effects reported for radical triads (−22%). With the real dipolar coupling (3.0 mT at 0.85 nm) and *J* = 0 they fall to ≤ 0.13%. Over 1596 parameter sets the weak-field response survives only in a narrow window where *J* cancels the dipolar term (*J* ≈ 4–7 mT, ±1 mT), with the dipolar axis along the ring normal and a pair lifetime of 10 *μ*s; there the hypomagnetic effect reaches −4 to −7%. With relaxation of either radical at *T* = 1 *μ*s it drops to ≤ 0.3% (and ≤ 1.1% at *T* = 10 *μ*s), while 0.5 and 5 mT still give +0.2 to +4.8% and −6.6 to +19.5%.

#### Tyrosines

All four flavoenzymes have a tyrosine in van der Waals contact with the isoalloxazine (Table 7); in ETF-QO, Tyr277 is 5 Å from N5, the site of reaction with O_2_. These residues could reduce or oxidise the flavin at up to 10^12^–10^13^ s^−1^, but their dipolar couplings are 1.8–4.6 mT, 40–90 times the geomagnetic field. In ETF, the reduced scheme gives a hypomagnetic effect of ≤ 0.24% for all five tyrosines (coherent upper bound) and ≤ 0.63% with relaxation, against −6 to −33% at 5 mT.

**Table 7:** Aromatic residues closest to the flavin in the four mitochondrial flavoenzymes. *R*: edge-to-edge distance; N5: closest ring atom to flavin N5; *r*: centre-to-centre distance and its angle with the ring normal; *D*: point-dipolar coupling; *k*_max_: Moser–Dutton maximal electron-transfer rate.

| enzyme (PDB) | residue | *R* (Å) | N5 (Å) | *r* (Å) | angle | *D* (mT) | log<sub>10</sub> *k*<sub>max</sub> |
|---|---|---|---|---|---|---|---|
| ETF, human (1EFV) | Tyr B16 | 3.6 | 7.9 | 8.5 | 73° | 3.1 | 13.0 |
|  | Tyr A275 | 7.2 | 11.5 | 12.9 | 69° | 0.87 | 10.8 |
| ETF-QO, porcine (2GMH) | Tyr 277 | 3.6–3.8 | 4.9–5.1 | 9.6–9.9 | 66° | 1.9–2.1 | 13.0 |
|  | Tyr 581 | 8.7–9.1 | 12.4–12.6 | 11.5–11.7 | 50° | 1.2 | 9.8 |
| complex II, porcine (1ZOY) | Tyr A366 | 5.4 | 8.2 | 7.4 | 26° | 4.6 | 11.9 |
|  | Tyr A217 | 12.1 | 16.6 | 14.2 | 38° | 0.65 | 7.9 |
| DLD, human (1ZMD) | Tyr 359 | 3.5–3.7 | 6.1–6.3 | 10.0 | 76° | 1.85 | 13.0 |
|  | Tyr 19 | 11.3–11.6 | 13.3 | 13.1 | 54° | 0.83 | 8.3 |

Ranges cover the crystallographic copies. Metal centres: ETF-QO [4Fe-4S] at 11.5 Å, complex II [2Fe-2S] at 11.0 Å (edge).

#### Tyr→Phe mutants

The full three-radical model was run for twelve tyrosines within 15 Å of the flavin (the two closest per enzyme are in Table 7; all are listed in the SI) and for the Phe mutant (Fig. 12; 150 parameter sets). Three results hold in every enzyme. (i) *The tyrosine never creates weak-field sensitivity*. The hypomagnetic effect of the wild type is always at or below that of the mutant: ≤ 0.05% for both with *T*_*B*_ = 10 ns, 0.14–0.33% against 0.34% with *T*_*B*_ = 100 ns, and 0.5–2.1% against 2.3% with *T*_*B*_ = 1 *μ*s (an optimistic bound for bound 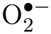; the three-nucleus flavin of this model also overstates weak-field effects relative to the five-nucleus flavin of Section 3.12, so only the comparison between wild type and mutant is meaningful). (ii) *The mutation changes the millitesla response, and with fast tyrosyl chemistry it inverts it*. At 5 mT the Phe mutant raises released 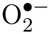 by +0.31, +2.0 and +6.0% for *T*_*B*_ = 10 ns, 100 ns and 1 *μ*s. With *k*_*X*_ = 10 *μ*s^−1^ the wild type gives −0.6 to −2.0% at *T*_*B*_ = 10 ns for 10 of the 12 tyrosines and −0.55 to −1.0% at 100 ns for 8 of them: opposite sign, and two to six times larger in magnitude at 10 ns. The exceptions are the tyrosines with the largest dipolar couplings (ETF B16, complex II Tyr366). With slow relaxation (*T*_*B*_ = 1 *μ*s) the sign is kept and the mutation multiplies the response by 1.2–6. (iii) *The largest effect of the mutation is not magnetic*. The direct H_2_O_2_ yield is 0.225–0.245 in the mutant and 0.147–0.200 in the wild type with *k*_*X*_ = 10 *μ*s^−1^ (0.211–0.237 with *k*_*X*_ = 1 *μ*s^−1^): removing the tyrosine can raise direct H_2_O_2_ by up to 50%, a baseline shift that must be separated from the field effect with a zero-field control. Flavin and tyrosyl relaxation (*T* = 1 *μ*s) changes these values by less than 0.5 points. The result does not depend on the radical form: with the measured anionic couplings (N5, N10, H6 [21]) the Phe mutant gives +0.24 and +1.16% at 5 mT for *T*_*B*_ = 10 and 100 ns, and with *k*_*X*_ = 10 *μ*s^−1^ the wild type is negative for 10 of 12 tyrosines in both cases (down to −1.8%); the hypomagnetic effect of the wild type exceeds that of the mutant in one case only, by 0.04 points (ETF Tyr A235, the farthest tyrosine). Tyr→Leu and Tyr→Ala mutants of human ETF *β*Tyr16, the tyrosine in contact with the flavin C8 methyl, have already been expressed and change the flavin potentials only slightly [34]; they are available for this test.

**Figure 12:**
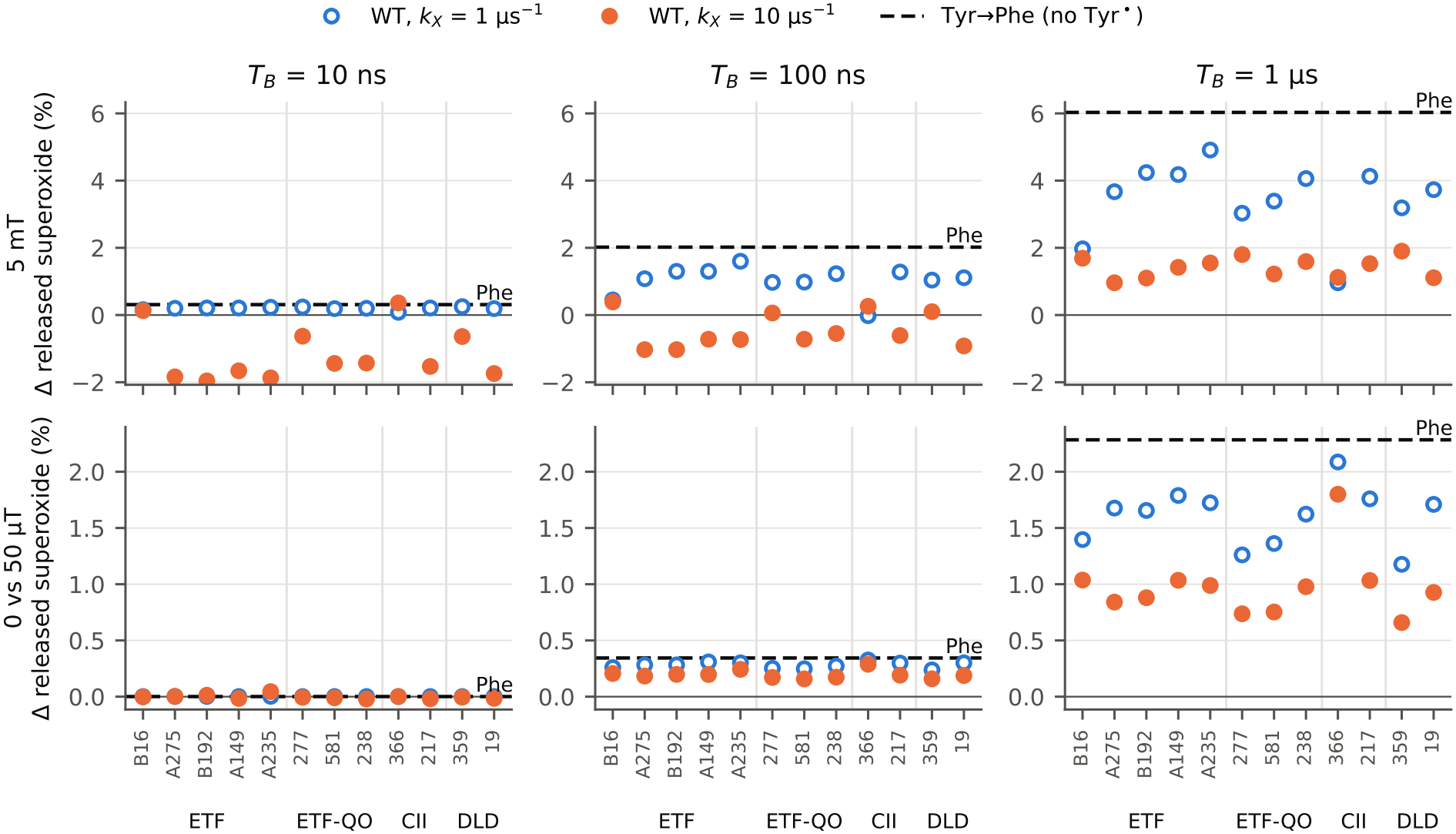
In-silico Tyr →Phe mutants in the four flavoenzymes. Change of released 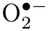 relative to 50 *μ*T at 5 mT (top) and at zero field (bottom), for three 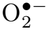 relaxation times *T*_*B*_. Circles: wild type with the tyrosyl radical at each structural position (within each enzyme ordered from closest to farthest), open for *k*_*X*_ = 1 and filled for *k*_*X*_ = 10 *μ*s^−1^. Dashed line: Phe mutant (no tyrosyl channel), which in this model does not depend on the protein. Neutral flavin (N5, N10, H5), *k*_*S*_ = *k*_*T*_ = 5 *μ*s^−1^, no flavin or tyrosyl relaxation, 12 field directions.

### 3.15 Time-dependent fields

For pulses of milliseconds, as in most clinical PEMF devices, the pair sees a quasi-static field and the response is the time average of the static one: at rest, a 10 mT square wave gives +0.98% at 50% duty and +0.20% at 10% duty, against +1.95% for the static field, and a 10 mT sinusoid gives +1.4%. A slow pulse can never exceed the static field of the same peak. For nanosecond-to-microsecond pulses and for RF the spin dynamics must be propagated in time. For pulse trains of 20 ns to 2 *μ*s (10 mT peak, 18 members, 8 orientations, 10 birth phases; Fig. 13) the response never exceeds either reference, the slow limit (duty × static response) or the fast limit (static response at the time-averaged field). At 2 *μ*s it equals the slow limit, as expected. As the pulses shorten it falls below both, and with 20 ns pulses at 50% duty the 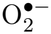 change is *reversed* in 12 of 18 members: for example −13% at complex II (*k*_*S*_ = 100, *k*_*E*_ = 1 *μ*s^−1^, *T* = 1 *μ*s), where the slow limit gives +87%, the averaged field +117% and the static peak +174%; −36% at the E3 flavin and −3.5% at ETF. The result is converged in the time step (2 to 0.25 ns) and was reproduced by direct integration of the Liouville equation (DOP853, without Laplace transform, eigenbasis or splitting) to ≤ 1.2 × 10^−5^ in the yield: −20.02% at complex II and −42.35% at the anionic DLD flavin by both methods. At 10 mT, therefore, fast switching shrinks or inverts the effect but does not amplify it. RF at 1.4 MHz has no effect at 20 *μ*T (0.00%) and changes 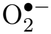 by −4.6 to +0.7% at 0.5 mT. A systematic sweep (widths 10 ns to 5 *μ*s, duty 10–50%, unipolar and bipolar trains, peaks of 1 and 10 mT; same 18 members) shows that at 1 mT fast switching does more than the static field, in the opposite direction. A bipolar train of ±1 mT with half-periods of 10–20 ns lowers 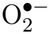 release by 17–19% at the DLD flavin (median; range −41 to −6%), 4–5% at complex II and about 3% at ETF, against −5.6%, +1.7% and +1.0% for a static 1 mT field; direct integration reproduced the DLD value (−16.657% against −16.656%). Such a train is a radio-frequency field of 25–50 MHz, close to the hyperfine frequencies of the flavin radical (1 mT corresponds to 28 MHz), and it acts by driving singlet–triplet mixing rather than through its magnitude: with 10 ns pulses the response is nearly the same at 1 and 10 mT peak. The effect falls roughly with the square of the amplitude: at the DLD flavin with 10 ns half-periods it is −4 to −6% at ±0.3 mT, −0.7 to −0.9% at ±0.1 mT and −0.1% at ±30 *μ*T. A continuous sine at 27.12 MHz, the carrier of clinical pulsed radio-frequency devices [84], gives the same picture: ≤ 0.02% at every site at 5 *μ*T (our estimate of the magnetic amplitude of such a device from its reported induced electric field of 3 V m^−1^), −0.2 to −1.8% at 0.3 mT and −2 to −11% at 1 mT (medians by site). These are single-site results; scaled by the rest weights they correspond to roughly −0.2 to −1% of matrix 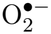 (an estimate, not an integration).

**Figure 13:**
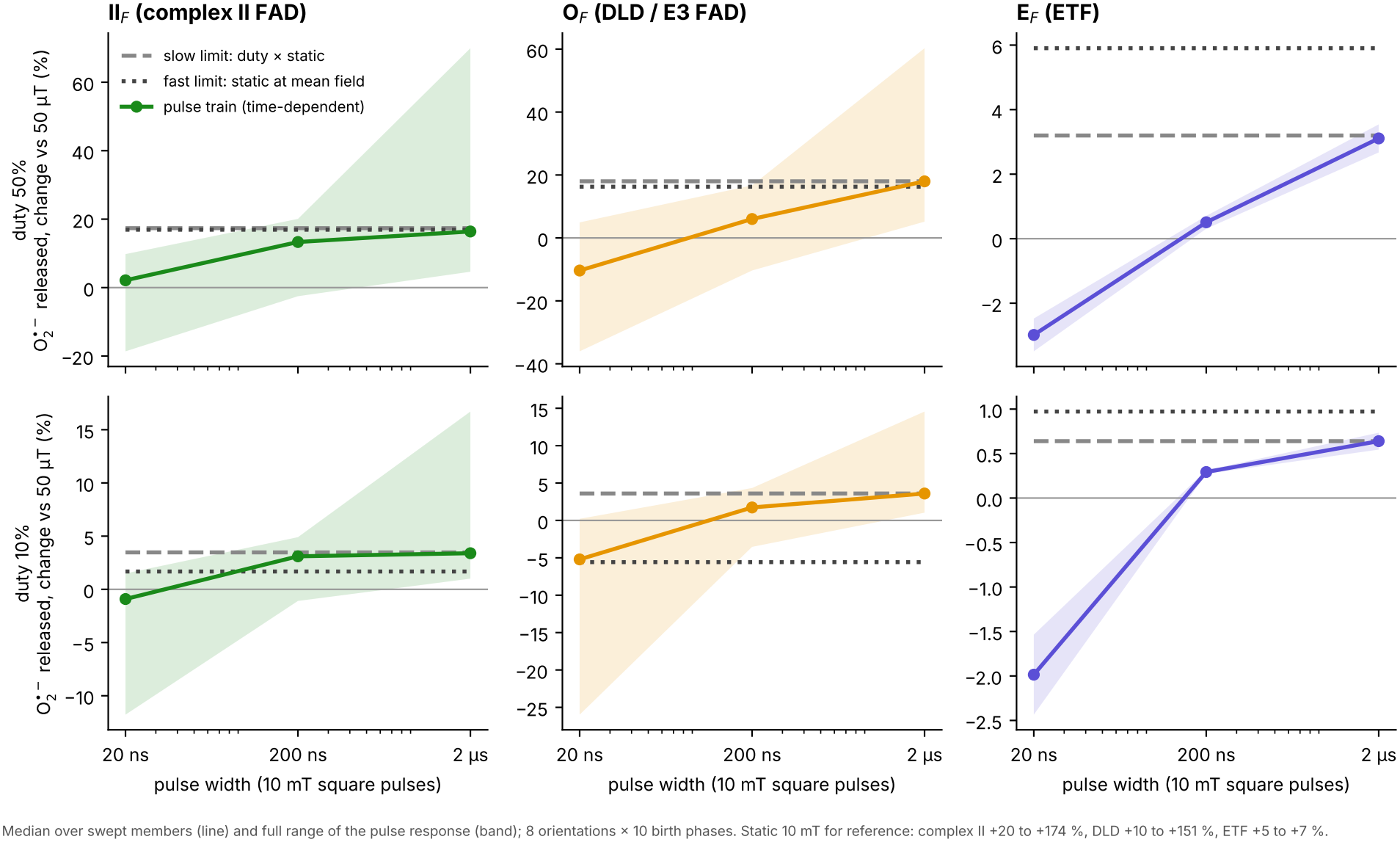
Fast pulse trains. 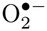 change for 10 mT square pulses of 20 ns to 2 *μ*s at 50% (top) and 10% (bottom) duty, versus the slow limit (dashed: duty × static) and the fast limit (dotted: static at the mean field). Line: median over swept members; band: full range. Preliminary (18 members; see text).

### 3.16 From the source to a redox effector: a rheostat

What reaches the cytosol is H_2_O_2_, and its basal level is about 2 nM [60]. At steady state a change *d* of the mitochondrial source moves the cytosolic pool by *fd*, where *f* is the mitochondrial share of the pool. At 10 mT, *d* = −1 to −4%, so the pool changes by 0.2–4% (≤0.09 nM) for *f* = 0.2–1. Thiol sensors that work in this range without a threshold, peroxiredoxin 2 [62] and PTP1B [63], translate the change one to one into their oxidised fraction. A channel with a high threshold does not see it: TRPM2 needs H_2_O_2_ some 5 × 10^4^ times above the basal pool [64]. Inside the matrix the effect is larger and of the opposite sign: matrix 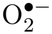 and ONOO^−^ rise by 1–7% (Table 5), and at single sites by up to 30%. The field is therefore a graded, bidirectional handle on the one-electron versus two-electron character of mitochondrial oxidant output, not an on/off switch.

## 4 How to tell a spin effect: seven tests applied to published work

The experimental literature on weak magnetic fields and reactive oxygen species keeps growing, and so does the gap between the size of the reported effects and what any proposed mechanism delivers. We use the whole-mitochondrion model to turn that gap into tests. Five of the seven tests below do not depend on the model: they follow from symmetry, from stoichiometry, from the measured electron leak, or from an exact bound on the singlet yield. The remaining two compare reported magnitudes and signs with the model.

### 4.1 Physical admissibility of non-spin mechanisms

A field can bias a reaction at thermal equilibrium only through an energy comparable with *k*_*B*_*T* (4.28 × 10^−21^ J at 310 K). Figure 14a shows, for each candidate mechanism, the field at which that energy is reached (constants and sources in the SI).

**Figure 14:**
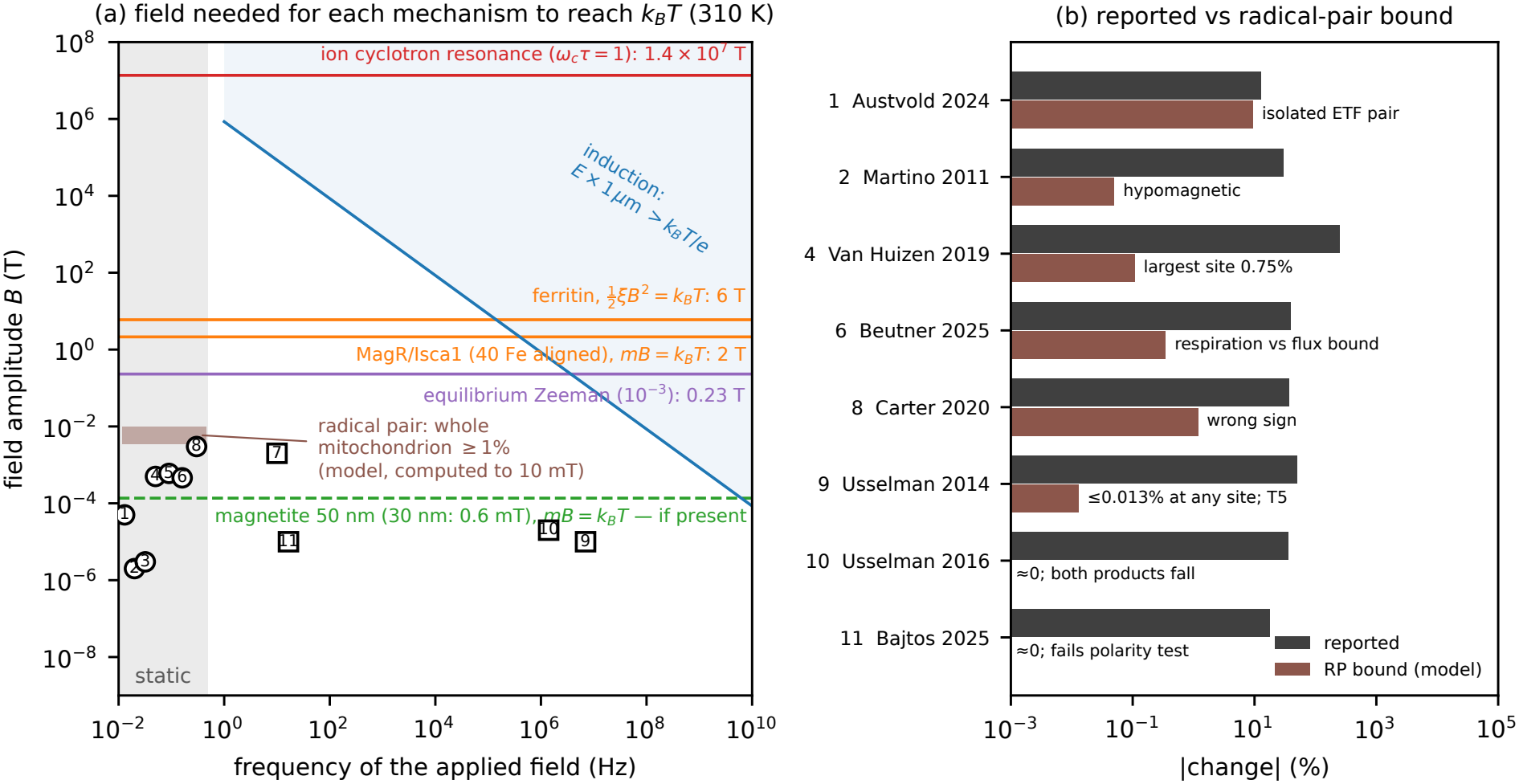
(a) Field amplitude at which each candidate mechanism reaches *k*_*B*_*T* at 310 K, as a function of the frequency of the applied field; the grey column is static fields. Numbered symbols are the exposures of the studies in Table 8 (circles, static; squares, oscillating). Only the radical pair (computed band) and magnetite, if present, are admissible at the fields used. (b) Reported change against the largest change allowed by the radical-pair model for the same field contrast. The labels give the comparison used for each study or the test it fails (Table 8).

- *Equilibrium Zeeman shifts* of any paramagnetic centre (radical, iron–sulfur cluster, heme, O_2_): the fractional shift of a population ratio is *gμ*_*B*_*B/k*_*B*_*T* = 4.3 × 10^−6^ at 1 mT; a 10^−3^ shift needs 0.23 T (0.05 T for a high-spin *S* = 5*/*2 heme).
- *Ferritin*, including mitochondrial ferritin, is superparamagnetic with magnetizability 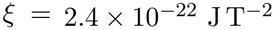 [3]; 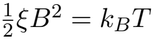 requires 6 T.
- *The MagR/Isca1 iron–sulfur assembly complex*, a mitochondrial protein, with all 40 iron spins aligned (a generous bound [3]), reaches *mB* = *k*_*B*_*T* at 2 T.
- *Ion cyclotron resonance* [85] requires the cyclotron period to be shorter than the momentum-relaxation time of the ion. For an ion in water, with *τ* = *mD/k*_*B*_*T* from the Einstein relation, *ω*_*c*_*τ* ≥ 1 gives *B* ≥ *k*_*B*_*T/*(*zeD*), independent of the ion mass: 1.4×10^7^ T for K^+^ and 1.7×10^7^ T for Ca^2+^. At 45 *μ*T, *ω*_*c*_*τ* ≈ 3 × 10^−12^. An ion held in a channel is coupled more strongly to its surroundings, not less, so its momentum relaxation is not slower.
- *Faraday induction* acts only through time-varying fields. For a 1-cm loop (the scale of a culture dish), the voltage induced across a 1-*μ*m organelle is 5 × 10^−5^ *k*_*B*_*T/e* for the 1.4 MHz, 20 *μ*T field of ref. 15, and 2 × 10^−10^ *k*_*B*_*T/e* for the 16.5 Hz, 10 *μ*T field of ref. 86.
- *Single-domain magnetite* is the exception: *mB* = *k*_*B*_*T* at 0.14 mT for a 50-nm particle and 0.6 mT for 30 nm [87]. It is admissible energetically, but only if magnetite is present and mechanically coupled to the readout. That is testable (below).

**Table 8:**
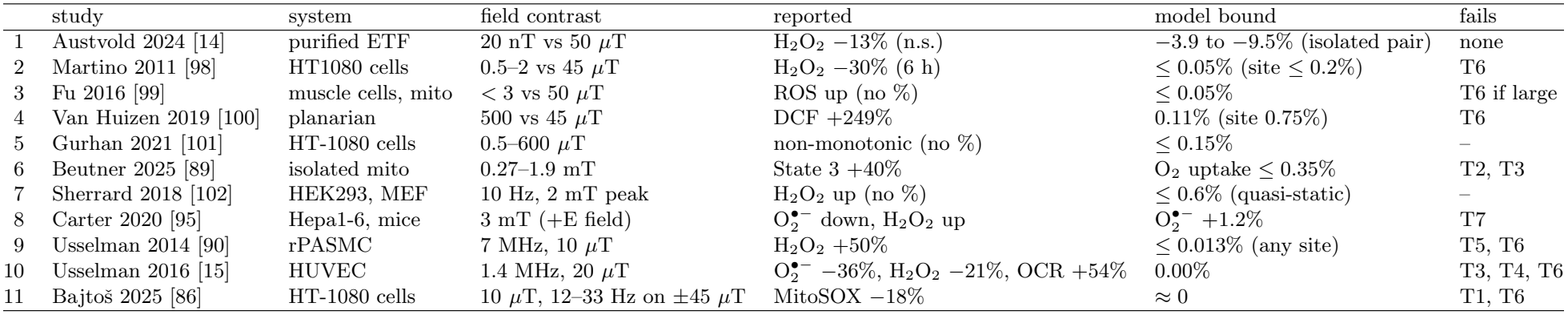
Published studies, the field contrast used, the reported change, the largest change allowed by the radical-pair model for the same contrast, and the tests failed.

|  | study | system | field contrast | reported | model bound | fails |
|---|---|---|---|---|---|---|
| 1 | Austvold 2024 [14] | purified ETF | 20 nT vs 50 *μ*T | H<sub>2</sub>O<sub>2</sub> −13% (n.s.) | −3.9 to −9.5% (isolated pair) | none |
| 2 | Martino 2011 [98] | HT1080 cells | 0.5–2 vs 45 *μ*T | H<sub>2</sub>O<sub>2</sub> −30% (6 h) | ≤ 0.05% (site ≤ 0.2%) | T6 |
| 3 | Fu 2016 [99] | muscle cells, mito | < 3 vs 50 *μ*T | ROS up (no %) | ≤ 0.05% | T6 if large |
| 4 | Van Huizen 2019 [100] | planarian | 500 vs 45 *μ*T | DCF +249% | 0.11% (site 0.75%) | T6 |
| 5 | Gurhan 2021 [101] | HT-1080 cells | 0.5–600 *μ*T | non-monotonic (no %) | ≤ 0.15% | – |
| 6 | Beutner 2025 [89] | isolated mito | 0.27–1.9 mT | State 3 +40% | O<sub>2</sub> uptake ≤ 0.35% | T2, T3 |
| 7 | Sherrard 2018 [102] | HEK293, MEF | 10 Hz, 2 mT peak | H<sub>2</sub>O<sub>2</sub> up (no %) | ≤ 0.6% (quasi-static) | – |
| 8 | Carter 2020 [95] | Hepa1-6, mice | 3 mT (+E field) | O<sub>2</sub><sup>•−</sup> down, H<sub>2</sub>O<sub>2</sub> up | O<sub>2</sub><sup>•−</sup> +1.2% | T7 |
| 9 | Usselman 2014 [90] | rPASMC | 7 MHz, 10 *μ*T | H<sub>2</sub>O<sub>2</sub> +50% | ≤ 0.013% (any site) | T5, T6 |
| 10 | Usselman 2016 [15] | HUVEC | 1.4 MHz, 20 *μ*T | O<sub>2</sub><sup>•−</sup> −36%, H<sub>2</sub>O<sub>2</sub> −21%, OCR +54% | 0.00% | T3, T4, T6 |
| 11 | Bajtoš 2025 [86] | HT-1080 cells | 10 *μ*T, 12–33 Hz on ±45 *μ*T | MitoSOX −18% | ≈ 0 | T1, T6 |

Between nanotesla and tens of millitesla, therefore, only two physical transducers survive: spin-selective radical-pair kinetics, which escapes the thermal argument because it acts on non-equilibrium spin dynamics, and permanent magnetic particles.

Between nanotesla and tens of millitesla, therefore, only two physical transducers survive: spin-selective radical-pair kinetics, which escapes the thermal argument because it acts on non-equilibrium spin dynamics, and permanent magnetic particles.

### 4.2 Model-independent tests

#### T1. Polarity

The singlet yield of a radical pair in a static field is invariant under **B** → −**B**, a consequence of time-reversal symmetry, for any hyperfine tensor, dipolar or exchange coupling, spin-selective recombination and random-field relaxation [88]. With an added oscillating field, reversing both fields, or the static field with the birth phase averaged, leaves the yield unchanged as well. We verified it numerically to machine precision for anisotropic tensors with a dipolar term (differences *<* 4 × 10^−16^; script in the SI). A response that inverts when the static field is reversed cannot be radical-pair chemistry, but it is the expected signature of a permanent moment. Ref. 86 reports two such inversions. Cell growth was +26% with +45 *µ*T and −33% with −45 *µ*T under the same 33 Hz field. Reversing the static field alone, with no alternating field, changed growth by +23% at 4 days, although for a radical pair +45 and −45 *µ*T are the same condition. These results come from a single independent experiment. If they are reproduced, they point to a permanent moment or to an artefact, not to spin chemistry.

#### T2. Non-radical enzymes as internal controls

An enzyme with no radical or paramagnetic intermediate cannot respond through spin chemistry. In ref. 89, citrate synthase, a Claisen condensation, shows the same bell-shaped dependence on the coil current (0.27–1.9 mT) as complexes II and III. Malate dehydrogenase, a hydride transfer, does not. A field-specific mechanism that acts on citrate synthase is not a radical pair.

#### T3. Flux bound

Superoxide and H_2_O_2_ formation accounts for 0.15% of the electron flux of mitochondria under native conditions [12] and 0.35% in a medium mimicking rest, the highest of the conditions measured in ref. 10. A field that acts on the ROS-forming side reactions cannot change O_2_ consumption by more than that fraction, even if it abolished ROS production. Redistributing the products between superoxide and H_2_O_2_ consumes the same O_2_, so the effect is smaller still. A 40% increase in State-3 respiration [89] would require the field to act on the main electron-transfer path. That is a different hypothesis, and it would have to be stated and modelled as such. Section 4.5 gives the exact bookkeeping and applies it to the three studies that report respiration.

#### T4. Conservation: partition versus flux

Let *N* be the number of O_2_ reduction events and *s* the fraction that gives H_2_O_2_ directly (the singlet branch). With superoxide read by a probe that captures a fraction *ϕ* of it, and H_2_O_2_ read in a separate assay in which all superoxide dismutates, *H* = *N* (1 + *s*)*/*2 and *O* = *ϕ*(1 − *s*)*N*. The relative changes are

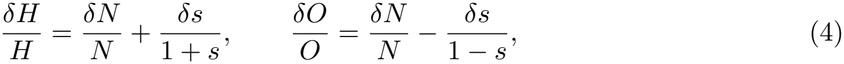

independent of *ϕ*. A spin effect changes *s* at fixed *N*, so the two products move in opposite directions, and any reported pair (*δH/H, δO/O*) can be split into a partition component *δs* and a flux component *δN/N*. For the purified ETF [14] (*s* = 0.20 from the measured concentrations, with *H* = *sN* and *O* = (1 − *s*)*N*), the split gives *δs* = −0.037 and a flux change of +5%: almost pure partition. This split assumes, as the reported fraction *s* does, that the Amplex sample did not count dismutated 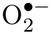 (Section 4.3). For perpendicular 1.4 MHz fields on endothelial cells [15] (superoxide −36%, H_2_O_2_ −21%), the flux component is −26 to −28% for *s* = 0.1–0.3 and dominates. For parallel fields in the same study, the change is almost pure partition (*δs* = +0.09; flux ≤ 2%).

#### T5. Ceiling

For a triplet-born pair with equal singlet and triplet reaction rates, no field, coupling or control can raise the singlet yield above 1*/*3.[16] The 7 MHz result of ref. 90 (H_2_O_2_ +50%, superoxide −40%) requires, by T4, that *s* rise from 0.1–0.3 to 0.55–0.71, above that ceiling.

The ceiling does not apply when singlet recombination is much faster than triplet decay, so this test constrains the pair, not the field.

### 4.3 How the measurement decides the verdict

The same field effect looks different depending on what is measured. A superoxide probe (DHE, MitoSOX, hydroxylamine spin probes) competes with SOD, so it removes superoxide that would otherwise become H_2_O_2_. If both species are read in the same sample, the probe lowers the H_2_O_2_ signal by itself. In cells, both readouts are steady-state levels set as much by consumption (catalase, peroxiredoxins, efflux) as by production. Studies that report levels after days of exposure therefore test the response of a whole network, not the primary partition. We propose that experiments meant to test a spin mechanism report:

1. production rates, not levels;
2. both species from the same preparation, with the probe concentration and its rate constant relative to SOD, so that *ϕ* can be computed;
3. an excess-SOD control, in which a pure partition effect changes total H_2_O_2_ only by *δs/*(1 +*s*);
4. both field polarities, a bifilar sham coil, the temperature in the sample, blind analysis, and a non-radical enzyme as internal control;
5. the 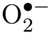-specific product of hydroethidine probes (2-hydroxyethidium) separated by HPLC, not red fluorescence;
6. in a purified enzyme, an Amplex sample run with and without SOD, whose difference measures the 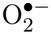 that dismutated in it.

#### Probe kinetics

Whether a probe reports production depends on how fast it captures 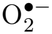 relative to the other sinks. Hydroethidine reacts with 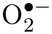 with *k* ≈ 2 × 10^6^ M^−1^s^−1^ [91]. In cells or isolated mitochondria, at micromolar probe, that is 2–20 s^−1^ against ≈ 2 × 10^4^ s^−1^ for MnSOD (Section 2.5): the probe captures about one 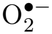 in 10^3^–10^4^ and does not perturb the network, but its signal follows the steady-state level, production divided by the sum of the sinks, so a change in any sink moves it as much as a change in production. The red fluorescence of hydroethidine and MitoSOX is moreover not specific: the 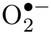-specific product has to be separated by HPLC from ethidium and from dimers formed by other oxidants, including cytochrome c in mitochondria [92, 93]. In a purified enzyme without SOD the situation is the reverse. With tens of micromolar probe the capture rate (∼10^2^ s^−1^) exceeds spontaneous dismutation at sub-nanomolar 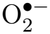 by orders of magnitude, so a probe present from the start captures essentially all free 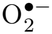, unless the reduced enzyme consumes it first. In a separate Amplex/HRP sample without SOD, however, 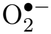 has no fast sink, dismutates and is counted as H_2_O_2_ [94]. For ETF this matters. With the 9.6 *µ*M 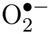 reported at 50 *µ*T, dismutation alone would add 4.8 *µ*M to the Amplex sample, twice the 2.4 *µ*M H_2_O_2_ reported [14]. Either that sample lost most of its 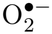 to a reaction that makes no detectable H_2_O_2_ (with the reduced protein, for example, or with HRP), or the hydroethidine signal included products other than 2-hydroxyethidium. The reported H_2_O_2_ fraction of 0.20, and the partition split of test T4, assume the first; neither alternative has been measured. The last two items of the list above would settle it.

### 4.4 Model-dependent tests

#### T6. Magnitude

For each study, Fig. 14b compares the reported change with the largest change our model allows for the same field contrast (Table 8). The model gives:

- at most 0.05% for the whole mitochondrion and 0.2% at any site, for hypomagnetic contrasts;
- 0.1% for the whole mitochondrion and 0.75% at the most sensitive site, at 0.5 mT;
- about 1% for the whole mitochondrion, at 3–5 mT;
- 0.00% for a 20 *µ*T radio-frequency field at 1.4 MHz, and ≤0.013% at any flavin site for 10 *µ*T (rms) at 7 MHz on 45 *µ*T (18 members, 8 orientations, 3 RF phases).

Effects of tens of percent after hours to days of exposure therefore require downstream amplification of 10^2^–10^3^ relative to the primary event. They also require that the primary bias exceed the spontaneous fluctuation of mitochondrial ROS production over the integration time, which none of these studies reports. The isolated ETF measurement [14] is the only case in which the reported change (−13%, not significant) is of the order of the radical-pair prediction. Even there, as shown in the companion study [16], that agreement requires a distant or mobile superoxide with slow relaxation.

#### T7. Sign

For triplet-born flavin pairs, the model predicts that millitesla fields *raise* superoxide release and lower direct H_2_O_2_ at every flavin site (site table). The decrease in DHE and MitoSOX signal with an increase in Amplex signal at 3 mT reported in ref. 95 has the opposite sign; that study also applied a 7 kV m^−1^ static electric field, which the test cannot separate. If those effects are primary, they do not originate at mitochondrial flavin sites through this mechanism.

#### Purified enzymes

Four sets of measurements on isolated flavoenzymes bear on the mechanism, and only one of them measures the quantity that the model predicts. (i) Messiha *et al*. found no field dependence between 11 and 163 mT in the pre-steady-state kinetics of seven flavoenzymes, among them cytochrome P450 reductase, neuronal NO synthase and dihydroorotate dehydrogenase [96]. Six of these were reductive half-reactions run anaerobically, which contain no flavin–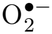 pair. The seventh, the reoxidation of pyranose 2-oxidase, was followed through the rate of formation of a C4a-hydroperoxyflavin in an oxidase that converts its O_2_ to H_2_O_2_; it does not report the partition between the two products. (ii) In purified ETF the two products were measured separately and moved in opposite directions between 20 nT and 50 *µ*T, without reaching significance [14]. (iii) For xanthine oxidase, whose flavin reduces O_2_ by both one and two electrons, a static field of 700 mT raised 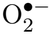 production by about 30% [97]. This is within the response of a neutral flavin–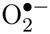 pair at that field once the *g*-anisotropy of 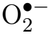 is included (Section 3.13), but H_2_O_2_ was not measured and only one field was used. (iv) We found no measurement of the product partition of purified complex II, DLD or complex I under a field. The decisive experiment is therefore still to be done: both products, in the same preparation, at 1, 10 and 30 mT, which is the range in which the experiments of ref. [96] were run. Flavoenzymes outside the organelle, in which no mitochondrion dilutes the site, are analysed in separate work.

### 4.5 Respiration is not an observable of this mechanism

Two of the eleven studies in Table 8 report a change in respiration rather than in a ROS product. Because respiration is the readout that would matter most if it were real, it is worth stating exactly what the mechanism predicts for it.

#### The partition cannot change oxygen consumption

Let the ROS branch carry a fraction *f* of the electron flux *J*, let *N* be the number of O_2_-reduction events at flavin sites, and let *s* be the fraction of them that yields H_2_O_2_ directly. Electron bookkeeping gives *N* (1 − *s*) + 2*Ns* = *f J*, hence *N* = *f J/*(1 + *s*). Every event reduces one O_2_, and every two 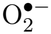 that dismutate return one O_2_. With complete dismutation the oxygen consumed by the branch is

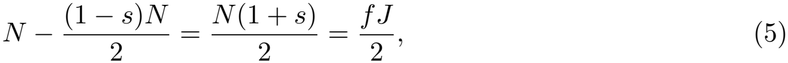

in which *s* does not appear. *Moving the partition changes no oxygen at all*, not merely little: the singlet branch spends two electrons on one O_2_, the triplet branch spends one and gives half an O_2_ back on dismutation, and the two bookkeepings coincide exactly. If a fraction *ϕ* of 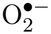 leaves the matrix without dismutating, the cancellation is incomplete and the branch consumes [*f J/*(1 + *s*)] [1 − (1 − *ϕ*)(1 − *s*)*/*2]. With *f* = 0.0035, the highest of the conditions measured in ref. 10, a complete switch from all-H_2_O_2_ to all-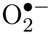 then changes total O_2_ uptake by 0.07% at *ϕ* = 0.1 and by at most 0.70% if every 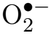 escaped. The field moves *s* by a few percent, not by its whole range, so the predicted change in respiration is about 0.003%: the sign is positive, and the magnitude is four orders of magnitude below the reported effects.

#### What the mechanism does predict is a signal

The quantity it changes is the chemical identity of the oxidant leaving a site, not the rate at which oxygen is reduced. An experiment that measures respiration is therefore testing a different hypothesis, and a null result in respiration is not evidence against this one.

#### Both reports, under one standard

Ref. 89 reports State-3 respiration +51% and a respiratory control ratio rising from 3.38 ± 0.185 to 4.83 ± 0.287 at 0.46 mT, with State 2 unchanged, in isolated heart mitochondria. Rising control ratio with unchanged State 2 is the signature of tighter coupling, not of damage to the complexes or to the membrane; a field that improves coupling is a stronger claim than one that degrades it. Three features of that study bear on its interpretation. Citrate synthase, a Claisen condensation, and complex V, which has no redox centre, show the same bell-shaped dependence on coil current, with the same peak, as complexes II and III, while complex I, which carries the best-characterised flavin radical of the chain, does not respond (T2). The complex and TCA-cycle activities were measured *after* the field was switched off, on mitochondria equilibrated in assay mix without substrate: with no turnover during exposure there is no radical pair for a field to act on, and a spin effect leaves no memory once the field is removed. And the oxygraph chamber contains a magnetic stirrer that the authors measure at about 1.6 mT, so the zero-current condition is not a zero-field condition, and the response vanishes in the range where the applied field matches the stirrer. In ref. 15, oxygen consumption rose by 54 ± 4% under a parallel 1.4 MHz, 20 *µ*T field with acidification unchanged, while the perpendicular orientation left respiration unchanged and doubled acidification; one of us is an author. There the Mito Stress protocol was run but only the total rate was reported, the cells were assayed after two days of exposure rather than during it, and the orientation that carries the respiratory effect is the one the paper’s own simulation states it cannot account for. Neither study used a bifilar sham coil, which is the control that separates the field from the current that produces it.

#### Where a field would have to act

Cytochrome c oxidase is the only step that consumes most of the oxygen, and its compound P carries a genuine tyrosyl radical; its partner, however, is an exchange-coupled haem–copper centre whose relaxation is orders of magnitude faster than the coherence a radical pair requires. The Q_*o*_ semiquinone pairs with the Rieske cluster or haem *b*_*L*_ and faces the same relaxation problem; our model holds the Q sites field-independent by construction, so a field effect on the main electron-transfer path lies outside it and carries that burden explicitly. Respiration below phosphorylating conditions depends steeply on ΔΨ through proton leak, and the only route by which this chemistry could change leak is peroxidation of inner-membrane lipids (Section 5.8); that route predicts State 2 up and the control ratio down, the opposite of what is reported. Finally, matrix Ca^2+^ activates three dehydrogenases, raises State 3 by tens of percent and lowers ROS by lowering ΔΨ, which is the pattern reported in ref. 89; no mechanism connects a field of this amplitude to Ca^2+^ transport, and the respiration medium used there contains no chelator.

#### What this work does and does not answer

This is the theoretical part of the problem, and it does not explain the reported respiratory effects. Deciding what produced them would require a simulation of each exposure in its own geometry — the field distribution in the chamber, the mixing, and, in cell work, how the cultures grew over the days of exposure — which we have not attempted. What the model does establish is where this mechanism cannot place them: not in the partition between the two oxidants, which conserves oxygen exactly. If those effects are real, their cause lies elsewhere, and finding it is a separate problem from the one addressed here.

#### What a respiratory test should report

State 2, State 3, the control ratio, the uncoupled maximum and the spare capacity, rather than a single rate; a bifilar sham coil and both field polarities; the temperature measured in the sample; and a non-radical enzyme assayed in the same preparation. Damage predicts State 2 up and the control ratio down; regulation predicts the control ratio up; this mechanism predicts neither.

### 4.6 What would discriminate the mechanisms

The predictions that separate radical-pair chemistry, magnetic particles and artefacts are simple, and the experiments that discriminate between them can all be run in isolated mitochondria:

- reverse the field and compare the two polarities in the same preparation (T1);
- include a non-radical enzyme, such as citrate synthase, as an internal control (T2);
- replace H_2_O by D_2_O in the assay buffer. The model predicts that this halves the 5 mT effect at the neutral DLD radical and leaves the anionic complex II radical unchanged (isotope section).

Further controls that apply to all of them:

- a double-wound (bifilar) sham coil, blind analysis, and temperature logged in the sample;
- a static rather than rotating stirrer, given that in ref. 89 the stir bar alone produces ∼1.6 mT at the chamber bottom, the same order as the applied field;
- SQUID or remanence measurements, which test for magnetite directly.

## 5 Discussion

### 5.1 One output among many

Mitochondria signal to the rest of the cell in many ways: release of cytochrome *c* and of oxidants, scaffolding of signalling complexes on the outer membrane, stress responses that report organelle fitness, release of metabolites, motility and dynamics, and contacts with the endoplasmic reticulum [103]. The field acts on one of these outputs. It changes the product formed when an electron reaches O_2_, not the number of electrons, and O_2_ reduction at these sites is a small fraction of respiration (∼0.15–0.35% [10, 12]). To first order it should therefore leave ATP synthesis, the NAD(H) redox state and metabolite release unchanged. This makes the field a selective handle on the oxidant channel of mitochondrial signalling: whether that channel matters can be asked with the other outputs held fixed. Of the oxidants, what leaves the organelle is mainly H_2_O_2_, with a field-insensitive 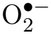 flux from the IMS; ONOO^−^ is formed and mostly consumed inside, and NO in normoxia is consumed rather than released (Section 3.3).

### 5.2 Physiological scope: three conditions, and where they are met

The results above can be read as a single requirement with three parts. A field changes what a mitochondrion makes only if all three are satisfied at once, and each is a quantity that physiology sets independently.

i. *A flavin site must carry the flux*. Q sites cannot respond at all, because the oxidant-forming step there is a semiquinone reacting with O_2_ and leaves no spin-correlated pair (Section 2.3); the complex I flavin carries flux but is already almost pure 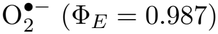, so the field moves it by +0.3% (Section 3.1). The sites with both a large H_2_O_2_ branch and a measurable flux are II_*F*_, O_*F*_ (DLD) and E_*F*_ (ETF/ETF-QO). Which of them carries the flux is decided by substrate, and the whole-organelle effect follows it from 0.0% on succinate to +2.5% on palmitoylcarnitine (Table 5).
ii. *O*_2_ *must be available to form the pair*. The pair exists only when O_2_ reaches the reduced flavin, so the O_2_ concentration sets how many pairs form per unit time. All the calculations here are normoxic; the quantitative dependence is not available, because the *K*_*m*_ for O_2_ has not been measured at any of the four sites (Section 5.10).
iii. *A one-electron reader must be present downstream*. Without one the shift is undone at the output: the extra 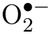 is dismutated back to H_2_O_2_ and the H_2_O_2_ that leaves moves by −1 to −2% (Sections 3.4, 3.3). The readers are NO, which converts the change into ONOO^−^ and nitration, and the [4Fe–4S] clusters, aconitase in particular. NO is the one whose concentration physiology varies over four orders of magnitude, and it decides both how much of the change is expressed and in which product (Table 4).

A fourth quantity multiplies the result without being necessary: the MnSOD buffer, whose partial loss amplifies the same perturbation by up to ∼2–6× (Section 5.3).

Table 9 scores the physiological states against these conditions. Because the conditions are conjunctive, the table contains as many zeros as positives, and the zeros are specific: intense exercise, succinate-driven respiration and every Q-site-dominated state are predicted to show no effect in any readout.

**Table 9:**
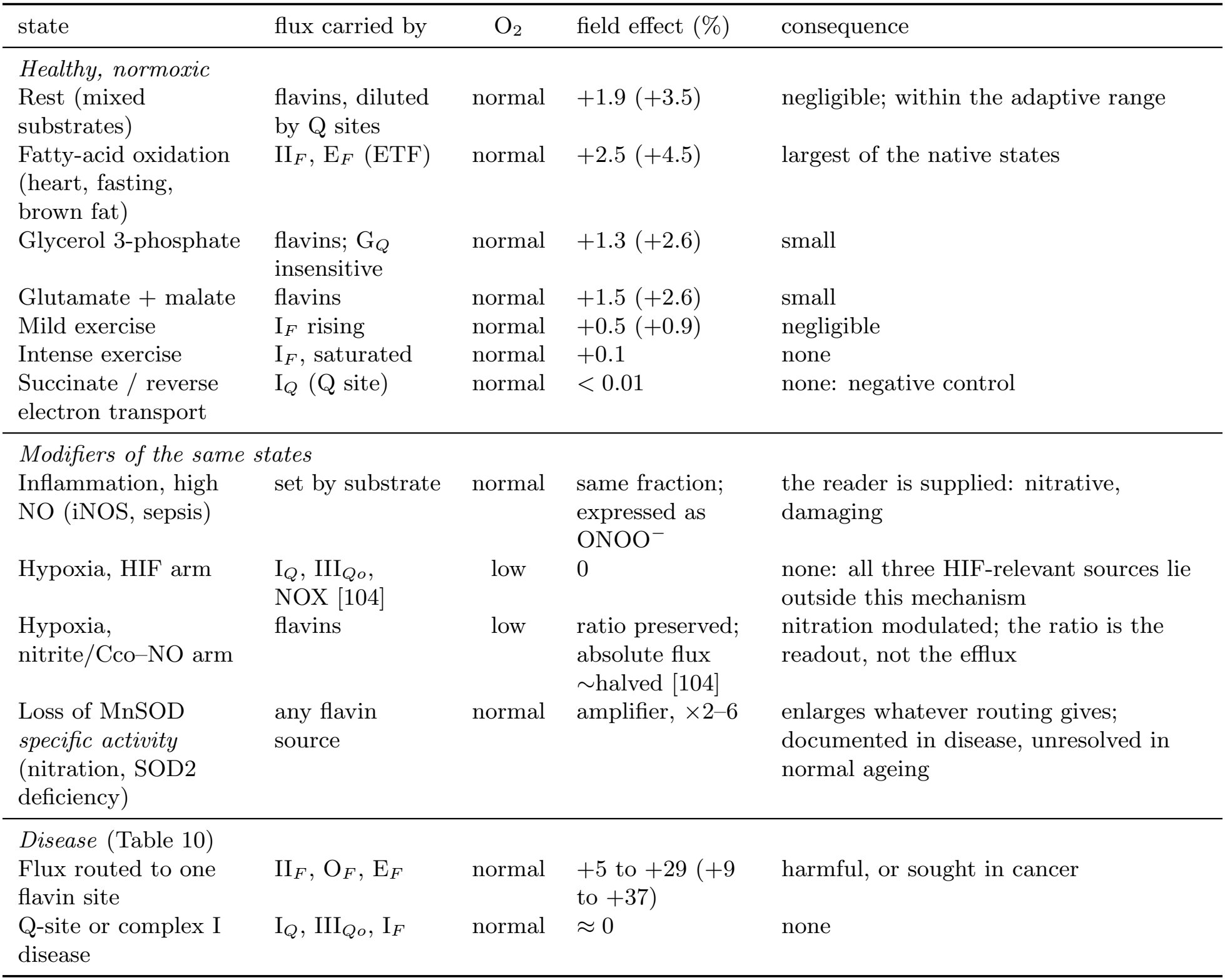
Physiological scope. Each state is scored against the three conditions of Section 5.2: a flavin site with a substantial H_2_O_2_ branch carrying the flux, O_2_ to form the pair, and a one-electron reader (NO, [4Fe–4S]) downstream. Field effect is the change of matrix 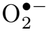 (equal to the fractional change of ONOO^−^ formation) at 10 mT relative to 50 *µ*T, with the one-/two-electron ratio in parentheses, from Tables 5 and 3; default relaxation. States marked — are not computed: they are the ones whose required parameters have not been measured. Pathologies are classified separately in Table 10.

#### Hypoxia: the amount falls, the composition does not

Hypoxia is the state in which the NO axis matters most, and the one in which it is essential to separate how much oxidant is made from which oxidant is made. Both have now been measured. In HEK293 cells moved from air to 1% O_2_, H_2_O_2_ release *falls* to about half, at every time from 1 min to 3 h, and the rates attributable to site I_*Q*_, to site III_*Qo*_ and to the cytosolic NADPH oxidases each fall by the same factor, so that the percentage contribution of each source is unchanged between normoxia and hypoxia [104]. This is a decrease in amount at constant composition, and it is what the O_2_ dependence of the sites predicts [105].

Because the field effect computed in this work is a *relative* change set by the site weights and not by the absolute rates, a uniform fall that leaves the weights unchanged leaves the predicted percentage unchanged: what hypoxia removes is the absolute flux, roughly twofold, not the partition. The caveat is that the three sources resolved in ref. [104] are two Q sites and a cytosolic oxidase, none of them a flavin site of this model, and that the apparent *K*_*m*_ values differ across sites — 5.0 *µ*M for the *β*-oxidation ETF-quinone oxidoreductase against 2.0 *µ*M for Q_*o*_ and 0.2 *µ*M for the complex I flavin [105] — so the flavin weights need not be preserved as exactly as the measured ones are, and the site with the highest *K*_*m*_ is the field-sensitive *β*-oxidation route.

The HIF prediction no longer rests on a hypoxic rise in 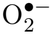. There is no such rise to modulate: mitochondrial ROS production decreases in acute hypoxia, and what the HIF1*α* response requires is the cytosolic H_2_O_2_ derived from site I_*Q*_, site III_*Qo*_ and NOX, suppression of any of which lowers HIF1*α* [104]. All three are outside this mechanism — two are semiquinone Q sites and the third is not a mitochondrial flavin at all — so the prediction that a millitesla field should *not* alter HIF stabilisation or the hypoxic transcriptional response follows from the sources that were actually measured, rather than from an attribution that has since been revised.

The second arm stands, and the two measured facts can now be combined. Below ∼20 *µ*M O_2_ cytochrome *c* oxidase reduces nitrite to NO under metabolic and isoform control, with increased protein tyrosine nitration [78, 79, 106], and nitration is the one-electron product that condition (iii) requires and that dismutation cannot cancel. Peroxynitrite formation is *f*_NO_ *S*, the product of the captured fraction and the 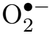 supply, and hypoxia moves the two in opposite directions: *S* falls by about a factor of two [104] while *f*_NO_ rises with [NO]. Because *f*_NO_ is close to linear in [NO] over the physiological range, the two cancel at a definite and rather low threshold. Taking *S* to halve, ONOO^−^ formation *rises* in hypoxia whenever NO rises by more than about twofold: the break-even factor is 2.0 starting from 10 nM NO, 2.1 from 30 nM, 2.2 from 100 nM and 2.8 from 300 nM, where *f*_NO_ begins to saturate. A tenfold rise in NO from 30 nM raises ONOO^−^ formation fourfold despite the halved supply. The same factor multiplies the field’s absolute contribution, because the field’s *relative* effect on matrix 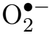 is preserved when the site weights are: the extra ONOO^−^ the field produces in hypoxia is larger than in normoxia by exactly the ratio above. Since the nitrite-reducing route is essentially off in normoxia and switches on below ∼20 *µ*M O_2_, a greater than twofold rise is the expected case rather than a demanding one, but we state it as the condition to be tested rather than as a number, because the hypoxic [NO] in the matrix has not been measured. The prediction is therefore about two different observables and not a contradiction: the one-/two-electron *ratio* is preserved or raised, the absolute nitrative flux and the field’s contribution to it both scale as *f*_NO_*S*, and the H_2_O_2_ efflux that an Amplex assay reports falls for reasons that have nothing to do with the field. The same arithmetic applies to any other one-electron product formed by NO in competition with dismutation, since only *f*_NO_ and *S* enter it. One consequence does not depend on any of this: each ONOO^−^ formed consumes one NO, so where the field raises nitration it equally removes NO from the pool — +4.1 pmol min^−1^ mg^−1^ at 1 *µ*M NO (Table 4) — which in a tissue where NO is the messenger is an effect on signalling rather than on damage.

#### The field changes the kind of oxidant signal, not its amount

The product calculations say something more specific than “more oxidative stress”. The H_2_O_2_ that leaves the organelle barely moves, so the signalling that reads H_2_O_2_ through fast thiols should be left essentially intact: the fast thiols that follow the H_2_O_2_ pool one to one, peroxiredoxin 2 and PTP1B, see a 1–2% change, and the high-threshold or locally driven sensors — TRPM2, PKGI*α*, Lyn — see nothing at all (Section 3.16). What moves are the one-electron products: ONOO^−^ and tyrosine nitration, and inactivation of [4Fe–4S] clusters. Those feed different chemistry. Nitrotyrosine binds the SH2 domain of Lyn as a phosphotyrosine mimic and activates the kinase [107], a route independent of the thiol oxidation by which Lyn is also a H_2_O_2_ sensor [66]; aconitase inactivation diverts citrate rather than oxidising a thiol [55, 108]. The prediction is therefore a shift in the *identity* of the oxidant signal, from the two-electron, thiol-based channel towards the one-electron, nitration- and Fe–S-based channel, at constant electron flux and nearly constant H_2_O_2_. The prediction is testable in a field-sensitive condition: nitration-dependent and Fe–S-dependent endpoints should move while thiol-dependent ones do not.

#### What the zeros are worth

Three of the predictions above are negative at the whole-organelle level. The field does not change the number of electrons reaching O_2_, so ATP synthesis and the NAD(H) state should be unaffected; it does not act on Q sites, so HIF-driven hypoxic adaptation and the Q-site pathologies are outside its reach; and at geomagnetic and hypomagnetic contrasts it does nothing measurable (≤0.05%, Section 3.12). Bounding where an endogenous magnetic effect cannot act puts numbers on where it is without consequence, and it is the part of this work least dependent on unmeasured parameters. Of the routes in which a field effect could be wanted, the clearest is the one in which the hazard is the aim (cancer, Section 5.5); a mild, adaptive rise in oxidants (mitohormesis [109]) is consistent with the size of the effect in health but remains a hypothesis, and the anti-proliferative weak-field route reported for these cell systems [98] exceeds what the primary mechanism allows and needs amplification (test T6). Where the effect would be largest is the diseased mitochondrion, which the next section treats.

### 5.3 The effect is largest where the mitochondrion is diseased

The small whole-organelle number is a property of the healthy, buffered mitochondrion, and the three things that make it small are the healthy state itself: field-insensitive Q sites dilute the response, dismutation returns two extra 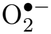 as one H_2_O_2_, and MnSOD is in large excess. Disease removes the same three buffers, and it does so in the direction that enlarges the field effect, through two multiplying levers (Fig. 15).

**Figure 15:**
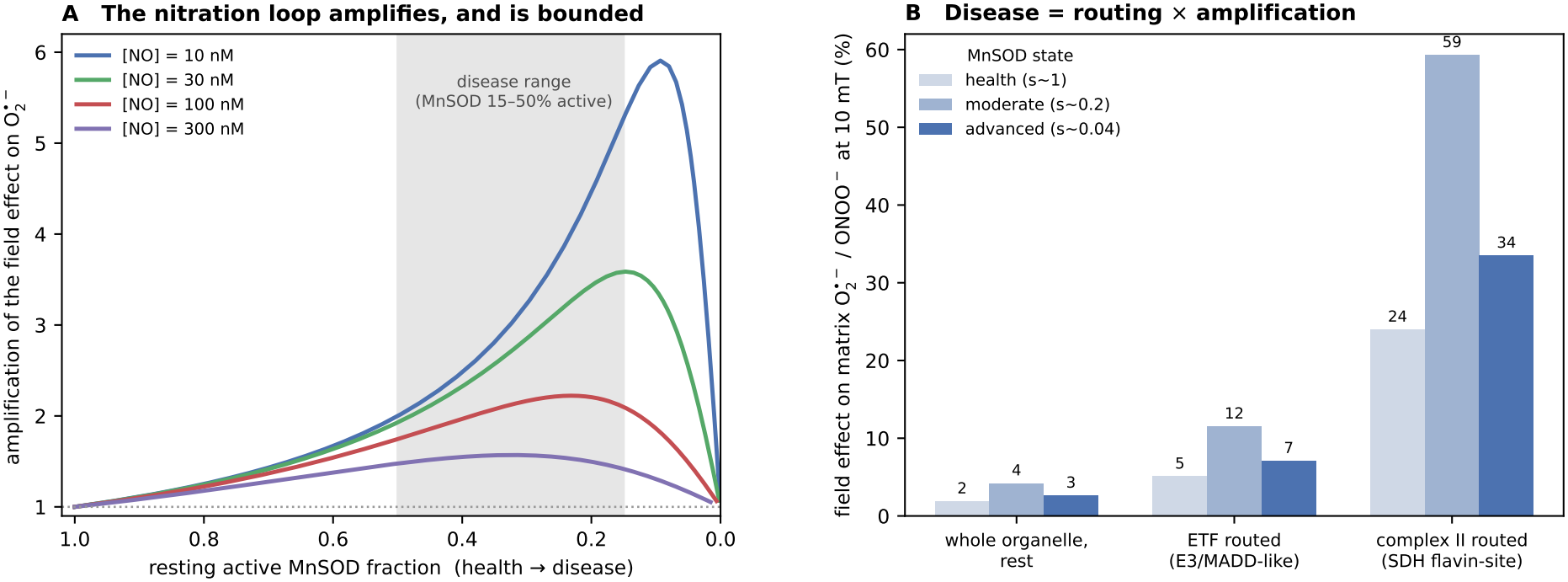
The field effect is amplified where the mitochondrion is diseased. (A) Amplification of the field effect on matrix 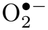 by the MnSOD nitration loop, against the resting active MnSOD fraction (health at left), for several [NO]. The gain is bounded and peaks at intermediate nitration; NO caps it by providing an alternative sink. (B) Field effect on matrix 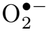/ONOO^−^ at 10 mT as the product of routing (which flavin site carries the flux) and amplification (MnSOD state). Loop constants are swept (SI); the direction and the bounded shape are robust, the exact peak is not.

#### Routing

Mutations that make a flavin site the dominant source move the baseline from the resting +1.9% to the single-site values of Section 3.9: deficiency of dihydrolipoamide dehydrogenase (E3), whose disease-causing mutants raise ROS production and its pH sensitivity at the DLD flavin [110], and multiple acyl-CoA dehydrogenase deficiency (MADD), which routes electrons through ETF/ETF-QO, place production on exactly the sites this mechanism makes field-sensitive.

This is the same calculation as the isolation protocols, read as a pathological state rather than an experimental one.

#### Amplification

The product that the field raises, ONOO^−^, nitrates MnSOD-Tyr34 and inactivates it [69, 111], which raises 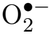, which raises ONOO^−^: a positive-feedback loop that Macmillan-Crow and Cruthirds named the lethal cycle and documented as a loss of MnSOD activity in cancer, asthma, transplant rejection and ischaemia–reperfusion [112]. Normal ageing is a weaker case than it is often taken to be and we do not count it here: SOD2 is frequently *raised* rather than lowered in aged tissue, which has been read as a compensatory response to an age-related oxidative challenge of unknown origin [113], and total antioxidant enzyme activity rises with age in rat skeletal muscle [114]. What the amplifier requires is a fall in *specific* activity, which nitration produces without lowering enzyme content; whether that occurs in normal ageing has not been measured and is the experiment to do (activity per unit MnSOD protein and Tyr34 nitration in the same aged sample). A steady-state model of the loop (matrix 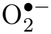 = *P/*(*k*_SOD_[MnSOD]*s* + *k*_NO_[NO]) with the active fraction *s* set self-consistently by nitration against repair; SI) shows that the same field perturbation is amplified as *s* falls, by up to ∼2× at 100 nM NO and ∼6× at 10 nM, with the gain *bounded* and peaking at intermediate nitration because NO provides an alternative 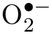 sink: there is a worst-case diseased state, not a runaway. The absolute nitrative flux the field adds keeps rising as the disease worsens, because the resting ONOO^−^ pool rises about tenfold. Combined, routing and amplification take the field effect on matrix 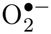 and ONOO^−^ from +1.9% in the resting healthy organelle to tens of percent in a mitochondrion that routes flux to a flavin site and has partly nitrated MnSOD (Fig. 15B).

In health the field is a weak perturbation whose size is bounded by the numbers given here, which is not the same as being shown to be harmless, and a bound of that size is what an endogenous step would need in order not to be a liability. Where it becomes a lever is the diseased mitochondrion, and it acts there on the one-electron products — ONOO^−^, tyrosine nitration, [4Fe–4S] damage — that carry the pathology. The boundary is specific: the levers apply to flavin-site disease, not to the Q-site pathologies. The superoxide of the *mev-1* /SDHC and SDHB paraganglioma mutants arises at the ubisemiquinone of the Q site and is field-insensitive here [115], and SDH tumours drive HIF through succinate without a measured rise in ROS [116]. Ischaemia–reperfusion, where succinate accumulation drives reverse electron transport [117], is a candidate only to the extent that the reverse-transport superoxide originates at the complex I flavin rather than at its Q site, which is not settled. Because the predicted direction between 5 and 100 mT is harmful — static fields in that window raise the one-electron branch, and zero and geomagnetic fields are both near baseline — the practical reading is a caution rather than a therapy: in the flavin-routed, buffer-depleted mitochondrion a field of tens of millitesla (the range near strong permanent magnets, far above ambient or geomagnetic exposure) is predicted to push oxidant output further in the damaging direction. An opposite, protective bias is predicted in two regimes: radio-frequency fields of 25– 50 MHz or nanosecond pulse trains with amplitudes of 0.3 mT or more (Section 3.15), and, if bound 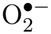 relaxes within tens of nanoseconds, static fields above about 1 T (Section 3.13). Both are single-site calculations that have not been tested.

The prediction is specific enough to classify mitochondrial disease (Table 10): it should hold for the flavin-site disorders that route production to a field-sensitive site (E3/DLD deficiency, MADD, and the *SDHA* flavoprotein mutations of complex II), with the mutated subunit determining the prediction — *SDHA* is field-relevant whereas *SDHB/C/D* are not, because their superoxide arises at the Q-site semiquinone [115, 118]. It should fail wherever the flux still runs through the complex I flavin, which is already saturated, and for the Q-site and HIF-driven tumours. This gives an internal negative control: patient fibroblasts carrying *SDHA, DLD* or *ETFDH* mutations should show the field effect and those carrying *SDHB/C/D* mutations should not.

**Table 10:** Where the field should amplify the problem, by pathology. The field acts only on the one-electron branch of a flavin site with a substantial H_2_O_2_ fraction; the effect is enlarged by routing and by loss of MnSOD (Section 5.3). Two axes decide relevance: the ROS source (flavin vs Q-site/semiquinone) and the state of the MnSOD buffer. “Field-relevant” means the mechanism predicts a millitesla field moves the one-electron oxidant output; the predicted direction is *harmful* (more 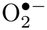, ONOO^−^, nitration).

| condition | lesion | source / buffer | field-relevant |
|---|---|---|---|
| E3 (DLD) deficiency | *DLD* | flavin O<sub>*F*</sub> [110] | yes |
| Multiple acyl-CoA dehydrogenation deficiency (MADD) | *ETFA/ETFB/ETFDH* | flavin E<sub>*F*</sub> (ETF/ETF-QO) [126] | yes |
| Complex II, flavoprotein subunit (Leigh, cardiomyopathy) | *SDHA*, *SDHAF1* | flavin II<sub>*F*</sub> [118] | yes |
| Cancer, asthma, transplant rejection, ischaemia–reperfusion | MnSOD nitrated / lost | buffer down, any flavin source [112] | amplifier |
| SOD2 deficiency; Ala16Val | *SOD2* | buffer down from birth | amplifier |
| Normal ageing | — | *not* established: SOD2 is often *raised* with age, apparently compensatory [113] | unresolved |
| Paraganglioma / phaeochromocytoma | *SDHB/C/D*, *SDHAF2* | Q-site semiquinone; HIF-driven [115, 116] | no |
| Complex III disorders | *MT-CYB* | III<sub>*Qo*</sub> semiquinone | no |
| Complex I disorders, flux still through complex I | ND subunits | flavin I<sub>*F*</sub>, but saturated (Φ<sub>*E*</sub> = 0.99) | no |
| **LHON** (*ND4* m.11778G>A and other ND) | ND subunits; complex I assembly and activity perturbed [119] | ROS *rises* [119–121] although complex I is the lesion, so the extra O<sub>2</sub><sup>•−</sup> is not made at I<sub>*F*</sub>; source unresolved. MnSOD activity is *reduced* in LHON cybrids including m.11778G>A [122], so the amplifier is engaged | candidate |
| Ischaemia–reperfusion (source) | succinate → reverse electron transport [117] | flavin I<sub>*F*</sub> *or* Q-site I<sub>*Q*</sub>: disputed | uncertain |

In cancer the amplifier is engaged (MnSOD nitrated), so the field effect is large, but raising one-electron oxidants may be pro-death rather than pro-damage: the direction is the same, the consequence may reverse (see text).

##### Where the lesion is the field-insensitive site: LHON

One class does not follow from the genotype alone, and it inverts the usual argument. In Leber hereditary optic neuropathy the lesion is in complex I, which would place it among the insensitive disorders. But the reasoning that puts it there — production sits at the saturated I_*F*_ flavin — assumes the flux still passes through complex I, and in LHON complex I is what is broken: assembly and activity are perturbed by the ND mutations [119]. Reactive oxygen species nonetheless *rise* in LHON cybrids, mutation-specifically [119–121], so the extra 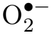 is made somewhere other than at the lesion. Where is not resolved: if any of it arises at complex II or at ETF the mechanism applies, and if it arises at III_*Qo*_ it does not. Two further facts make the question worth settling. First, the amplifier is engaged: SOD activities are reduced in all LHON cybrids, including the m.11778G*>*A line, and fall further under metabolic stress [122]. Second, in retinal ganglion cell mitochondria the complex I route is intrinsically weak, with superoxide production on complex I substrates more than fivefold lower than in brain and not raised by rotenone, while succinate-dependent production is comparable to brain [123]: in the very cell type that degenerates, the field-insensitive route is the one already quiet. We therefore classify LHON as a candidate rather than as insensitive (Table 10), decided by the same experiment as ischaemia–reperfusion — resolve the source with S1QEL and S3QEL, or contrast complex I-linked with succinate-linked substrates, in LHON cybrids. This matters beyond the classification, because LHON is the disease in which targeted mitochondrial transplantation has just been shown to rescue patient-derived neurons [124].

##### Direction versus consequence

The physical direction of the effect is uniform: within the millitesla range every field-sensitive flavin site shifts the same way, towards the one-electron products (test T7), and we find no source-level sign reversal in the operating range — only the bounded exceptions of the anionic radical below ∼1 mT and the ETF *α*280 contact site (Note on the companion manuscript). What is not uniform is whether that shift is harmful. Where one-electron chemistry drives the pathology — Fe–S cluster damage, tyrosine nitration and peroxynitrite, which is the case in most mitochondrial disease — raising it is damaging, and Table 10 reads as a hazard. Two contexts keep the direction but invert the consequence. At low doses a small rise in reactive oxygen species is adaptive rather than damaging (mitohormesis [109]), consistent with the field being a weak, mostly benign perturbation in health. In cancer, raising the oxidant load beyond a threshold can selectively kill transformed cells, the basis of pro-oxidant anticancer strategies [125], so there the same physical push might be sought rather than avoided. The mechanism therefore predicts one consistent *direction* across pathologies, and a consequence that is harmful wherever one-electron oxidants drive the disease, adaptive at low doses, and potentially the reverse in cancer.

#### 5.4 A rheostat, not a switch

The mitochondrion contains a step that a low-intensity field can move, and the step is well defined: the singlet/triplet partition of flavin–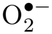 pairs at four sites. Its operating range is tens of millitesla, not microtesla: below about 0.2 mT nothing changes, the response peaks at 20–30 mT and it declines at higher fields (Section 3.13). Within that range the effect is graded and bidirectional, and its size is set by biology that can be controlled: the metabolic state determines which sites carry the flux (from ≈0 on succinate to several percent on fatty acids), the relaxation of bound 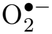 sets the ceiling, and the chemistry of the products decides what leaves. The field does not change how many electrons reach O_2_; it changes whether they arrive as one- or two-electron products. Each H_2_O_2_ that is not made directly appears as 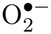, and two 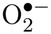 give one H_2_O_2_ after dismutation. The field is therefore neither an antioxidant nor a generic pro-oxidant. Inside the matrix it converts a diffusible two-electron signal into a one-electron oxidant that stays within the matrix and attacks Fe–S clusters such as aconitase [55, 108] and, with NO, forms ONOO^−^ [127–129]. That oxidant is short-ranged compared with H_2_O_2_ but not local to the site that made it: it reaches its targets from the organelle pool (Section 3.6); outside it moves the nanomolar H_2_O_2_ pool by a few percent, which high-affinity thiol sensors follow one to one (Section 3.16).

### 5.5 What a magnetic handle on mitochondrial oxidants could be used for

The comparison with light-gated tools is useful mainly for what it shows is missing. A channelrhodopsin converts one photon into a large conductance change [1, 2]; the endogenous mitochondrial step converts a millitesla field into a percent-level shift of a nanomolar signal. It cannot open a high-threshold channel such as TRPM2 directly. What it offers instead is a physical, reagent-free and reversible way to bias the 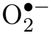/H_2_O_2_ ratio of the organelle, with no chemical perturbation of the system under study. As a research tool this is already useful: it is the only manipulation we know of that changes the one-electron versus two-electron character of mitochondrial oxidant output without changing the electron flux, and it can be applied and removed within seconds. Three routes could make it larger. (i) Choosing the metabolic state and the readout: on fatty-acid oxidation, matrix 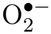 and ONOO^−^ move by 2–7%, and nitration or aconitase inactivation integrate that change over time. (ii) Engineering: an engineered flavoprotein already reports millitesla fields in living cells [4]; a flavoprotein whose partition is optimised for field sensitivity (the 1/3 ceiling and the optimal couplings of ref. [16]), coupled to a thiol relay, would turn sensing into actuation. (iii) Amplifiers that the cell already has: thresholds, temporal integration and feedback in redox networks. Each of these is a hypothesis to be tested, not a property of the endogenous step.

#### The one target where the hazard is the aim: cancer

The direction that makes the field a liability in most disease is the direction that pro-oxidant anticancer therapy deliberately seeks. Cancer cells carry a higher basal reactive-oxygen load and an altered redox balance, which place them closer to the lethal threshold than normal cells and let a further oxidant insult eliminate them preferentially [130]. Two distinct magnetic routes could lower tumour growth, and they are almost opposite, which is why the “direction” has been hard to pin down. The first is the one reported for these cell systems: suppressing the geomagnetic field (0.2–2 *µ*T against 45–60 *µ*T) lowered H_2_O_2_ production in fibrosarcoma and pancreatic cancer cells, catalase- and SOD-sensitive, and was linked to reduced proliferation [98]. That is a weak-field, *lower*-H_2_O_2_ effect, and at that field contrast it is larger than the primary radical-pair mechanism allows (Table 8, test T6), so if real it requires downstream amplification and its mechanism is not settled. The second is the one this work predicts: a millitesla field *raises* the one-electron branch, so in a tumour cell that routes flux to a flavin site and has a depleted MnSOD buffer (Section 5.3) it pushes oxidant output in the pro-oxidant, cell-killing direction. The two routes differ in field range (hypomagnetic versus millitesla) and in the sign of the H_2_O_2_ change, and only the second follows from the mechanism quantified here. What a field offers in either case is specific: it adds no reagent, it is reversible, and — unlike light — millitesla fields cross tissue without attenuation, reaching a deep tumour. The limit is the magnitude: the primary shift is percent- to tens-of-percent-level, modest beside the fold changes of pro-oxidant drugs, so the plausible role is a reagent-free sensitiser added to a pro-oxidant insult or to a flux already routed to a flavin site, not a standalone treatment. One experiment separates the routes and tests the prediction: drive a cell into the redox-vulnerable state (oncogenic transformation, a MnSOD inhibitor, or flux routed to complex II/ETF), apply weak fields and static fields of 20–30 mT, where the model places the maximum, and measure 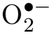 and H_2_O_2_ and death against a matched normal cell; the flavin-routed condition should respond at millitesla and the Q-site-routed condition (*SDHB/C/D*) should not.

### 5.6 Reconciliation with published work

Two results of this work explain why the literature looks the way it does. First, the field acts on the route of electrons, not on their number, and the mitochondrion undoes most of that change at its output: the semiquinone sites dilute it and dismutation converts it back. An assay of released H_2_O_2_ therefore sees −1 to −2% at 10 mT in every native condition we examined, and nothing at geomagnetic or hypomagnetic contrasts. A third reason compounds the first two on the measurement side: what leaves the organelle is a small residual of what it makes, because the substrate-dependent capacity of skeletal-muscle mitochondria to consume H_2_O_2_ exceeds the observed efflux rate by more than an order of magnitude and is itself pH-sensitive [131]. Efflux is therefore not a calibrated readout of production, and a change in production of a few percent reaches an efflux assay scaled by a recovery that is neither unity nor guaranteed constant between conditions. Second, the cancellation cannot be escaped by looking near a site, because the flavoenzymes are abundant and each is a slow emitter (Section 3.6). The effect can be made visible only by chemistry (reading one-electron against two-electron products) and by routing (isolating a flavin site). Reports of tens of percent in released H_2_O_2_ or in steady-state probe signals are therefore not what the primary mechanism produces, which is the point of the tests of Section 4. The experimental studies are evaluated in Section 4 (Table 8). Here we place the model against published calculations and mechanistic proposals (Table 11). The model reproduces the two calculations by other groups and the measured ETF partition without fitting. Singlet-born flavin–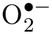 models [132] are incompatible with the triplet origin of the pair and with 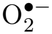 relaxation, a point made earlier by Ramsay and Kattnig, who proposed radical triads instead [18]. Our triad calculations with the radicals and distances that the mitochondrial flavoenzymes actually provide show why triads do not rescue weak fields there: the partner that is close enough to react is also close enough to impose a millitesla dipolar coupling (Section 3.14). The model does not explain long-term hypomagnetic effects on neurogenesis [133, 134]; if those effects are real, they need another transducer or an amplification that remains to be identified.

**Table 11:** Published calculations and mechanistic proposals, and the model (all records verified). Experimental studies: Table 8.

| study | reported | model | verdict |
|---|---|---|---|
| Austvold 2024 [14] | ETF pair calculation; measured H<sub>2</sub>O<sub>2</sub> fraction 0.20 | reproduced (−7.0%); partition 0.17–0.23 | consistent |
| Denton 2024 [67] | Zeno effect, bound FAD–O<sub>2</sub><sup>•−</sup> | reproduced (0.249 vs 0.246) | consistent |
| Rishabh 2022 [132] | singlet-born flavin–O<sub>2</sub><sup>•−</sup> pair | pair is triplet-born; O<sub>2</sub><sup>•−</sup> relaxes | disagree |
| Kattnig & Hore 2017; Ramsay & Kattnig 2022 [17, 18] | radical triads amplify weak-field effects | with real partners and distances: ≤0.3–0.6% | not in mitochondria |
| Zhang 2021; Tian 2022 [133, 134] | long-term hypomagnetic field: neurogenesis, ROS | ≤0.05% | not explained |
| Zandieh 2025 [41] | SQ–FeS pair at Q<sub>*o*</sub>, ELF | different pair, ∼100 mT regime | outside range |
| Siebels 2013 vs Grivennikova 2017 [27, 28] | complex II donor disputed | field response discriminates | prediction |

### 5.7 Where this sits in the radical-pair debate

The strongest objection to flavin–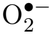 pairs is the sub-nanosecond relaxation of free 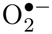 [39]. We do not assume it away: relaxation is a swept parameter, it is the second most important input, and the default regime already includes 10–30 ns. Bound 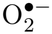 at a defined site (complex II dicarboxylate pocket, ETF O_2_ sites [36]) is the condition for any effect, and its relaxation time is the key measurable parameter. Several reported magnetic effects in biology have not survived replication, including the magnetic isotope effect in ATP-producing enzymes [135] and magnetoreception in *Drosophila* [136], although FAD-dependent non-canonical pairs have been proposed to act in fly neurons [137]. Our predictions are deliberately of the size that weak-field bounds allow [82, 138]: percent-level changes at the whole-organelle scale at mT fields, and nothing in the hypomagnetic or weak-RF regimes. The tests of Section 4 are meant to be used in both directions: to reject effects that cannot be spin chemistry, and to give the ones that pass a fair chance.

### 5.8 The organelle as producer and target: a radical balance

The mitochondrion is not only the source of the oxidants whose partition the field moves; it is also their first target, and some of the reactions by which it consumes radicals are spin-selective as well. Two balances make this explicit.

#### Matrix superoxide

At steady state its production by the flavin and semiquinone sites, 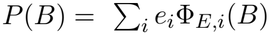, equals its removal,

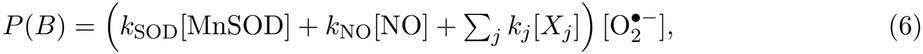

where *X*_*j*_ are the other matrix sinks: the [4Fe–4S] clusters of aconitase and related dehydratases [55, 108] and, after protonation, the initiation of lipid peroxidation in the inner membrane. Not all 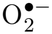 is dismutated: each sink carries its own fraction of the flux, and a change of production is shared among the sinks in those proportions only while none of them saturates and none responds to the field. MnSOD and the iron–sulfur clusters are metal centres and should not respond at these fields; radical–radical steps can. Section 3.7 treated the sink to NO with a field-independent rate; here we add the radical–radical step that ends lipid peroxidation in the membrane that holds the sources.

#### Lipid peroxyl radicals

In the inner membrane the chain-carrying peroxyl radicals (*L*) are formed at the initiation rate *R*_*i*_ and lost by interception by chain-breaking antioxidants (ubiquinol, vitamin E) and by spin-selective peroxyl–peroxyl termination, *R*_*i*_ = *k*_inh_[TOH]*L* + 2*k*_*t*_*L*^2^, and the oxidation flux is proportional to *L* [23]. With *f* the fraction of peroxyl loss by termination, the elasticities of the flux are 1*/*(1 + *f*) to *R*_*i*_ and −*f/*(1 + *f*) to *k*_*t*_. The field enters twice: through *R*_*i*_, if initiation follows the one-electron products of the source, and through *k*_*t*_, whose spin-selective part responds to the field as computed in ref. [23]. We used that calculation unchanged (Methods), with the matrix 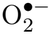 of Fig. 11, and solved the balance exactly (Fig. 16).

**Figure 16:**
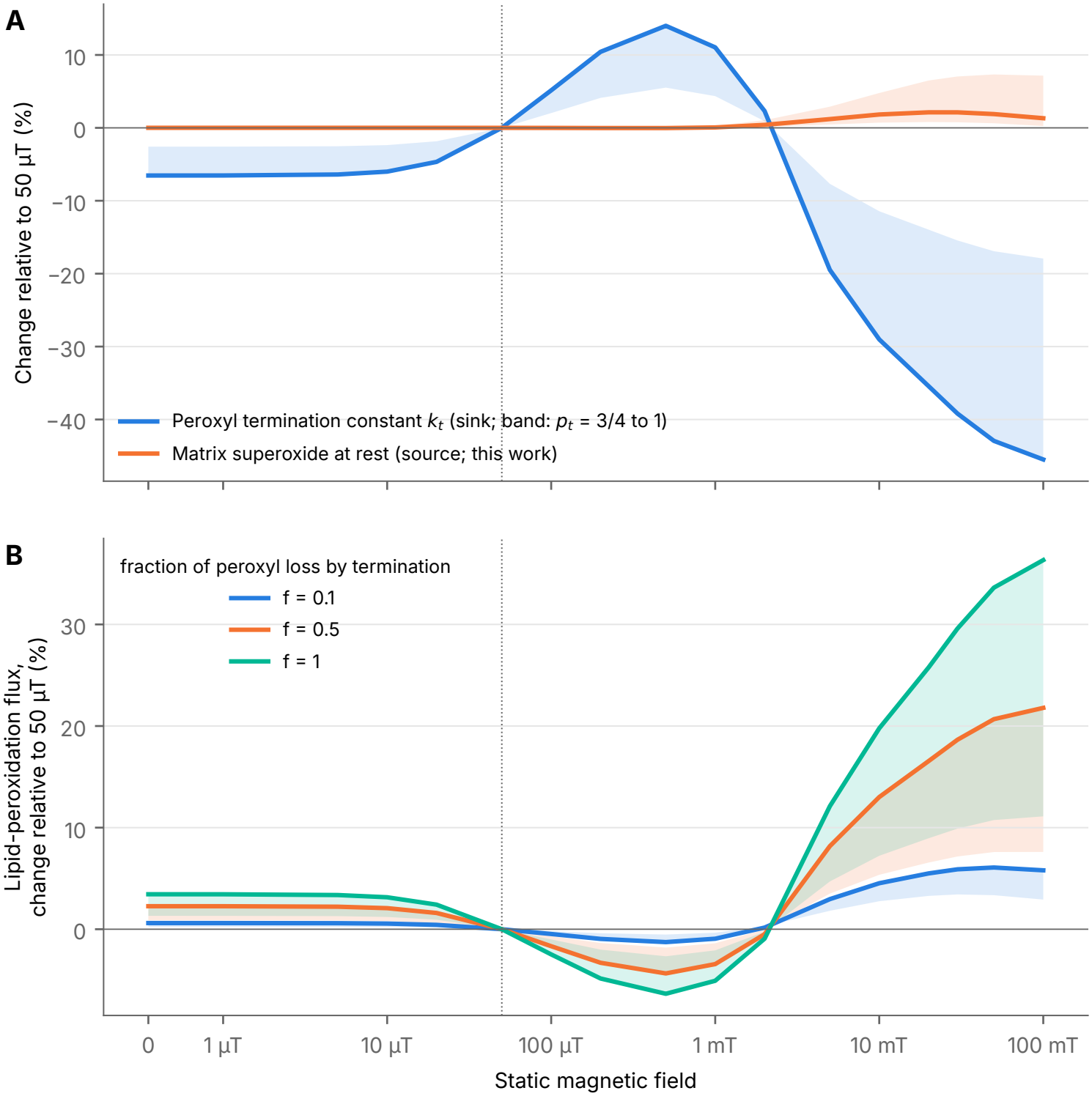
Source and sink. (A) Change of the peroxyl–peroxyl termination constant *k*_*t*_ (line: triplet-conditioned encounters, *p*_*t*_ = 1; band down to uncorrelated encounters, *p*_*t*_ = 3*/*4), computed with the peroxyl model of ref. [23], and of matrix 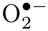 at rest (median and 10th–90th percentiles). (B) Change of the lipid-peroxidation flux of the inner membrane at rest for three values of *f*, the fraction of peroxyl loss by termination (line: *p*_*t*_ = 1; band down to *p*_*t*_ = 3*/*4). All relative to 50 *µ*T.

The two windows do not coincide. Termination rises between 0.1 and 1 mT (*k*_*t*_ +5.5 to +14% at 0.5 mT, the range set by the spin composition of the encounters) and falls above about 2 mT (−14 to −35% at 20 mT), whereas the source peaks at 20–30 mT. The membrane therefore sees a protective trough near 0.5 mT, where termination increases and the source has not yet moved, and a rise in the window of the source, where both act in the same direction: more chains are started and fewer are stopped. At rest the lipid-peroxidation flux changes at 30 mT by +3 to +6% for *f* = 0.1, +7 to +19% for *f* = 0.5 and +10 to +30% for *f* = 1; at 0.5 mT by −0.5 to −6%; and removing the geomagnetic field raises it by 0.2 to 3.4%. For *f* ≥ 0.5 most of the change comes from termination, not from the source; for *f* = 0.1 the two contribute comparably. In the window of the source the field thus closes a loop on the organelle that makes the oxidant: more 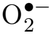 and ONOO^−^ start chains in its own membrane and fewer of them are stopped. If that peroxidation reaches cardiolipin it would act back on the respiratory complexes; this feedback is not modelled. The size of the effect is set by *f*, which has not been measured in the inner membrane: ubiquinol and vitamin E keep it small in a healthy membrane, and it rises where antioxidants are depleted or initiation is high, which is the regime criterion of ref. [23]. In that work the field acts on the same branch with which *α*-tocopherol competes; here the competition takes place in the membrane of the source.

#### A balance that moves

Both balances are steady states over seconds, the time 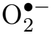, H_2_O_2_ and the peroxyl radicals take to relax. The quantities that set them do not stay fixed over the minutes to hours of an exposure, because each sink has a capacity that is itself used up and regenerated. The H_2_O_2_ that is not released is removed by peroxiredoxin 3 [44] and by the glutathione and thioredoxin systems, whose reducing power comes from NADPH; vitamin E and ubiquinol are oxidised as they intercept peroxyls and must be regenerated; the clusters of aconitase-type enzymes are inactivated by 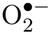 and reassembled [55, 108]; MnSOD loses activity when its Tyr34 is nitrated (Section 5.3); and peroxidation of the inner membrane can change the production sites themselves. A field that shifts the source and the termination for hours shifts these slow variables as well, and the response after hours need not have the size, or even the sign, of the response in seconds. What the field does to a given mitochondrion is therefore set by how loaded it is: its NADPH and glutathione redox state, the oxidation state of Prx3, its vitamin E and ubiquinol content, and its aconitase and MnSOD activities. These can be measured, and an experiment that records them before and during the exposure defines the balance; the model here supplies its fast inputs.

#### What the balance leaves out

Other steps of the same network are radical–radical encounters as well, and some of them could respond in the same range of fields. They are not computed here. Together with a time-dependent treatment of the coupled network, they are the subject of work in preparation.

### 5.9 Predictions and experiments

All of the following can be done with isolated mitochondria or purified enzymes, at fields that a benchtop coil produces. (1) *Polarity and a non-radical control*. Any effect must be identical for +*B* and −*B*, and absent in citrate synthase measured in the same preparation (T1, T2). (2) *Complex II donor*. With the flavin as reductant [27], isolated complex II (or SMPs with a Q-site inhibitor) should show +8 to +31% 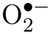 at 10 mT; with Fe–S [28], none. (3) *DLD partition*. The 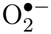/H_2_O_2_ partition of isolated DLD has not been measured and decides whether four of the eleven sites are field-sensitive; acetylated cytochrome c versus Amplex with catalase would settle it. (4) *D*_2_*O*. The field effect can fall only where the reactive semiquinone is neutral (DLD, if its radical is neutral) and should stay the same in complex II and in human ETF, whose semiquinones are anionic [26, 35]; a D_2_O effect in either would mean that the radical that meets O_2_ is neutral, or that the reductant is not the flavin. (5) *Substrate dependence and a negative control*. The effect should be present on palmitoylcarnitine or glycerol 3-phosphate and absent on succinate, where the model gives less than 0.01% in every readout that survives dismutation (Table 3); an effect on succinate would exclude this mechanism. (6) *Tyr*→*Phe*. Removing a tyrosine that oxidises the flavin semiquinone should raise the direct H_2_O_2_ yield and change the 5 mT response, inverting its sign if bound 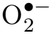 relaxes in ≤100 ns, without creating a hypomagnetic effect (Fig. 12). Which tyrosine actually reacts is not known; the prediction applies to any of them. (7) *Readout*. Amplex/SOD changes by ≤1–4%. The readout to prefer is the ratio of a one-electron product (inactive aconitase, or MnSOD-Tyr34 nitration at defined [NO]) to a two-electron product (oxidised Prx3 or H_2_O_2_ efflux) in the same sample: +3.5% [+1.4, +8.8] at rest, twice either flux, and insensitive to changes of total flux (Section 3.5). Production rates of both species should follow the minimum standard of Section 4. Proteomic footprinting near flavin sites will not show a larger effect than the bulk (Section 3.6). Because the effect is reversible within seconds, field-on/field-off cycles in the same sample cancel slow drift and are more sensitive than comparisons between samples. (8) *Routing*.

In the site-II_*F*_ protocol of ref. [70] the model predicts +7 to +130% matrix 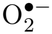 at 10 mT (median +24 to +29%). The ETF/ETF-QO protocol of ref. [72] gives a smaller but well-determined change, one-/two-electron ratio +9.4% [+4.0, +13] and Amplex −3.9% [−5.5, −1.7], and has the narrowest predicted band. By contrast S1QEL plus S3QEL raise it at rest only to +2.6–3.4%, without changing respiration, because the complex I flavin remains (Table 6). Routing is therefore the least demanding way to move from a few percent to tens of percent in the same organelle. (9) *Field dependence*. Measured in the same preparation at 1, 3, 10, 30 and 100 mT and at 1–3 T, the response should rise from near zero at 1 mT to a maximum at 20–30 mT and fall at higher fields; whether it changes sign at 1.5–3 T reports the relaxation time of bound 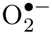 (Section 3.13). A monotonic rise with field, or an effect at microtesla, would not come from this mechanism.

### 5.10 Limitations

Site weights come from rat skeletal muscle; other tissues are extrapolations. The two sources of weights disagree on ETF (13% at rest in ref. [10], ≈0 on palmitoylcarnitine in ref. [11]). The DLD partition is not measured. Human ETF stabilises the anionic semiquinone [34, 35], but the central ETF model uses the neutral DFT couplings [16]; with the measured anionic couplings the ETF response at 5–10 mT is about half and the whole-mitochondrion effect at rest is 0.3–0.5 points lower (Section 3.10), and the mutant predictions are unchanged. The radical form at the moment of O_2_ attack, which may differ from the equilibrium form, is not known for any of the four sites. Tyrosyl hyperfine couplings, the exchange coupling of contact pairs and kinetic isotope effects are not included; the *g*-anisotropy of 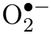 enters only the dose–response (Section 3.13), with its O–O axis swept and its own contribution to 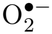 relaxation at high field left out. The nanodomain estimate (Section 3.6) treats the matrix as a continuum at steady state with uniform MnSOD, uses skeletal-muscle site rates with heart, liver and muscle enzyme contents, and sweeps the unmeasured diffusion coefficient of 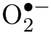; its conclusion holds by two to four orders of magnitude over these ranges, but it concerns 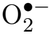 after release, not reactions inside the producing protein. The analysis is restricted to normoxia, and hypoxia is the condition in which Table 4 would matter most. The O_2_ dependence of the sites is now partly measured rather than open: apparent *K*_*m*_ values for O_2_ exist for the complex I flavin, complex I electron backflow, the Q_*o*_ site and the *β*-oxidation ETF-quinone oxidoreductase [105], and in cells at 1% O_2_ the rates attributable to site I_*Q*_, site III_*Qo*_ and NOX fall by a common factor, leaving their relative contributions unchanged [104]. Two inputs are still missing before hypoxia can be modelled rather than bracketed: an apparent *K*_*m*_ for the complex II flavin and for DLD, neither of which has been reported, so we cannot say whether the *flavin* weights are preserved as the measured ones are; and the partition of the nitrite-reducing route itself. What follows from what is measured is set out in Section 5.2. Hypoxic signalling through complex III [139], and its interplay with NO from cytochrome oxidase [78, 106, 140], is left for future work. Above 50 mT the semiquinone sites were kept field-independent: the semiquinone–Rieske pair of Q_*o*_, which could respond in that range, was not modelled, and the dose–response above 50 mT was computed with the reduced nuclear model only.

## 6 Conclusions

A low-intensity field moves the branching between 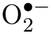 and H_2_O_2_ at the four mitochondrial flavin sites, by tens of percent at a single site at 10 mT. The mitochondrion cancels most of that change at its output: semiquinone sites that cannot respond dilute it, dismutation returns it as H_2_O_2_, and the abundance of the flavoenzymes prevents any target from seeing a single site’s effect. An assay of released H_2_O_2_ therefore sees 1–2%, and weak or hypomagnetic fields nothing measurable. Across 0 to 7 T the response is a window rather than a ramp: it is absent below about 0.2 mT, peaks at 20–30 mT and falls at higher fields, while nanosecond or 25–50 MHz fields of a fraction of a millitesla act in the opposite direction. The mitochondrion is also the first target of what it makes, and the field acts on that side too: on the termination of lipid peroxidation in its own membrane, which it favours near 0.5 mT and suppresses in the window of the source. The effect survives in three places that can be measured: in the ratio of one-electron to two-electron products in the same sample, in ONOO^−^ when NO is present, and in preparations in which production is routed to one flavin site, where it reaches tens of percent; succinate gives a built-in negative control. The effect is weak in health, within the bounds computed here, and becomes a lever in disease, where routing to a flavin site and nitration of MnSOD amplify it onto the one-electron products that carry the pathology. Seven tests, five of them independent of any model, separate this mechanism from artefacts and from magnetite. The experiments that would confirm or refute it are cheap and can be run in isolated mitochondria. The extension of this analysis to the slow variables of the organelle, and to flavoenzymes outside it, is in preparation.

## Data and code availability

All code (spin models, site calculations, whole-organelle integration, fate, product readouts, nanodomain estimate, dose–response, time-dependent fields, triads, mutants and the lipid-peroxyl balance), all result files and the figures of this paper are deposited at https://doi.org/10.5281/zenodo.25214190. The deposit includes a verification script that recomputes the published numbers from scratch. The spin-dynamics engine it uses is the independent implementation deposited with the companion work [16], at https://doi.org/10.5281/zenodo.25213153. Protein structures are cited by accession and are not redistributed.

## Author contributions

C.F.M.: conceptualization, methodology. P.R.C.: conceptualization, methodology, software, formal analysis, investigation, visualization, writing (original draft, review and editing), supervision.

## Acknowledgements and use of AI

This research received no specific funding. Parts of the code, calculations and drafting were carried out with the assistance of an AI model (Claude, Anthropic) under the direction of the authors, who checked every result and are responsible for the content.

## Note on the companion manuscript

This work builds on the ETF model of ref. [16]. Version 2 of that preprint (https://doi.org/10.26434/chemrxiv.15009742/v2, posted 25 November 2026) is the one cited here; the ETF numbers used below (site geometry, rates, five-nucleus couplings, isolated-pair and site field effects) are those of version 2, and the values quoted in Section 2.9, Table 8 and Table 11 were checked against the posted PDF. Of the five O_2_ sites listed there (*α*280 at 0.64 nm, *α*300 at 1.15 nm, *α*114 at 1.37 nm, *α*323 at 1.65 nm and *α*308 at 1.90 nm), the ETF ensemble used here contains *α*300, *α*114 and *α*308. The contact site *α*280 (|*D*| = 7.08 mT) is not included: there the pair crosses a dipolar level anticrossing near 5 mT and the singlet yield *rises* at 10 mT, so an O_2_ reacting from that site would reverse the sign of the ETF response.

## Supporting Information

**Table S1:** Validation of the spin code.

| level | test | agreement |
|---|---|---|
| 1 analytic | one proton, triplet-born, equal rates: high field Φ<sub>*S*</sub> = $\frac{1}{6}$*ω*<sup>2</sup>/(*k*<sup>2</sup> + *ω*<sup>2</sup>); zero field with *W* = *γ*<sub>*e*</sub>*a* | 10<sup>−8</sup>; 10<sup>−17</sup> |
| 2 independent code | ref. [16] code, flavin-5, with and without relaxation, 0.05–5 mT | 10<sup>−16</sup>; 10<sup>−12</sup> |
| 3 time integration | Liouville–von Neumann + Haberkorn + Lindblad, DOP853, dipolar, *J*, *k*<sub>*S*</sub> ≠ *k*<sub>*T*</sub>, *k*<sub>*E*</sub> > 0; paraquat pair | ≤ 4 × 10<sup>−12</sup>; ≤ 10<sup>−14</sup> |
| 3b time-dependent solver | piecewise propagator vs static solver, complex II, with and without relaxation | ≤ 3 × 10<sup>−5</sup> |
| 4 other groups | Austvold 2024 [14]: Φ<sub>*S*</sub> 0.2392→0.2225 (−7.0%) vs 0.016 / 7% | reproduced |
|  | Denton 2024 [67] Fig. 3: ΔΦ<sub>*S*</sub> 0.2488, *S* 48.7% vs 0.246, 48.2% | ∼1% |
| 5 experiment | ETF H<sub>2</sub>O<sub>2</sub> fraction 0.20 ± 0.03 [14] vs 0.17–0.23 (not fitted) | consistent |

**Table S2:**
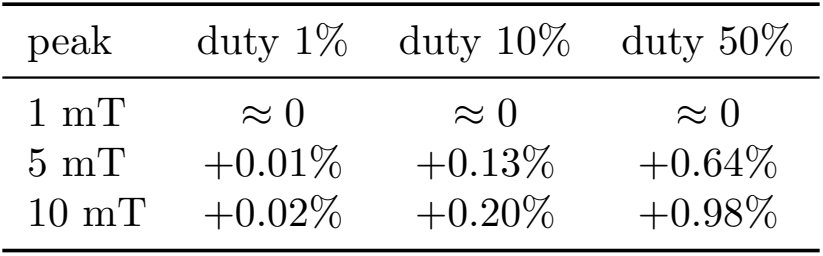
Quasi-static pulsed fields (ms pulses), rest, matrix 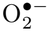 change.

| peak | duty 1% | duty 10% | duty 50% |
|---|---|---|---|
| 1 mT | ≈ 0 | ≈ 0 | ≈ 0 |
| 5 mT | +0.01% | +0.13% | +0.64% |
| 10 mT | +0.02% | +0.20% | +0.98% |

The 150 mutant parameter sets, the per-member parameter tables, the coherent and relaxation tables for complex II and E3, the paraquat pair used as a singlet-born contrast, and the convergence tests are provided with the code.

**Figure S1:**
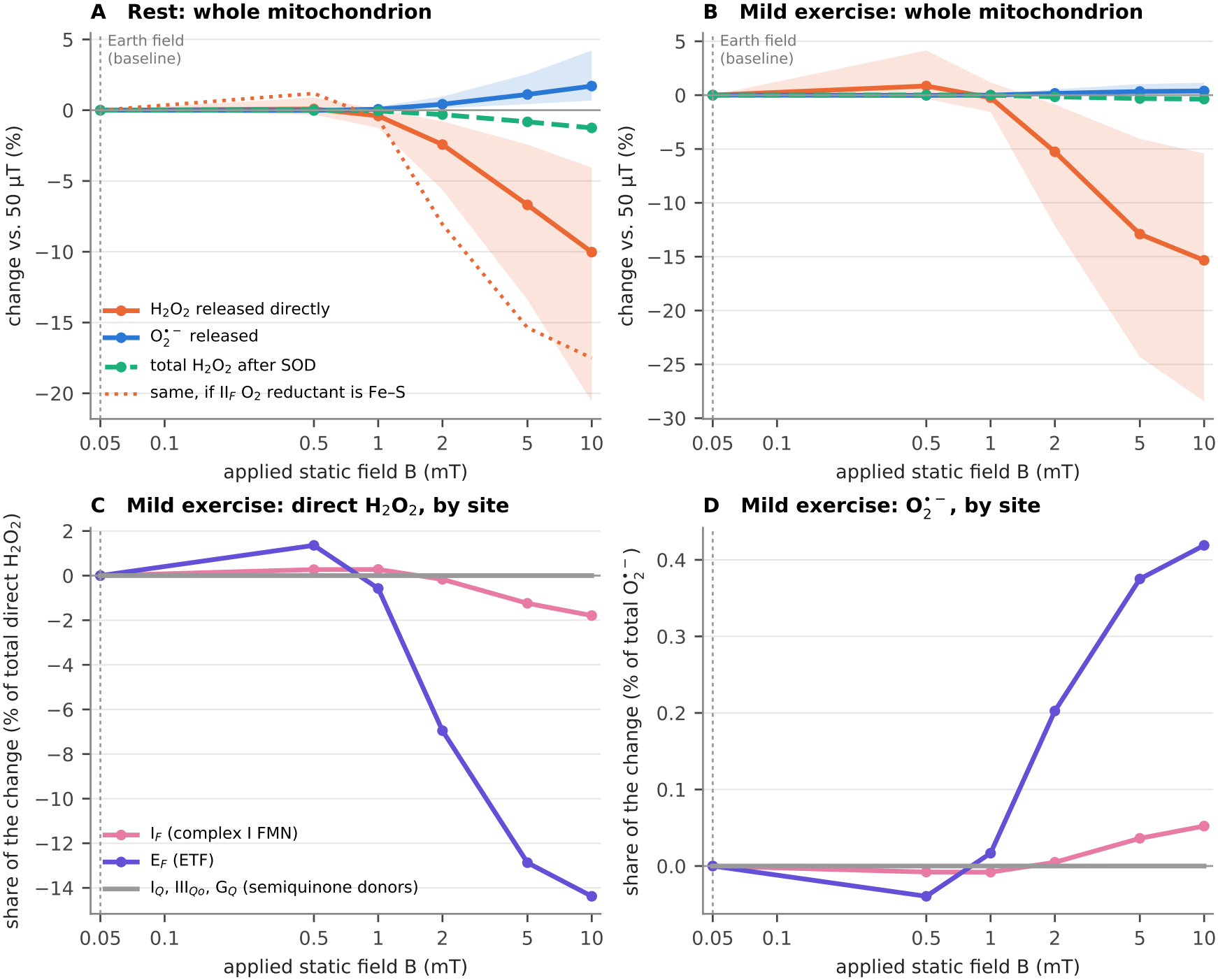
Whole mitochondrion in exercise conditions (as Fig. 3).

**Table S3:** Aromatic residues and metal centres within 15 Å (edge to edge) of the isoalloxazine, first flavin of each structure (other copies agree within 0.5 Å). Columns as in Table 7. Generated by scan_aromatics.py (gemmi) from the deposited mmCIF files.

| structure | residue | *R* (Å) | N5 (Å) | *r* (Å) | angle | *D* (mT) | log<sub>10</sub> *k*<sub>max</sub> |
|---|---|---|---|---|---|---|---|
| ETF, human (1EFV) | Tyr B16 | 3.6 | 7.9 | 8.5 | 73° | 3.06 | 13.0 |
|  | Tyr A275 | 7.2 | 11.5 | 12.9 | 69° | 0.87 | 10.8 |
|  | Tyr B192 | 10.3 | 15.2 | 16.8 | 68° | 0.39 | 9.0 |
|  | Tyr A149 | 11.1 | 13.4 | 16.1 | 44° | 0.44 | 8.5 |
|  | Tyr A235 | 15.0 | 18.7 | 19.5 | 62° | 0.25 | 6.1 |
| ETF-QO, porcine (2GMH) | Tyr A277 | 3.8 | 5.1 | 9.9 | 66° | 1.91 | 12.9 |
|  | Trp A570 | 6.2 | 20.0 | 17.6 | 82° | 0.34 | 11.4 |
|  | Tyr A581 | 8.7 | 12.4 | 11.5 | 50° | 1.22 | 9.9 |
|  | Trp A410 | 9.7 | 15.0 | 17.6 | 70° | 0.34 | 9.3 |
|  | Tyr A238 | 9.8 | 14.0 | 13.3 | 36° | 0.79 | 9.3 |
|  | Tyr A165 | 10.3 | 27.6 | 25.8 | 70° | 0.11 | 9.0 |
|  | Tyr A328 | 10.5 | 15.1 | 15.2 | 67° | 0.53 | 8.9 |
|  | Tyr A139 | 11.1 | 13.8 | 16.5 | 59° | 0.42 | 8.5 |
|  | Tyr A271 | 11.2 | 11.3 | 14.2 | 41° | 0.65 | 8.4 |
|  | Trp A310 | 11.3 | 13.3 | 17.2 | 86° | 0.37 | 8.4 |
|  | SF4 A610 | 11.5 | – | 17.0 | – | – | – |
|  | Tyr A13 | 11.9 | 30.4 | 29.2 | 85° | 0.07 | 8.0 |
|  | Tyr A162 | 12.1 | 27.7 | 25.9 | 69° | 0.11 | 7.9 |
|  | Trp A246 | 12.9 | 15.1 | 18.3 | 51° | 0.30 | 7.4 |
|  | Tyr A224 | 13.1 | 19.0 | 18.8 | 44° | 0.28 | 7.3 |
|  | Tyr A296 | 14.6 | 18.3 | 19.4 | 57° | 0.26 | 6.4 |
|  | Tyr A442 | 14.9 | 17.3 | 19.9 | 50° | 0.24 | 6.2 |
| complex II, porcine (1ZOY) | Tyr A366 | 5.4 | 8.2 | 7.4 | 26° | 4.62 | 11.9 |
|  | Tyr A177 | 9.3 | 26.9 | 25.3 | 72° | 0.11 | 9.6 |
|  | FES B302 | 11.0 | – | 15.2 | – | – | – |
|  | Tyr A173 | 11.8 | 22.1 | 21.2 | 55° | 0.20 | 8.1 |
|  | Tyr A217 | 12.1 | 16.6 | 14.2 | 38° | 0.65 | 7.9 |
|  | Tyr A127 | 12.4 | 15.0 | 19.0 | 62° | 0.27 | 7.7 |
|  | Trp A516 | 12.4 | 24.1 | 24.9 | 69° | 0.12 | 7.7 |
|  | Tyr A221 | 12.7 | 17.5 | 16.3 | 34° | 0.43 | 7.5 |
|  | Tyr B156 | 13.0 | 14.2 | 17.1 | 19° | 0.37 | 7.4 |
|  | Tyr A163 | 14.0 | 18.6 | 18.3 | 37° | 0.30 | 6.8 |
|  | Tyr B119 | 15.0 | 21.7 | 21.7 | 40° | 0.18 | 6.2 |
|  | SF4 B303 | 18.2 | – | 22.1 | – | – | – |
| DLD, human (1ZMD) | Tyr A359 | 3.7 | 6.3 | 10.0 | 76° | 1.83 | 13.0 |
|  | Tyr A118 | 5.0 | 22.1 | 20.1 | 88° | 0.23 | 12.2 |
|  | Trp A197 | 10.2 | 13.7 | 16.7 | 75° | 0.40 | 9.0 |
|  | Trp A366 | 10.9 | 12.1 | 15.7 | 56° | 0.48 | 8.6 |
|  | Tyr A19 | 11.6 | 13.4 | 13.2 | 53° | 0.81 | 8.2 |
|  | Tyr A351 | 11.9 | 16.6 | 16.5 | 52° | 0.41 | 8.0 |

